# spDecon: a simple, unified model for spatial omics deconvolution

**DOI:** 10.64898/2026.12.03.771269

**Authors:** Su Xu, Shuaiqi Li, Shaoyu Li, Dongyuan Song

## Abstract

Spatial molecular measurements often combine signals from multiple cell populations, and differences in reference availability, tissue composition and assay properties make these mixtures difficult to resolve. Here, we introduce spDecon, a unified framework for reference-free, reference-based, histology-informed, multi-sample and paired multi-omics deconvolution. spDecon accounts for the total signal at each spot using a non-negative mixture model with a generalized Kullback-Leibler objective. Molecular profiles can be estimated from the data, fixed using references or linked across samples and modalities, with spatial regularization guiding reference-free inference. Across seven RNA pseudo-spot datasets, spDecon performed best overall among seven reference-free methods in recovering cell-type composition and expression profiles. Reference-based benchmarks also showed competitive accuracy using supplied cell-type profiles. Adding histology improved recovery of annotated tissue compartments, with effects on boundary delineation varying across sections. Independent protein deconvolution recovered spatial structures consistent with paired RNA measurements and pathology annotations, while chromatin-accessibility benchmarks showed recovery of known cell-type mixtures. Joint analysis of 102,544 spots from 12 colorectal liver metastasis sections across five patients recovered shared hepatic, immune and stromal programs and allowed their expression profiles to be compared across conditions. Joint RNA–protein and RNA–ATAC analyses also resolved tissue structures that were less apparent in protein-only or ATAC-only analyses. Together, these results support spDecon as a flexible framework for linking spatial mixture estimation to tissue organization and molecular variation across samples and modalities.

## 1 Introduction

Spatial molecular profiling technologies enable the *in situ* measurement of the transcriptome, epigenome, and proteome, linking cellular states to the organization of intact tissues [1–3]. However, the limited resolution of many sequencing-based platforms obscures signals from individual cells: each measured location aggregates signals from multiple cells, producing an observation that does not resolve their individual cell type identities. While newer spatial transcriptomics platforms such as Visium HD offer higher resolution [4], conventional spot-resolution Visium data remain widely used, and substantial public datasets have accumulated over the past few years. For other spatial omics modalities, particularly spatial ATAC-seq, spot-resolution data remain predominant. These resolution limitations motivate computational deconvolution of spatial molecular mixtures. Deconvolution seeks to resolve mixed measurements into component-specific molecular profiles and their relative contributions at each location. Depending on the data and available reference information, these components may correspond to cell types, tissue compartments or molecular programs. Their spatial distributions and associated molecular features provide a basis for characterizing tissue organization and identifying component-associated markers. Different deconvolution approaches address this task using different assumptions and sources of auxiliary information.

Reference-based methods use annotated single-cell profiles to estimate the contributions of known cell types. Among the methods developed in recent years, RCTD and cell2location account for technical differences between single-cell references and spatial measurements [5, 6], whereas spatialDWLS combines cell-type enrichment analysis with dampened weighted least squares [7]. CARD incorporates spatial correlations in cell-type composition through a conditional autoregressive model [8]. These methods benefit from prior knowledge of cell-type identities, but their performance can be affected by the reliability of the reference data [9]. Deconvolution methods are therefore needed when suitable single-cell references are unavailable.

Reference-free methods instead estimate component profiles and their contributions directly from mixed spatial measurements. STdeconvolve and gwSPADE use topic models to infer expression profiles and cell-type proportions [10, 11], while SpatialCD, SPICEMIX and BayesTME incorporate spatial information to guide estimation [12–14]. RETROFIT uses Bayesian Poisson factorization to recover latent components from molecular counts alone [15]. For factorization-based methods fitted by non-convex optimization, the estimated profiles and contributions can depend on initialization. Recovering interpretable components consistently across initializations therefore remains an important goal for reference-free deconvolution.

Paired histological images complement the gene count matrix and spatial coordinates in estimating cell-type mixtures. Although neighboring locations often have similar cell-type compositions, spatial proximity alone cannot distinguish gradual variation within a tissue compartment from abrupt changes across its boundaries. Histological images, such as those obtained by hematoxylin and eosin (H&E) staining, provide morphological information that can help distinguish these patterns. Existing methods incorporate this information through different modeling strategies. CellPie jointly factorizes gene expression and image features to identify shared spot-level factors [16], whereas FAST uses spatial proximity and histological similarity to guide graph-based regularization within a non-negative matrix factorization framework [17]. Incorporating histological information into both mixture estimation and spatial regularization may improve the recovery of tissue compartments while preserving compositional differences between adjacent regions.

As spatial technologies expand to profile different molecular modalities, the need for deconvolution extends beyond transcriptomics [2, 3]. Although several spatial transcriptomic technologies now achieve cellular or subcellular resolution, comparable resolution is not uniformly available across molecular modalities. In spatial chromatin-accessibility profiling, even near-cellular capture locations can contain multiple cells, leaving their individual contributions unresolved [3]. Deconvolution therefore remains important for resolving cell-type mixtures and interpreting spatial patterns of gene regulation. However, most existing deconvolution methods have been developed and evaluated primarily on RNA data. Recent benchmarking has shown that some of these methods can also recover cell-type mixtures from spatial chromatin-accessibility data, although performance varies across methods and feature-selection strategies [18]. Simultaneous measurement of multiple modalities introduces a further challenge: how to integrate information across modalities to jointly estimate cell-type compositions.

In addition to integrating multiple modalities, studies involving multiple tissue sections or patients also require comparisons of corresponding tissue components across samples. Components estimated independently in each sample can be difficult to match. For example, mNSF jointly models multiple spatial samples using shared gene loadings and sample-specific spatial factors, allowing corresponding programs to occupy different spatial distributions [19]. However, this formulation does not explicitly model sample-associated differences in the molecular profiles of corresponding components. Joint analysis should therefore provide a common representation of tissue components while allowing their molecular profiles, contributions, and spatial distributions to vary across samples. This flexibility is particularly relevant to heterogeneous tissues, where shared cellular programs coexist with patient-specific molecular features.

Expanding spatial omics applications pose diverse deconvolution tasks that often require users to switch among models. Many methods, particularly those based on deep learning, are complex and difficult to interpret. These related tasks motivate a simple, unified formulation. Here, we introduce spDecon, a unified factorization framework for spatial molecular deconvolution with or without cell-type reference profiles. Its reference-free core combines structured multi-initialization, consensus refinement, and spatial regularization to estimate component-specific molecular profiles and spatial contributions. When reference profiles are available, spDecon holds them fixed and estimates their contributions under the same molecular reconstruction objective. Registered histology can inform mixture estimation and guide spatial coupling. Across samples, spDecon links molecular profiles through shared components and sample-specific deviations while retaining separate spatial weights. For paired modalities, it jointly estimates shared spatial weights and modality-specific molecular profiles. We evaluate spDecon through RNA mixture recovery under both reference settings, histology-informed tissue analysis, protein and chromatin-accessibility deconvolution, multi-patient tumor analysis, and joint analysis of paired RNA–protein and RNA–ATAC measurements.

## 2 Results

### 2.1 Overview of spDecon

spDecon provides a unified framework for spatial molecular deconvolution, supporting reference-free and reference-based inference, optional histology integration, and joint analysis across samples or molecular modalities (Fig. 1). Its core is a non-negative mixture model that represents molecular measurements through component-specific profiles *C* and spatial component weights *P* , while accounting for the total measured signal at each spot. The weights describe the relative contributions of components, which may correspond to cell types, tissue compartments or molecular programs depending on the data and available reference information. A generalized Kullback–Leibler (KL) divergence quantifies the discrepancy between observed and reconstructed measurements, providing a common reconstruction objective across analysis modes. Within the same model, spDecon estimates molecular profiles when references are unavailable and holds reference profiles fixed when provided. For multi-sample analysis, it links molecular profiles across samples while allowing sample-specific differences.

**Fig 1:**
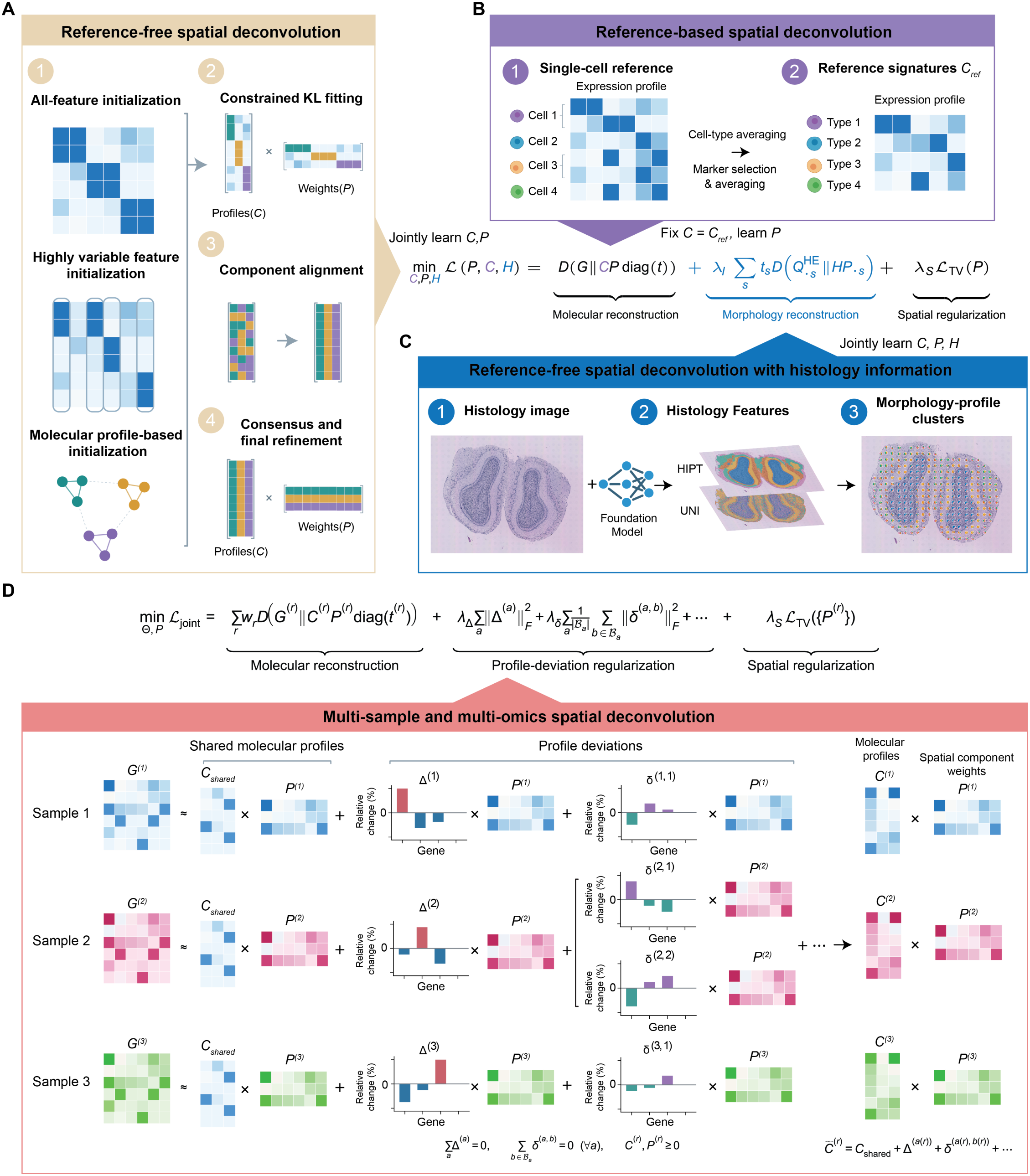
Overview of the spDecon framework. **A, Reference-free spatial deconvolution.** Three structured initializations—all-feature, highly variable feature and molecular profile-based—provide starting molecular profiles *C* and spatial component weights *P* . Each is fitted independently to the full molecular feature panel using constrained generalized-KL optimization. Component alignment and averaging produce a consensus initialization (*C*_0_*, P*_0_) for final joint refinement with spatial regularization. **B, Reference-based spatial deconvolution.** Annotated single-cell data provide normalized cell-type signatures *C*_ref_ using selected marker genes or all shared features. spDecon fixes *C* = *C*_ref_ and estimates *P* using the molecular reconstruction term. **C, Histology-informed reference-free deconvolution.** HIPT and UNI features extracted from registered H&E images are clustered and aggregated within spots to construct morphology summaries *Q*^HE^. Molecular and morphology profiles, *C* and *H*, are jointly estimated with shared spatial weights *P* . Morphological similarity also guides spatial coupling between neighboring spots. The central schematic objective combines molecular reconstruction, morphology reconstruction and spatial regularization. Here, *D* denotes generalized-KL divergence, *t_s_* is the measured signal total at spot *s*, and *λ_I_* and *λ_S_* control the morphology and spatial terms. **D, Multi-sample and multi-omics spatial deconvolution.** Corresponding components are linked through shared molecular profiles and signed deviations associated with the experimental design. The illustration includes group-level deviations *Δ*^(^*^a^*^)^ and nested deviations *δ*^(^*^a,b^*^)^, where *b* ∈ *B_a_* indexes levels within group *a*. Each data block *r* uses the deviations corresponding to its assigned levels *a*(*r*) and *b*(*r*). Centering constraints define the shared–deviation decomposition, while effective molecular profiles and spatial weights remain non-negative. The joint objective combines molecular reconstruction, profile-deviation penalties and spatial regularization. Separate sections retain their own spatial weights, whereas paired modalities can share weights at matched locations. Comparable profiles *C̃*^(^*^r^*^)^ equal *C*^(^*^r^*^)^ for the common-panel illustration; cross-modal coupling uses matched, scaled features. Bars illustrate signed profile changes, and the matrix cartoons omit spot-total scaling.

In reference-free mode, spDecon discovers components by jointly estimating their molecular profiles and spatial weights directly from the measurements (Fig. 1A). Three complementary initializations capture variation across all features, highly variable features after accounting for spot totals, and similarities among spot-level molecular profiles. Each initialization is fitted independently to the original measurements using the full feature panel. The resulting components are aligned and averaged to form a consensus initialization for final refinement of *C* and *P* , with spatial regularization encouraging coherent component distributions among neighboring spots. This workflow reduces dependence on any single starting representation. The inferred profiles support identification of component-associated markers, while the spatial distributions can be compared with anatomical or pathological annotations to interpret the recovered tissue components.

When annotated single-cell references are available, spDecon constructs normalized cell-type signatures *C*_ref_ using selected marker genes or all features shared with the spatial data (Fig. 1B). These signatures are held fixed while spatial weights are estimated using the molecular reconstruction objective, preserving the supplied cell-type identities. Reference-derived signal yields per cell can additionally be used to calibrate these weights to estimated cell-number fractions.

Registered H&E images provide morphological information that complements molecular measurements (Fig. 1C). spDecon uses pretrained HIPT and UNI encoders to extract image features, which are then clustered and aggregated within each spot’s capture area to construct spot-level morphology summaries [20, 21]. An additional reconstruction term models these summaries using component-specific morphology profiles *H* and the spatial weights *P* shared with the molecular model. Joint estimation of *C*, *H*, and *P* allows histology to inform component recovery, while morphology-dependent spatial regularization reduces coupling across potential tissue boundaries.

In joint reference-free deconvolution, spDecon links corresponding components across samples through shared molecular profiles and design-specific deviations (Fig. 1D). It uses these deviations to represent variation between groups and additional variation nested within groups, such as patient-associated differences *Δ*^(^*^p^*^)^ and condition-associated differences *δ*^(^*^p,c^*^)^ within each patient. spDecon applies centering constraints to define shared and group-specific contributions and regularization to control the magnitude of deviations. By combining these profile deviations with section-specific spatial weights, it allows corresponding components to differ in molecular profiles, relative contributions, and spatial organization. Through this shared representation, spDecon supports comparisons of component-associated molecular features across samples.

For paired molecular modalities measured at the same locations, spDecon estimates shared spatial weights and modality-specific molecular profiles. During reference-free fitting, spDecon can use matched features to couple molecular profiles across assays while retaining each modality’s full fitting panel for reconstruction. When compatible references are available, it can instead hold modality-specific reference profiles fixed, provided that their component identities are harmonized across modalities. In both settings, spDecon combines information from multiple molecular layers to estimate a common spatial decomposition. Model formulations are described in Methods, Sections 5.1.1–5.1.6; design-specific constraints, feature scaling, and optimization are detailed in the Supplementary Methods.

### 2.2 spDecon accurately recovers cell-type composition in pseudo-spots with and without reference profiles

We first evaluated reference-free deconvolution using seven pseudo-spot datasets: mouse medial preoptic area (MPOA) [22], kidney [23], mammary gland [24], cerebellum [25], Tabula Muris Senis (TMS) lung [26], human fetal intestine [27], and lymph node [28]. We constructed pseudo-spots by aggregating single-cell measurements and evaluated recovery against the known cell-type fractions and source expression profiles. These datasets included both measured tissue geometries and synthetic mixture grids (Supplementary Methods S5.1; Supplementary Table S4).

We compared spDecon with six reference-free methods: STdeconvolve, gwSPADE, SpatialCD, SPICEMIX, BayesTME and RETROFIT [10–15]. spDecon achieved the best overall mean rank (1.714), followed by BayesTME (3.357) and RETROFIT (3.690), and led 26 of 42 data-set–metric comparisons (Fig. 2A; Supplementary Table S13A). With data sets weighted equally, it achieved the highest proportion PCC (0.7656) and CCC (0.6919), the lowest RMSE (0.1349), TVD (0.3093) and JSD (0.1543), and the highest expression-profile PCC (0.8332 versus 0.7363 for BayesTME). These results support accurate recovery of both cell-type compositions and expression profiles across the evaluated tissues (Supplementary Table S10).

**Fig. 2:**
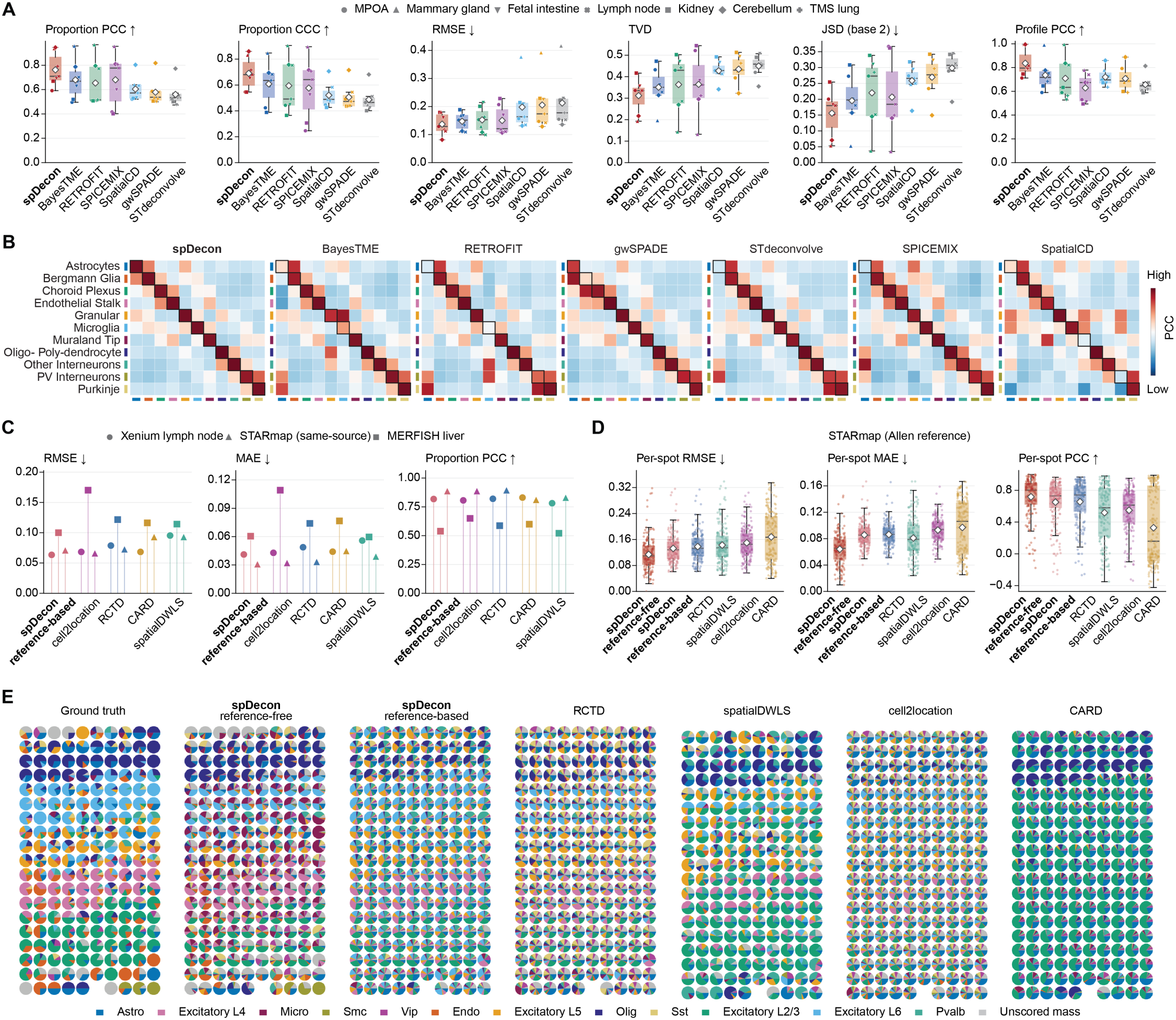
Reference-free and reference-based deconvolution of RNA pseudo-spots. **A,** Reference-free performance across seven data sets, measured by proportion PCC and CCC, RMSE, TVD, base-2 JSD and molecular-profile PCC. Symbols show data-set means over three numerical seeds; white diamonds indicate the equally weighted mean across data sets. **B,** Cell-type–component PCC matrices for cerebellum (11 cell types; 1,000 pseudo-spots). Rows represent true cell types and columns represent estimated components matched for evaluation. colors show correlations across spots; outlined diagonal entries indicate matched pairs. All methods use numerical seed 1. **C,** Reference-based performance in Xenium lymph node, MERFISH liver and STARmap. Symbols show data-set-specific RMSE, MAE and proportion PCC; vertical lines are visual guides. PCC is calculated across spots for each cell type and averaged across types. The STARmap reference is derived from the cells used to construct the target mixtures. **D,** Per-spot performance on 189 STARmap pseudo-spots using an independent Allen mouse cortical scRNA-seq reference for all reference-based methods, alongside reference-free spDecon. Scores are calculated across the 12 shared cell types within each spot; reference-free scores are averaged over three numerical seeds. Points represent spots and white diamonds indicate means. **E,** Ground-truth and estimated STARmap compositions for the comparison in **D**. Each pie represents one pseudo-spot; colors denote matched cell types and gray indicates unscored composition. Reference-free spDecon uses numerical seed 0. In **C–E**, reference-based spDecon uses COSG top50 markers without spatial regularization. In **A,D**, boxes show the interquartile range (IQR), center lines the median, and whiskers the most extreme observations within 1.5 × IQR of the box limits. PCC, Pearson correlation coefficient; CCC, concordance correlation coefficient; RMSE, root mean squared error; MAE, mean absolute error; TVD, total variation distance; JSD, Jensen–Shannon divergence.

The cerebellum data set illustrated recovery of mixtures comprising 11 cell types across 1,000 pseudo-spots (Fig. 2B). In the displayed numerical seed, spDecon achieved an RMSE of 0.0794, compared with 0.1072–0.1607 for the six comparators (Supplementary Fig. S1; Supplementary Table S14). Its matched-type PCCs ranged from 0.8880 to 0.9859, with a mean of 0.9498, compared with method means of 0.6406–0.8313 for the comparators (Fig. 2B; Supplementary Fig. S2).

We next evaluated whether spDecon could also accurately estimate cell-type compositions when reference profiles were supplied. We compared reference-based spDecon with cell2location, RCTD, CARD, and spatialDWLS [5–8] using Xenium lymph node, MERFISH liver [23], and STARmap [29, 30]. The comparison included 697 common spots: 255 lymph-node, 253 liver and 189 STARmap spots. Lymph node and liver used references from separate assays, whereas STARmap used the same annotated cells for reference profiles and target mixtures, providing a same-source reference control.

Reference-based spDecon achieved the lowest mean RMSE (0.0798) and MAE (0.0446) across these datasets (Fig. 2C; Supplementary Table S13B). It also had the lowest RMSE in lymph node (0.0674) and liver (0.1001). In the same-source STARmap analysis, spDecon achieved a PCC of 0.8851 and a CCC of 0.8744, with an RMSE of 0.0719 compared with 0.0661 for cell2location (Supplementary Table S11). Method rankings varied by metric: cell2location had the highest mean PCC (0.7814 versus 0.7475 for spDecon), whereas RCTD had the highest mean CCC (0.6894 versus 0.6446 for spDecon). Previous benchmarks have also shown that reference-based deconvolution performance can vary with gene selection, reference data, and tissue composition [31, 32]. Within the evaluated settings, these results support the use of spDecon for accurate composition estimation from supplied reference profiles.

External atlases provide reference profiles when sample-matched single-cell data are unavailable, but molecular differences from the target sample may affect deconvolution accuracy. We therefore compared reference-free spDecon with five reference-based methods on 189 STARmap pseudo-spots. The reference-based methods used an independently generated, tissue-relevant Allen mouse cortical scRNA-seq reference whose profiles were not derived from the cells used to construct the mixtures. Across 12 shared cell types, mean per-spot RMSE among reference-based methods ranged from 0.1324 for spDecon to 0.1679 for CARD. Reference-free spDecon performed best on all four metrics, with mean per-spot RMSE of 0.1137, MAE of 0.0641, PCC of 0.7185, and CCC of 0.6257 (Fig. 2D; Supplementary Table S12). Spatial maps illustrate the recovered cell-type mixtures (Fig. 2E). Together, these RNA benchmarks support accurate reference-free and reference-based estimation within spDecon’s unified framework and highlight the value of reference-free fitting when a well-matched single-cell reference is unavailable.

### 2.3 spDecon integrates histology to improve tissue component recovery and boundary delineation

Spatial regularization encourages coherent component distributions among neighboring spots, but adjacent spots may belong to distinct tissue compartments. Smoothing based solely on spatial proximity can therefore blur differences across tissue boundaries [33]. Registered hematoxylin and eosin (H&E) images complement molecular measurements by revealing morphological differences between tissue compartments. Pretrained pathology foundation models, such as HIPT and UNI, can extract image features that support tissue compartment segmentation [20, 21] (Supplementary Methods S2.1). spDecon uses these image features to help estimate tissue components and applies less smoothing between neighboring spots when morphological differences suggest a tissue boundary (Methods, Section 5.1.4).

We evaluated this H&E integrative strategy using two cell-derived pseudo-spot datasets, Normal1 and Normal2, from human normal gastric tissue profiled by Xenium [34], and three measured ST sections: mouse main olfactory bulb (MOB) and HER2-positive breast-cancer sections G2 and H1 [1, 35, 36]. For Normal1, the fractions of constituent cells assigned to each pathology region provided a basis for comparing inferred component weights with regional composition. MOB and HER2ST provided anatomical-layer or pathological region labels for evaluating spatial organization and tissue boundaries. Normal2 was assessed qualitatively using the published annotated tissue image (Supplementary Table S8). We compared spDecon with and without histological information and benchmarked both configurations against CellPie and FAST, two histology-informed deconvolution methods [16, 17]. We followed each method’s preprocessing workflow and evaluated components inferred from spot-level inputs against regional fractions and anatomical or pathological annotations. Additional comparisons with STdeconvolve, gwSPADE, SpatialCD, SPICEMIX, BayesTME, and RETROFIT [10–15] are reported in the Supplementary Information.

In Normal1, incorporating histological information improved spDecon’s recovery of components corresponding to glandular and muscular compartments (Fig. 3A,B). Across 5,861 common pseudo-spots, mean regional-fraction PCC increased from 0.541 to 0.603 and CCC from 0.480 to 0.561 (Fig. 3D). Agreement with the annotated tissue partition also improved: adjusted Rand index (ARI) increased from 0.346 to 0.477 and boundary F1 from 0.298 to 0.363. Spatial maps showed clearer compartment organization, including better delineation near a tissue transition in the enlarged view (Fig. 3A).

**Fig. 3:**
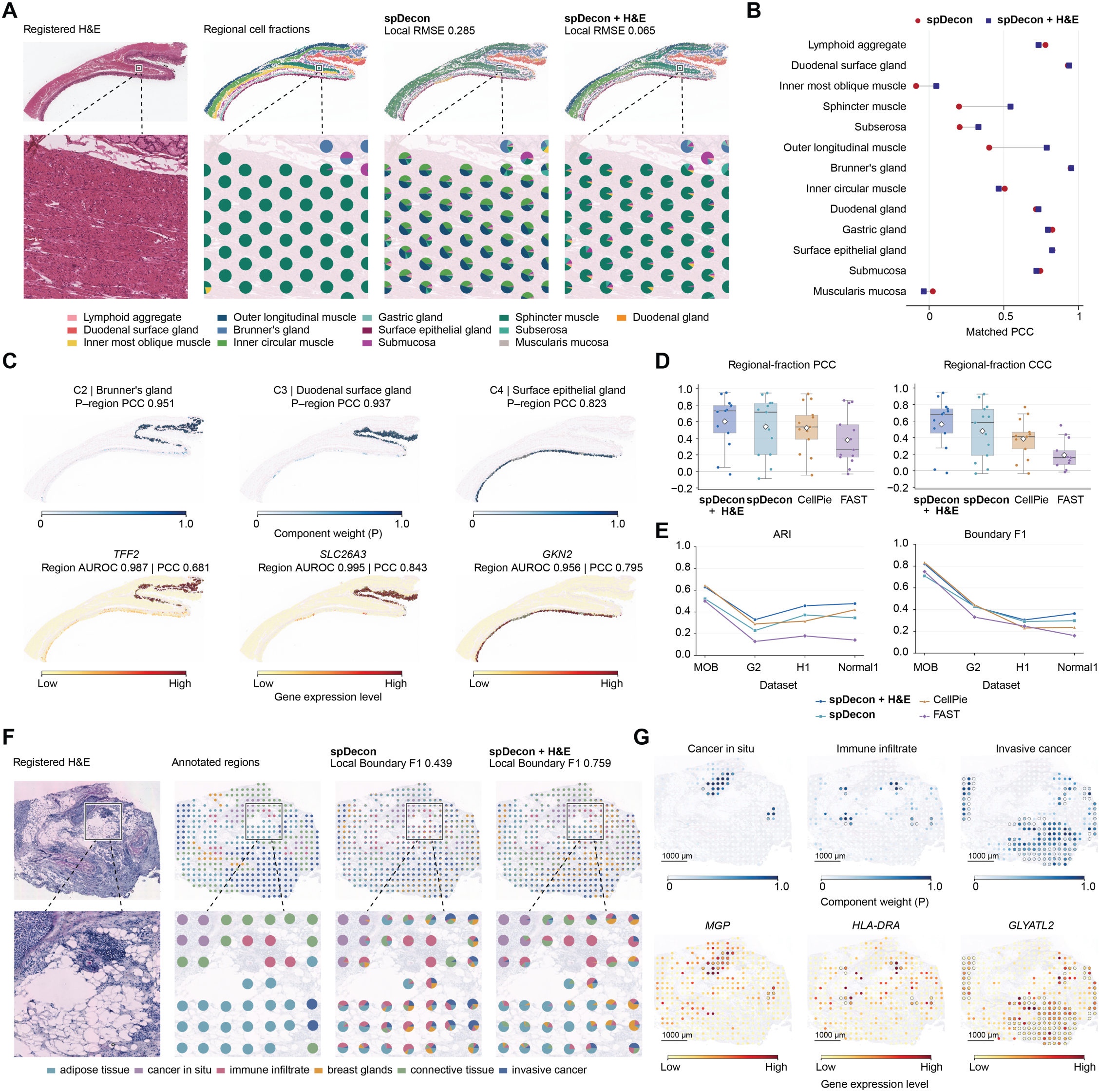
Histology-informed recovery of regional composition and tissue boundaries. **A,** Registered H&E, regional cell fractions and spDecon estimates with and without H&E in Normal1 pseudo-spots. **B,** Region-wise Pearson correlations (PCCs) between estimated and annotated regional fractions. **C,** Representative component weights (top) and observed expression of associated genes (bottom) in Normal1. **D,** Regional-fraction PCC and concordance correlation coefficient (CCC) for four methods on 5,861 common Normal1 pseudo-spots. Points represent 13 matched regions. Boxes show the interquartile range (IQR), center lines the median, whiskers the most extreme values within 1.5 IQR, and white diamonds the mean. CellPie factor weights were normalized for comparison. **E,** Whole-section adjusted Rand index (ARI) and boundary F1 for MOB, G2, H1 and Normal1, evaluated on 260, 402, 530 and 5,861 common spots, respectively. Predicted labels are defined by the maximum-weight component. Boundary F1 compares predicted and annotated cross-region edges on the same spatial graph. **F,** Registered H&E, annotated regions and paired spDecon estimates in HER2ST G2. **G,** Representative component weights (top) and observed expression of associated genes (bottom) in G2.

We used the inferred molecular profiles to identify component-associated genes and interpret these regional patterns. Representative genes included *TFF2*, *SLC26A3*, and *GKN2* for components corresponding spatially to Brunner’s glands, duodenal surface glands, and surface epithelial glands, respectively. Their observed expression maps followed the distributions of the associated components (Fig. 3C), consistent with their reported expression in the corresponding glandular or epithelial populations [37–39]. Normal2 provided complementary qualitative evidence: histology integration yielded more spatially continuous component maps around glandular and muscle–submucosal interfaces. Component-associated gene expression provided molecular context for the recovered structures (Supplementary Figs. S4 and S5).

Histology-informed spDecon showed competitive performance relative to CellPie and FAST (Fig. 3D,E). In Normal1, its mean regional-fraction PCC of 0.603 exceeded those of CellPie and FAST, which achieved 0.526 and 0.379, respectively. In MOB, CellPie had higher ARI (0.645 versus 0.629) and boundary F1 (0.833 versus 0.820) than spDecon. Complete four-method scores are reported in Supplementary Table S15. Compared with the six additional reference-free methods, histology-informed spDecon had the highest ARI in all four quantitatively evaluated sections. It also performed best on the reported composition metrics in Normal1 and all six regional metrics in MOB and H1 (Supplementary Fig. S3; Supplementary Tables S16 and S17).

In HER2ST G2, adding histological information increased mean region PCC from 0.410 to 0.525 and ARI from 0.230 to 0.329, whereas whole-section boundary F1 decreased from 0.429 to 0.427. Within the selected enlarged region, local boundary F1 increased from 0.439 to 0.759 (Fig. 3F). Observed expression of selected genes, including *MGP*, *HLA-DRA*, and *GLYATL2*, provided molecular context for the corresponding components (Fig. 3G). In MOB, ARI increased from 0.521 to 0.629 and boundary F1 from 0.710 to 0.820; in H1, ARI increased from 0.373 to 0.457 and boundary F1 from 0.290 to 0.305. Whole-section maps, enlarged views, and component-associated expression patterns are presented in Supplementary Figs. S6–S9.

### 2.4 spDecon supports deconvolution across spatial molecular modalities

Spatial molecular modalities differ in their measured features and assay characteristics [3, 40]. These differences motivate a deconvolution framework that can accommodate diverse non-negative molecular measurements without requiring a separate likelihood model for each modality. spDecon uses a generalized-KL reconstruction objective to analyze such measurements within a common factorization framework [41]. We evaluated this flexibility by separately analyzing spatial protein and ATAC data. Protein-derived spatial patterns were compared with those independently inferred from RNA measurements in the same tissue section, whereas ATAC-derived cell-type proportions were evaluated against ground truth in published benchmark data sets [18].

We first asked whether protein deconvolution could recover spatial structures consistent with those independently inferred from RNA in the same tissue section. We analyzed paired Xenium RNA and protein measurements from a human FFPE renal cell carcinoma (RCC) section, aggregated into 1,595 paired 200 *µ*m bins containing 405 RNA features and 27 protein features (Fig. 4A; Supplementary Table S19). spDecon and six reference-free comparators independently decomposed each modality into nine components. The RNA components served as a within-section comparator for the protein components, allowing us to assess whether both assays recovered corresponding tissue compartments. H&E and pre-existing pathology annotations provided anatomical context and did not guide fitting or component matching.

**Fig. 4:**
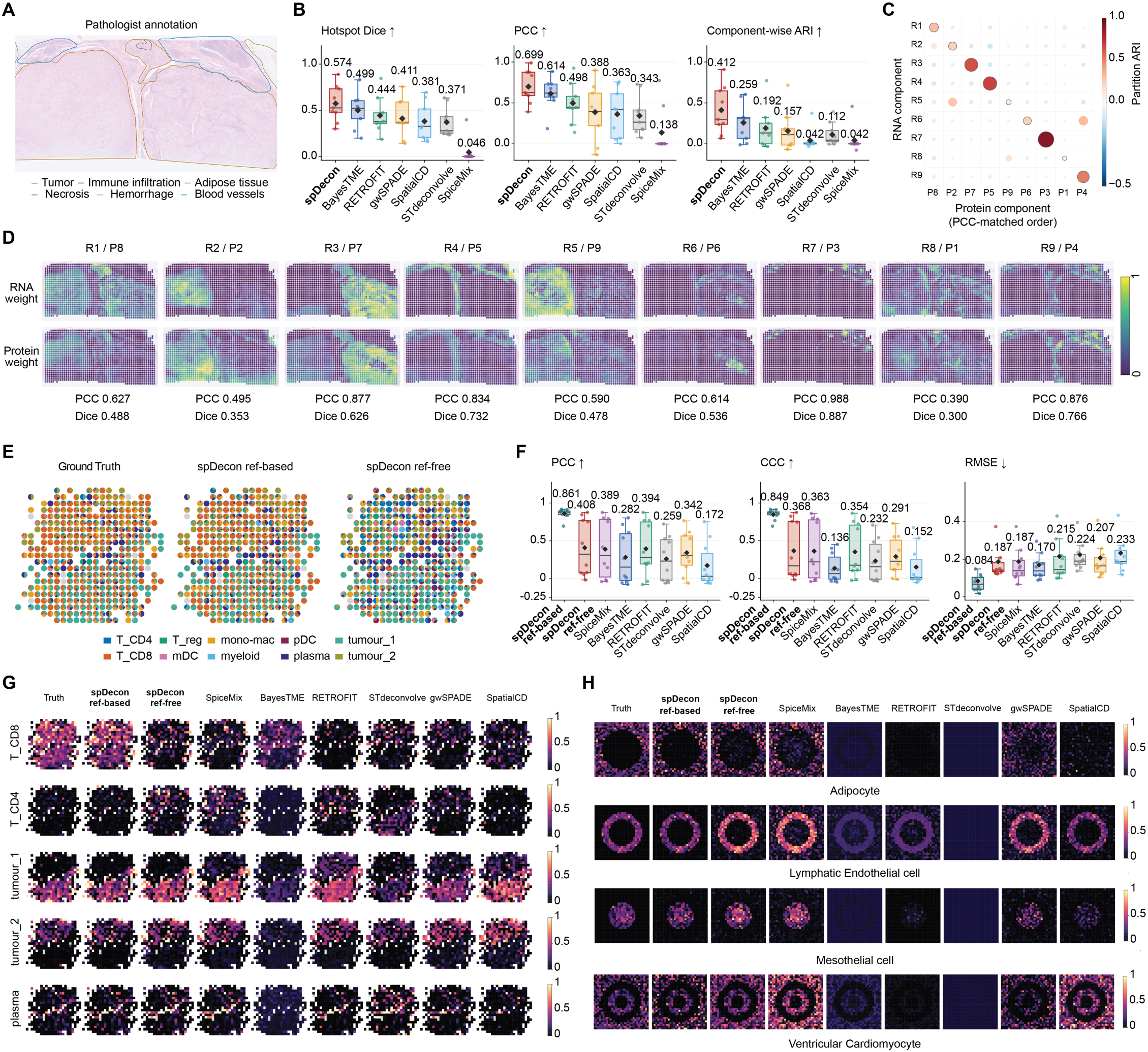
Mixture recovery across RNA, protein and chromatin accessibility. **A** H&E image and pathology annotations for the RCC section. **B** RNA–protein correspondence measured by hotspot Dice, component-weight PCC and component-wise partition ARI. Points represent components; PCC and Dice average four held-out matching folds, whereas ARI uses full-data matching. **C** spDecon component-versus-rest ARI matrix. Circle color indicates signed ARI, area its magnitude and outlines the matched pairs. **D** Spatial weights of nine matched spDecon pairs, with RNA above protein, normalized to each pair’s joint maximum. Labels report full-data PCC and hotspot Dice. **E** Ground-truth and estimated melanoma ATAC compositions for both spDecon modes, retaining all ten cell types. **F** Gold-standard PCC, CCC and RMSE across 353 common pseudo-spots. Points represent cell types; diamonds indicate mean PCC/CCC or whole-mixture RMSE. **G** Melanoma fractions for CD8 and CD4 T cells, two tumor populations and plasma cells, comparing ground truth, both spDecon modes and six reference-free comparators. **H** Selected adipocyte, lymphatic endothelial, mesothelial and ventricular cardiomyocyte fractions in Heart_4. Maps in G and H use full-data assignments, shared color scales within rows and full-mixture denominators. Reference-based spDecon uses same-source profiles.

The paired analysis showed that recovery of spatial structure from RNA did not consistently extend to protein measurements. Under the tested workflows, SpiceMix recovered distinct RNA components but concentrated its protein solution in two components, leaving seven component maps at zero. Other methods retained nine nonzero protein components but varied in their correspondence with RNA (Supplementary Fig. S10). spDecon achieved the highest mean component-weight PCC, hotspot Dice and component-wise partition ARI among the seven methods, with PCC and Dice evaluated at locations held out from component matching (Fig. 4B; Supplementary Table S20). BayesTME achieved a slightly higher Spearman correlation. The cross-modal ARI matrix and matched spatial maps further showed which spDecon components recovered corresponding tissue structures across assays (Fig. 4C,D).

The matched components also agreed with molecular markers and annotated pathology regions (Supplementary Fig. S11; Supplementary Table S21). The strongest correspondence occurred between RNA R7 and protein P3, which tracked *MS4A1* and CD20, respectively, and were both enriched in the annotated immune-infiltration region. The separate *CD3E* -associated R9/P4 pair localized to the same region, consistent with distinct lymphoid components occupying an immune-rich compartment. R1/P8 followed epithelial-associated *KRT8* /*KRT18* and PanCK signals, with component hotspots located predominantly in annotated tumor regions. Their enrichment over the regional background was modest, as tumor already occupied most of the retained tissue area. The component–marker associations aided interpretation, while agreement with independently inferred RNA patterns and external pathology annotations provided complementary support for the protein components.

We next evaluated spDecon on spatial ATAC benchmark data sets. Ouologuem et al. systematically assessed whether deconvolution methods developed for spatial transcriptomics could also recover cell-type mixtures from chromatin-accessibility data. Their study demonstrated the applicability of some RNA-based methods while highlighting differences in performance across methods and feature-selection strategies [18]. Following their deconvATAC framework, we evaluated a melanoma gold standard derived from Slide-tags nuclei [42] and eight silver-standard designs generated from human cerebral-cortex and heart multiome data [43, 44]. The gold standard aggregated nuclei using their experimentally measured spatial locations, whereas the silver standards used dissociated single-cell data with simulated spatial arrangements. The silver-standard designs varied cell density, mixture complexity and spatial zonation. Both benchmark types used 20,000 peaks selected through the published highly variable peak procedure. Reference-free fitting used mixed ATAC counts without reference profiles, whereas reference-based spDecon used fixed accessibility profiles derived from the same source cells (Supplementary Table S19; Methods, Section 5.3.3).

On the melanoma gold standard, reference-free spDecon achieved the highest mean cell-type PCC and CCC and the second-lowest whole-mixture RMSE among the reference-free methods across 353 common pseudo-spots (Fig. 4E,F; Supplementary Table S22). It recovered the distinct distributions of the two tumor populations and plasma cells, while CD4 and CD8 T-cell fractions remained major sources of error (Fig. 4G; Supplementary Table S23). Difficulty resolving some immune populations from ATAC measurements was also reported in the original benchmark [18]. BayesTME achieved a lower RMSE and SpiceMix a lower Jensen–Shannon distance.

Providing reference profiles substantially improved spDecon’s melanoma estimates, including CD4 and CD8 T-cell fractions, and more closely reproduced the known mixtures (Fig. 4E–G). Reference-based fitting improved both spatial correspondence and fraction accuracy relative to reference-free fitting (Supplementary Tables S22 and S23). In a separate comparison with released benchmark scores using the published all-spot scoring convention, reference-based spDecon achieved RMSE and Jensen–Shannon distance comparable to the leading reported results (Supplementary Table S24).

The silver standards extended this evaluation across additional tissue structures and mixture conditions. In Heart_4, spDecon recovered distinct spatial distributions of adipocytes, lymphatic endothelial cells, mesothelial cells and ventricular cardiomyocytes (Fig. 4H). Averaged equally across all eight designs, reference-free spDecon achieved the highest PCC and CCC and the lowest TVD and Jensen–Shannon distance among the reference-free methods, while BayesTME achieved the lowest RMSE. Reference-based spDecon further improved all five aggregate metrics relative to its reference-free mode (Supplementary Table S22). Complete spatial maps are provided in Supplementary Figs. S12–S20.

These analyses support the practical applicability of spDecon across spatial molecular modalities. Protein deconvolution recovered tissue structures supported by paired RNA measurements and pathology annotations, while ATAC benchmarks demonstrated composition recovery under both reference settings, with improved accuracy when reference profiles were supplied.

### 2.5 spDecon jointly resolves shared tissue programs and sample-specific expression variation

Joint analysis of spatial transcriptomic samples provides a common representation for comparing tissue programs across sections. mNSF uses shared gene loadings and sample-specific spatial factors to represent corresponding programs with different spatial distributions [19]. However, corresponding tissue compartments may also differ in their molecular profiles because of interindividual variation and condition-dependent changes in cell state. To accommodate this variation, we extended spDecon to jointly estimate component profiles and spot-level mixture weights across samples, representing the profiles as a shared baseline plus design-specific deviations. This formulation models patient-associated and nested condition-associated profile differences while retaining section-specific mixture weights and spatial organization. By retaining a common component representation, spDecon supports comparisons of expression profiles within corresponding tissue programs across heterogeneous samples.

We applied this framework to spatial transcriptomic data from a study of colorectal cancer macro- and micrometastases, jointly analyzing 102,544 spots from 12 liver sections across five patients [45]. Guided by the study’s patient identities and sampling histories, we specified a hierarchical profile model, *C*^(^*^p,c^*^)^ = *C*_shared_ + *Δ*^(^*^p^*^)^ + *δ*^(^*^p,c^*^)^, where *Δ*^(^*^p^*^)^ represents patient-associated expression differences and *δ*^(^*^p,c^*^)^ represents differences between observed conditions within a patient. Sections from the same patient and condition share an effective expression profile while retaining separate spatial weights. P5 and P8 contributed initial and post-treatment recurrent liver samples, whereas the other patients contributed one observed condition each (Supplementary Methods S9.1). This design accommodates the experimental structure without prescribing which genes or pathways should differ.

We first fitted all 17,365 genes with nonzero counts in the common measured panel to characterize the shared tissue programs. The ten shared profiles recovered distinct sets of highly expressed, component-enriched genes that supported component annotation (Fig. 5A). C1 contained *ALB*, *APOA2* and *ALDOB*, supporting a hepatic metabolic program; C2 was enriched in immunoglobulin genes, including *IGKC*, *IGHG1* and *IGHA1* ; C5 contained *SPP1*, *CD74*, *CTSB* and *LYZ*, supporting a myeloid/inflammatory program; and C10 contained *COL1A1*, *COL1A2* and *COL3A1*, supporting a stromal extracellular-matrix program.

**Fig. 5:**
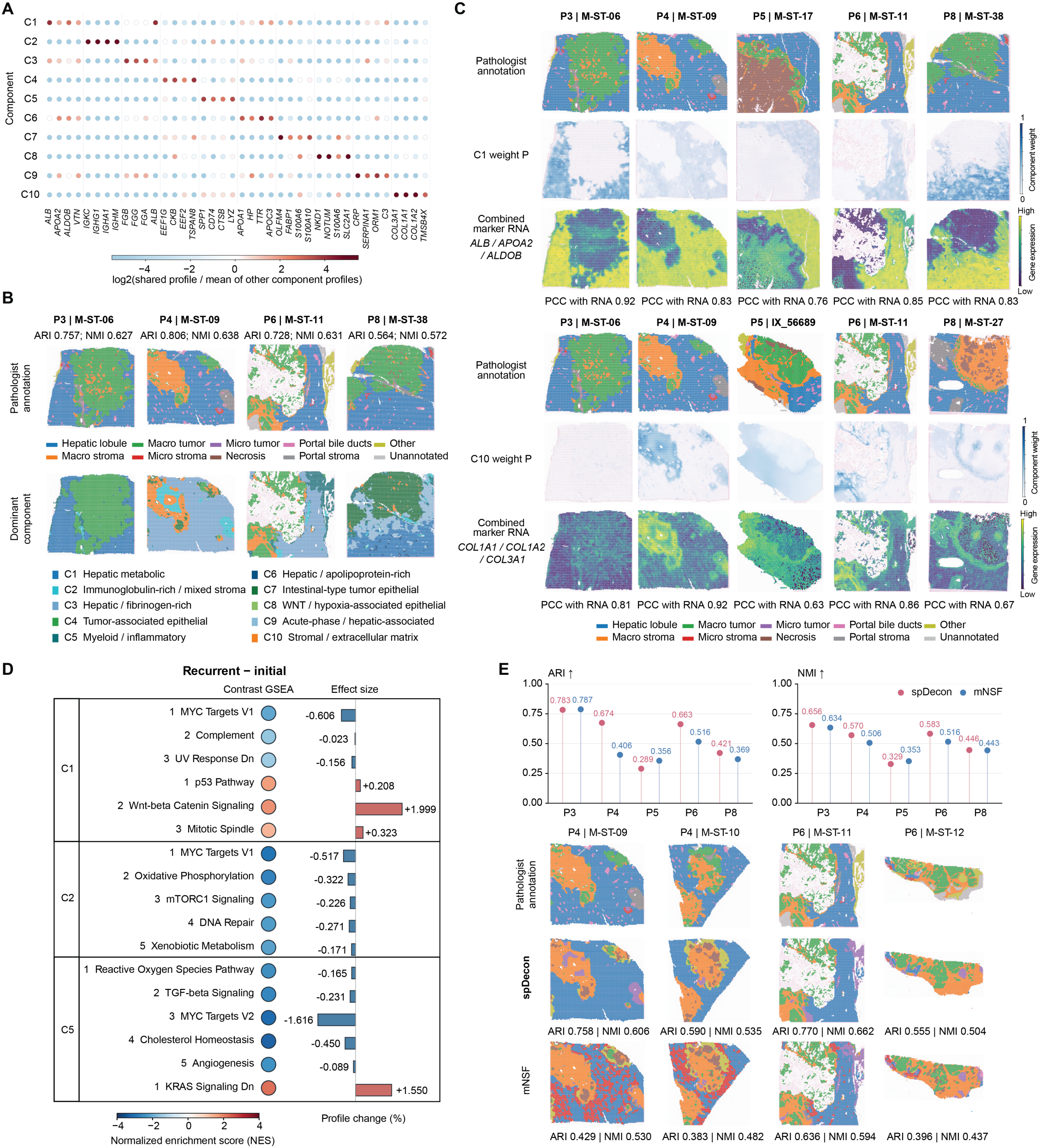
Joint deconvolution resolves shared tissue programs, patient and condition variation, and pathology correspondence. **A** Four representative genes per shared component in the all-gene fit. Equal-size circles show log_2_ profile enrichment relative to the mean of the other components; repeated genes are retained. **B** Pathologist annotations and dominant-component maps for four selected sections from P3, P4, P6 and P8. Displayed ARI/NMI compare ten components with eight shared pathology classes. **C** Pathology, hepatic C1 or stromal C10 weights, and combined measured marker RNA in one section per patient. Marker panels are *ALB* /*APOA2* /*ALDOB* and *COL1A1* /*COL1A2* /*COL3A1*. PCC uses all spots in the displayed section. Sections were selected by annotated hepatic or stromal area, independently of PCC. **D** P5 recurrent-minus-initial condition contrasts for C1, C2 and C5. Circles show the primary GSEA NES; bars show percentage changes in the summed expression-profile mass of each pathway. Positive and negative pathway sets are ranked separately; displayed sets meet both-ranking enrichment and component-support criteria. The contrast is derived from *δ* and does not establish causal treatment effects. **E** Matched 480-gene comparison with mNSF. Points show within-patient mean ARI/NMI across all 12 sections. Spatial maps compare the methods in four selected sections. Global component color pairing uses fitted gene-profile cosine similarity without pathology; colors do not establish biological equivalence. Both methods use ten components. A–D use the 17,365-gene fit; E uses the separate 480-gene fits. Maps retain all spots; scoring excludes Other and unannotated spots. Pathology was not used in fitting.

The annotated components delineated tissue structures in the illustrated sections from P3, P4, P6 and P8, with spatial distributions corresponding to the published pathology annotations (Fig. 5B). We examined this correspondence further for hepatic C1 and stromal C10. Regions with high C1 weights showed high combined expression of *ALB*, *APOA2* and *ALDOB* and localized to annotated hepatic lobules. Similarly, regions with high C10 weights coincided with collagen expression and annotated stroma (Fig. 5C). Across all 12 sections, patient-balanced mean correlations between component weights and marker expression were 0.812 for C1 and 0.774 for C10. These concordant molecular and spatial patterns supported the component annotations. Pathological labels were used only for evaluation and visualization and did not guide deconvolution.

Functional enrichment of the shared profiles further characterized these tissue programs. GSEA across all 17,365 fitted genes using the 50 MSigDB Hallmark gene sets identified hepatic metabolic programs in C1, proliferation-associated programs in tumor-associated C4, and inflammatory programs in myeloid C5 [46, 47]. Collagen-rich C10 showed enrichment of the epithelial–mesenchymal transition gene set, consistent with its stromal extracellular-matrix program. Enrichment patterns across all ten components are presented in Supplementary Fig. S21; the highlighted associations were consistent across both gene-ranking schemes, with BH-adjusted *q <* 0.05.

We next used the condition-specific deviations *δ*^(^*^p,c^*^)^ to interpret molecular differences within corresponding tissue programs between conditions. In P5, three initial sections and two recurrent sections collected after FOLFIRI plus bevacizumab enabled comparison of initial and post-treatment recurrent colorectal liver metastases (CLiM). GSEA of the recurrent-minus-initial profile contrast, *δ*^(P5,recurrent)^ − *δ*^(P5,initial)^, identified three representative patterns of component-associated pathway variation (Fig. 5D). Hepatic C1 showed positive enrichment of WNT/*β*-catenin signaling and mitotic spindle programs, potentially reflecting a repair-associated response, consistent with the role of WNT signaling in hepatic repair demonstrated in a mouse injury model [48]. The immunoglobulin-rich component C2 showed negative enrichment of MYC targets, oxidative phosphorylation and mTORC1 signaling, suggesting shifts in metabolic and biosynthetic transcriptional programs. Myeloid/inflammatory C5 showed negative enrichment of TGF-*β* signaling, consistent with reports of lower densities of TGF-*β*-expressing macrophages in chemotherapy-treated colorectal liver metastases [49]. These contrasts illustrate how condition-associated profile deviations summarize molecular differences within shared tissue programs. Such differences may reflect the combined influences of treatment, recurrence, elapsed time and sampled tissue state.

Finally, we compared spatial component recovery by spDecon, which models patient- and condition-associated profile deviations, and mNSF, which shares gene loadings across samples [19]. Both methods analyzed the same 102,544 spots using an identical panel of 480 genes and ten components (Supplementary Methods S9.5). Under the tested configurations, spDecon achieved higher patient-balanced mean ARI (0.5661 versus 0.4869) and NMI (0.5167 versus 0.4904), indicating closer overall agreement with the pathology annotations. In sections with larger ARI gains, spDecon more clearly delineated annotated tissue compartments (Fig. 5E; Supplementary Table S25). Performance varied across patients, however, with mNSF achieving higher mean ARI and NMI in P5. Both methods only partially resolved necrotic regions in the recurrent P5 sections, potentially reflecting limited molecular signal in these areas. Together, these analyses support the use of spDecon to characterize tissue organization across heterogeneous samples and examine molecular variation within corresponding tissue programs.

### 2.6 spDecon resolves tissue structures through joint multimodal deconvolution

Spatial multimodal profiling provides complementary views of tissue organization across molecular layers [3, 50]. However, modalities differ in their ability to distinguish particular tissue compartments [51]. Limited feature coverage in targeted protein panels and sparse chromatin-accessibility measurements can hinder deconvolution, leaving some structures less clearly resolved than in RNA-based analyses. We therefore asked whether joint deconvolution with paired RNA measurements could improve the delineation of these structures. spDecon models paired assays using shared spot-level component weights and modality-specific molecular profiles, allowing both assays to inform a common spatial decomposition. It jointly estimates the profiles and weights in reference-free analyses, or estimates the shared weights while holding the profiles fixed when compatible references are supplied.

We first analyzed paired RNA and protein measurements from a human tonsil section profiled with Visium CytAssist, comprising 4,908 tissue spots and 35 retained protein features. We compared reference-free joint deconvolution with separate RNA-only and protein-only fits, using 11 components in each analysis (Fig. 6A). Several structures visible in the RNA-only fit were weak or diffuse in the corresponding protein-only maps. Joint fitting retained these RNA-supported patterns and made localized tissue compartments more prominent in the shared decomposition.

**Fig. 6:**
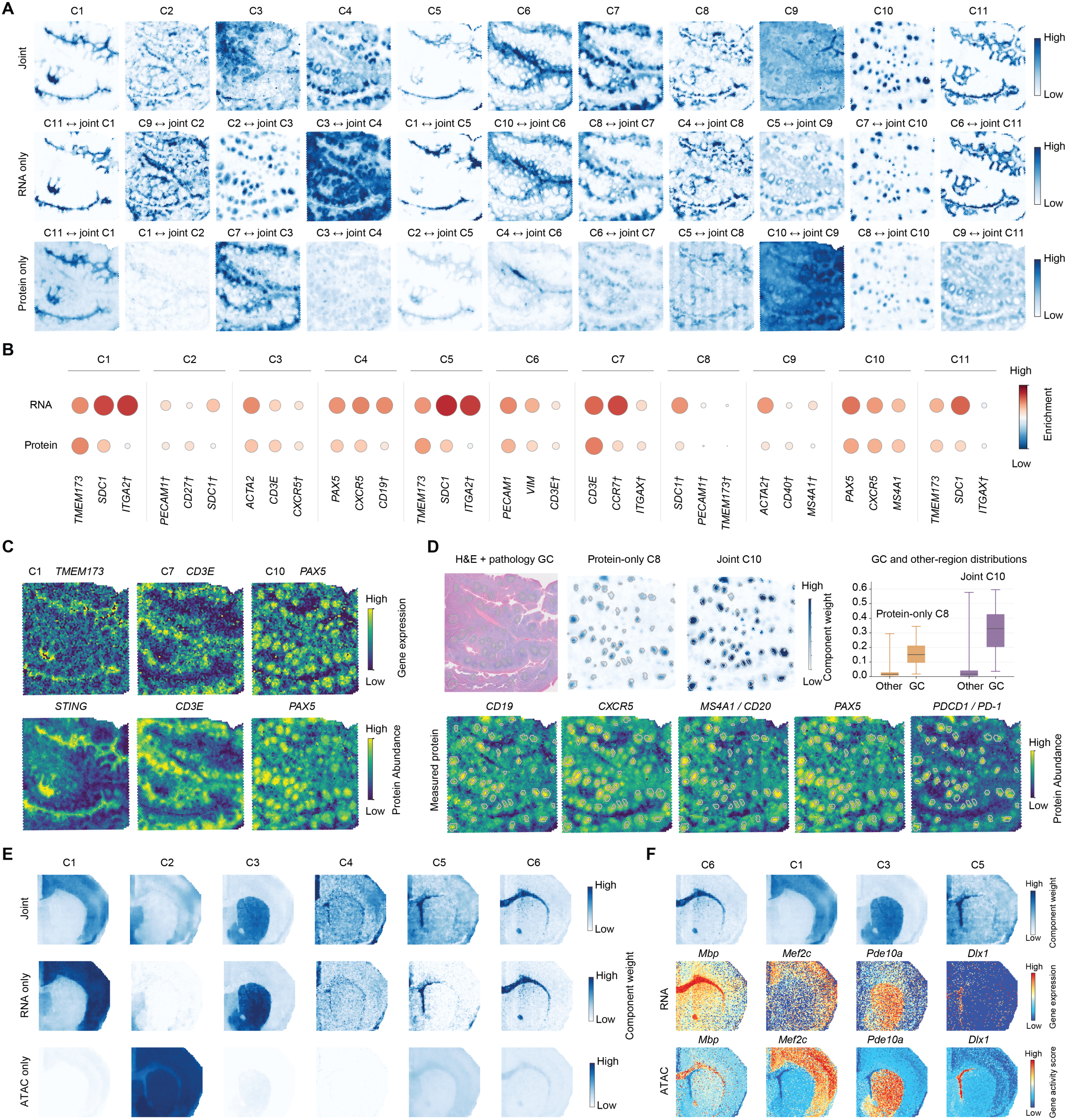
Joint multimodal deconvolution delineates tissue structures supported by molecular and histological evidence. A, Component weights from reference-free joint, RNA-only and protein-only deconvolution of human tonsil (4,908 spots; *K* = 11). Assay-only components are aligned to joint components by one-to-one matching of molecular profiles. **B,** Observed RNA and protein enrichment for three selected marker targets measured in both modalities per joint component. Fold enrichment is the ratio of the mean measured signal in spots within the top 20% of component weights to that in the remaining spots. color and circle area indicate signed and absolute log_2_ fold enrichment, respectively. Daggers denote targets with less than 1.5-fold enrichment in at least one assay. **C,** Measured RNA and protein distributions for three representative component–target pairs: C1, *TMEM173* /STING; C7, *CD3E* ; and C10, *PAX5*. **D,** Pathologist-annotated germinal centers (GCs) overlaid on H&E, spatial weights for joint C10 and its matched protein-only component, and component-weight distributions within GCs and other regions. Boxes indicate medians and interquartile ranges; whiskers span the full observed range. Lower maps show measured protein abundance for CD19, CXCR5, MS4A1/CD20, PAX5 and PDCD1/PD-1, with GC boundaries overlaid. Pathology annotations were used only for evaluation. **E,** Component weights from reference-based joint, RNA-only and ATAC-only deconvolution of P22 mouse brain (9,215 locations; *K* = 10). Six of the ten components are shown. All three fits use fixed molecular reference profiles and the same harmonized class ordering, so component IDs correspond across fits. Reference construction is detailed in Supplementary Methods S10.2. **F,** Selected P22 joint component weights alongside measured RNA expression and author-provided ATAC gene activity scores (GAS) for *Mbp*, *Mef2c*, *Pde10a* and *Dlx1*, illustrating spatial correspondence across modalities. All four genes were excluded from the spatial fitting matrices and reference feature panels.

We next examined the measured RNA and protein signals to interpret the jointly inferred components. Several components showed concordant enrichment across the two modalities (Fig. 6B). Spatial maps illustrated this correspondence for three representative components: *TMEM173* /STING for C1, *CD3E* for C7, and *PAX5* for C10 (Fig. 6C). For example, *CD3E* RNA and protein were enriched 3.38- and 2.90-fold in C7 high-weight regions, whereas the corresponding enrichments for *PAX5* in C10 regions were 3.07- and 2.23-fold. These concordant signals supported the molecular interpretation of the recovered structures, including T-cell- and B-cell-associated components [52].

We further evaluated C10 using the pathologist-defined germinal-center (GC) annotations released with DGAT for the same tonsil section [53]. These annotations were used only for evaluation. Joint C10 localized to the annotated GCs and showed stronger regional contrast than the matched protein-only component (Fig. 6D). The mean component weight within GCs increased from 0.155 in the protein-only fit to 0.321 in the joint fit, while the GC-to-other-region mean-weight ratio increased from 6.70 to 8.84. RNA-only, protein-only and joint fits had GC AUROCs of 0.9690, 0.9720 and 0.9762, respectively; the complete comparison is provided in Supplementary Table S26. The five protein targets examined in the DGAT study— CD19, CXCR5, MS4A1/CD20, PAX5 and PDCD1/PD-1—also showed elevated measured abundance within the annotated GCs, with GC-to-other-region ratios of 1.61–2.31. Their spatial distributions supported the protein-level interpretation of the GC-associated component. Joint fitting therefore made the GC-associated signal more prominent while maintaining correspondence with the measured protein patterns.

We next evaluated joint RNA–ATAC deconvolution in a postnatal day 22 (P22) mouse brain section containing 9,215 matched locations [3]. In this analysis, we used reference-based deconvolution with separate scRNA-seq and snATAC-seq reference profiles harmonized into ten broad cell classes [54, 55]. RNA-only and ATAC-only fits used their corresponding reference profiles, whereas joint fitting incorporated both references to estimate shared spatial weights. Component indices followed the same reference ordering in all three fits. Even with reference information, several regional patterns remained weakly resolved in the ATAC-only fit. Among the six components displayed in Fig. 6E, joint fitting more clearly delineated cortical and striatal patterns and retained the arcuate structure.

To examine spatial correspondence across modalities, we compared selected joint component maps with measured RNA expression and author-provided ATAC gene activity scores (GAS) for region-associated genes excluded from fitting (Fig. 6F). C6 followed the *Mbp*-associated arcuate pattern, C1 followed the peripheral *Mef2c* pattern, and C3 delineated the *Pde10a*-associated striatal domain. C5 also showed spatial correspondence with the *Dlx1* GAS pattern. Together, the reference-free RNA–protein and reference-based RNA–ATAC analyses illustrate how paired RNA measurements can support a shared spatial decomposition and improve the delineation of tissue structures that are less apparent in the other modality alone.

## 3 Discussion

spDecon provides a unified framework for spatial molecular deconvolution across reference-free, reference-based, histology-informed, multi-sample and paired multi-omics settings. The same mixture model supports deconvolution with or without reference profiles and can incorporate histology or jointly analyze multiple samples or paired modalities. Across the evaluated datasets, spDecon supported the recovery of known molecular mixtures, the delineation of tissue compartments and the comparison of component-associated molecular features across samples and modalities. These applications illustrate how a common mixture model can connect molecular deconvolution with the interpretation of spatial tissue organization across experimental designs.

The RNA benchmarks highlight the importance of initialization for reference-free recovery. Structured starting representations, independent branch fits and consensus refinement improved accuracy and reduced variation across numerical seeds relative to random initialization. The advantage persisted against controls using multiple random starts, supporting the complete initialization and consensus workflow. Coordinate-based spatial regularization further reduced composition error across the evaluated datasets, although its effects varied across metrics. Together, these analyses show that starting representations and spatial constraints make distinct contributions to practical inference. Supplied reference profiles provide another source of information, preserving known component identities while reducing estimation to their spatial contributions; performance nevertheless remains dependent on reference suitability and feature selection.

Integrating histology linked molecular decomposition to tissue morphology. Incorporating image-derived representations improved regional agreement across the evaluated sections and boundary delineation in three of the four quantitatively evaluated sections. Component-associated genes provided molecular context for the recovered compartments. The multisample extension addressed a complementary goal: comparing corresponding tissue programs while allowing their molecular profiles to vary. In colorectal liver metastases, shared profiles captured hepatic, immune and stromal programs across sections, while nested deviations allowed examination of condition-associated molecular differences within these programs. Initial–recurrent contrasts further highlighted component-specific pathway differences within these tissue programs.

The cross-modal analyses extended the framework beyond RNA. Independently inferred protein components showed correspondence with paired RNA patterns and pathology annotations, whereas ATAC benchmarks directly assessed recovery against known cell-type mixtures. Joint fitting used paired RNA information to delineate structures that were less apparent in protein-only or ATAC-only analyses. In tonsil, external germinal-center annotations provided anatomical support for a joint component, complementing its molecular interpretation. These applications demonstrate different uses of multimodal measurements: independent decomposition assesses correspondence across assays, while shared-weight fitting combines their information into a common spatial representation.

Several limitations may affect the resolution and interpretation of these decompositions. Many benchmarks used a component number *K* supplied by known annotations to compare methods at a common resolution. These comparisons did not test whether that resolution could be inferred from the mixtures alone. Protein-only reconstruction cross-validation selected *K* for RCC (Supplementary Methods S7), but predictive reconstruction does not establish biological granularity. Consensus improves numerical stability at a fixed *K* without resolving uncertainty in its choice. Latent components can represent cell populations, states or tissue programs, and marker agreement alone does not uniquely identify them. Markers selected from fitted profiles and spatial correspondence assessed after fitting support interpretation, but neither provides independent validation of component identities. The estimated weights represent molecular signal contributions and require appropriate calibration before they can be interpreted as cell-number fractions.

Recovery from non-RNA measurements also remains uneven. Limited protein panels and sparse accessibility measurements can make related populations difficult to distinguish, as illustrated by the reference-free CD4 and CD8 T-cell estimates in the melanoma ATAC benchmark (Fig. 4E–G). The generalized-KL objective accommodates non-negative measurements but does not explicitly model assay-specific background or feature uncertainty. Agreement with RNA-derived patterns provides complementary support for protein components; independent composition or anatomical measurements are needed to establish accuracy. Performance without RNA also requires separate evaluation, as gains from RNA-assisted joint fitting do not establish equivalent performance in its absence.

Integrating histology, multiple samples or paired modalities also requires assumptions about how spatial and molecular patterns are related across these data sources. Morphological similarity does not necessarily imply identical molecular composition, and sample-associated profile deviations may reflect both technical and biological variation. Shared spatial weights can help recover common structures but may incompletely capture patterns specific to one modality. Future work should evaluate component stability across neighboring values of *K*, sensitivity to coupling strengths and reproducibility across independent samples, while developing assay-specific measurement models. These developments would strengthen the use of a common deconvolution framework to connect spatial molecular mixtures with tissue architecture and variation within corresponding biological programs.

## 5 Methods

### 5.1 Model formulation

spDecon represents spatial molecular measurements using a common non-negative mixture model for reference-free, reference-based, histology-informed, multi-sample and paired multi-omics analyses. Each analysis mode specifies which molecular profiles are estimated, fixed or coupled, and whether spatial weights are shared. The model formulations are described below; derivations and numerical updates are provided in Supplementary Methods S1–S3.

#### 5.1.1 Molecular mixture model

Let 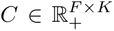 contain non-negative measurements of *F* molecular features at *S* spatial locations, hereafter referred to as spots. For a specified number of components *K*, the molecular profiles 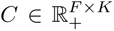 and spatial weights 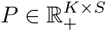 satisfy

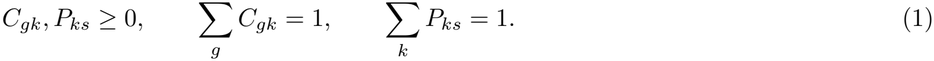

For spots with positive observed totals *t_s_* = ∑_g_G*_gs_*, the reconstructed measurements are

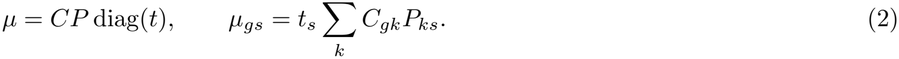

Here, *C_gk_* represents the relative abundance of feature *g* within component *k*, and *P_ks_* represents that component’s contribution to the modeled molecular signal over the fitted feature panel at spot *s*. The constraints preserve each observed spot total. Conversion to cell-number fractions additionally requires component-specific signal yields.

The molecular reconstruction loss is the generalized Kullback–Leibler (KL) divergence normalized by the total measured signal [41]:

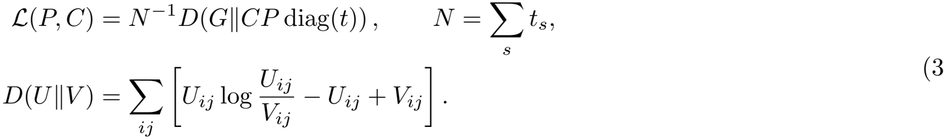

For *U_ij_* = 0, the corresponding divergence term is *V_ij_*; a positive observation reconstructed as zero gives infinite divergence. Normalization by *N* sets the scale of molecular reconstruction relative to the regularization terms (Supplementary Methods S1.1). For processed protein intensities and gene activity scores, generalized KL serves as a non-negative reconstruction criterion rather than a raw-count likelihood.

#### 5.1.2 Reference-free estimation and spatial regularization

Reference-free fitting jointly estimates *C* and *P* by minimizing

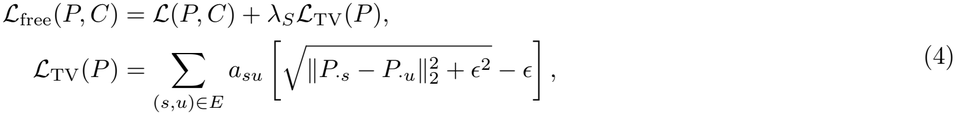

subject to Eq. (1). The graph *E* contains each undirected neighbor edge once, *a_su_* ≥ 0 denotes its coefficient, and *ɛ >* 0 is a smoothing constant. This smoothed vector total-variation penalty encourages similar component weights at neighboring spots while permitting spatial transitions; *λ_S_* ≥ 0 controls its strength. Spatial graphs remain within individual sections, so joint analyses do not require cross-section registration. Graph construction and coefficient settings are specified in Supplementary Methods S5.4, S2.2 and S3.2.

#### 5.1.3 Reference-based estimation

Cell-type profiles derived from annotated reference cells are restricted to the fitted feature panel and column-normalized to obtain *C*_ref_ . Holding these profiles fixed preserves their cell-type identities and leaves only the spatial weights to estimate:

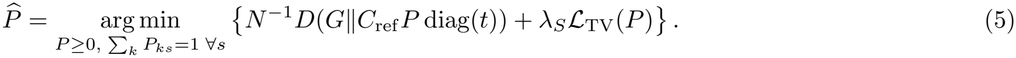

Setting *λ_S_* = 0 gives molecular-only reference-based estimation; analysis-specific spatial settings are given in the corresponding protocols. The reference-based RNA benchmarks used up to 50 COSG-ranked markers per reference cell type [56]. For cell-fraction evaluation, signal weights were divided by reference-derived signal yields per cell on the fitted panel and renormalized within spots. Reference construction and calibration are detailed in Supplementary Methods S5.6 and S8.4.

#### 5.1.4 Histology-informed estimation

Frozen pretrained HIPT and UNI encoders extract features from registered H&E images [20, 21]. Features are clustered separately for each encoder and summarized as cluster frequencies within each spot’s capture area. Concatenating these summaries with equal encoder weights gives a fixed morphology matrix 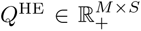.

Component-specific morphology profiles 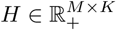 share the molecular model’s spatial weights:

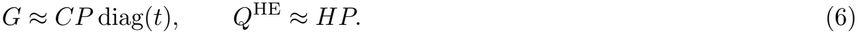

The histology-informed reference-free objective is

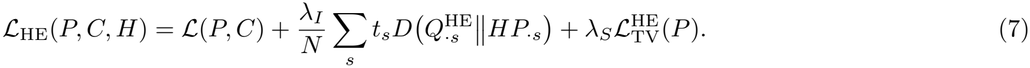

Here, *λ_I_* ≥ 0 controls morphology reconstruction, and weighting by *t_s_/N* gives each spot the same signal-based weighting as in molecular reconstruction. The spatial penalty has the form in Eq. (4), with edge coefficients incorporating coordinate proximity, morphological similarity and spot-signal weights. The molecular profiles *C*, morphology profiles *H* and weights *P* are estimated jointly. The matrices *C* and *P* satisfy Eq. (1); *H* is non-negative, and each of its columns preserves the fixed encoder-block totals of *Q*^HE^. For each section, morphology and spatial coefficients are calibrated near the RNA consensus using the same HIPT–UNI summaries and signal-weighting rules as in fitting. The paired arms share a spatial coefficient calibrated on the coordinate graph. Image processing, calibration and optimization are detailed in Supplementary Methods S2.

#### 5.1.5 Multi-sample estimation with profile deviations

Samples measured on a common feature panel share baseline molecular profiles and retain deviations specified by the experimental design. For a nested design, let *a* index groups and *b ∈ B_a_* index observed levels within group *a*. The effective profile for data block *r* is

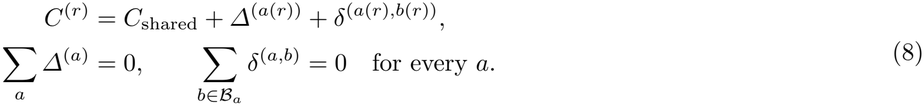

For example, *a*(*r*) can denote the patient and *b*(*r*) the condition within that patient. Effective profiles *C*^(^*^r^*^)^ and section-specific weights *P* ^(^*^r^*^)^ are non-negative with unit column sums, whereas deviations are signed. A group with only one observed nested level has zero within-group deviation. A single-factor design omits the nested term.

Let *Θ* collect the shared profile and deviations, and let *P* = *{P* ^(^*^r^*^)^*}*. The joint objective is

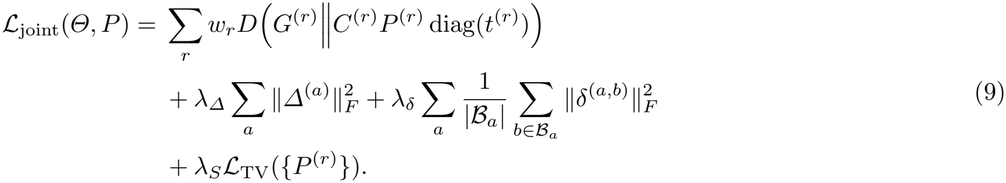

Here, 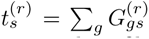. For the common-panel analyses, *w_r_* = 1*/N* , where 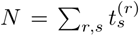. The non-negative coefficients *λ_Δ_* and *λ_δ_* control profile deviations and incorporate fixed penalty normalizers. Sections assigned to the same design levels share effective profiles but retain separate spatial weights and graphs. Centering, identifiability and the patient/nested-condition implementation are described in Supplementary Methods S3.

#### 5.1.6 Paired multi-omics estimation

Paired modalities share spatial weights at matched locations while retaining modality-specific molecular profiles. Here, *r* indexes modalities, and *G*^(^*^r^*^)^ denotes measurements after fixed scaling to balance assay totals. Stacking the measurements and profile blocks gives

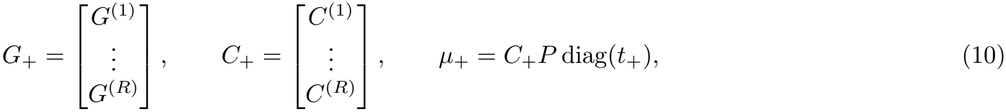

where 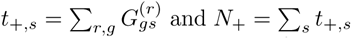. The matrices *C*_+_ and *P* are non-negative with unit column sums. Profile columns are normalized over the combined feature panel, so individual modality blocks need not have unit column sums. The shared weights represent component contributions to the combined, assay-balanced signal.

For reference-free fitting, *L* matched features define comparable, feature-scaled profiles 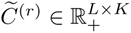, with

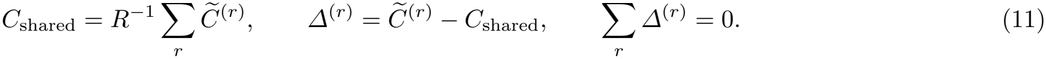

The objective is

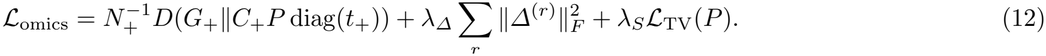

The coefficient *λ_Δ_ ≥* 0 controls coupling on matched, scaled features, while reconstruction retains every feature in each fitting panel. The spatial penalty is applied once to the shared *P* . With compatible references, modality-specific signatures are harmonized to a common component order and stacked into a fixed, column-normalized *C*_+,ref_. Estimation then follows Eq. (5) with the stacked inputs and totals. Profile penalties are constant, so only *P* is estimated. The tonsil RNA–protein analysis used reference-free fitting, whereas the P22 RNA–ATAC analysis used fixed references. Feature scaling, penalty normalization and both fitting procedures are specified in Supplementary Methods S3.4.

### 5.2 Initialization and optimization

#### 5.2.1 Structured initialization and branch fitting

Reference-free fitting uses three complementary starting representations. The all-feature branch applies KL-based non-negative matrix factorization (KL-NMF) to measurements balanced by spot totals. The variable-feature branch applies KL-NMF to features selected by clipped Pearson-residual variance. The molecular-neighborhood branch clusters log-normalized spot profiles using principal-component analysis and Louvain clustering, then refines the memberships into soft weights using Frobenius-loss NMF [41, 57, 58]. Its graph represents molecular similarity and is distinct from the coordinate graph used for spatial regularization.

Profiles from each branch are restored to the full feature panel and converted, together with their spatial weights, to column-normalized factors. Each branch is then fitted independently to the original measurements under the molecular KL objective. Transformations, scale conversion and numerical constraints are described in Supplementary Methods S1.2–S1.3.

#### 5.2.2 Component alignment, consensus and optimization

Hungarian assignment aligns the fitted components to the all-feature branch by maximizing cosine similarity between molecular profiles [59]. Corresponding profile columns and weight rows are reordered together, averaged equally across the three branches and renormalized to form a consensus initialization. This use of repeated factorizations to stabilize molecular programs [60] does not require evaluation labels.

Reference-free refinement starts from the consensus unless an analysis-specific warm start is specified. Free factors are optimized under the complete objective for the selected analysis mode. Fixed-reference analyses optimize only *P* , using the starting values specified in their protocols. The molecular solver alternates projected-gradient weight updates with non-negative profile-allocation updates. Histology and coupled-profile fits use majorization–minimization with safeguarded acceleration. Convergence requires small stationarity residuals and relative objective changes; termination at the iteration limit is recorded separately. Pseudocode, tolerances, fixed-reference starting values and the colorectal cancer warm start are provided in Supplementary Methods S1, S2.4, S9.2 and the corresponding analysis protocols.

### 5.3 Data sets and experimental design

#### 5.3.1 RNA composition benchmarks and reference conditions

RNA pseudo-spots were constructed by summing molecular counts from annotated cells. Evaluation targets comprised the realized fractions of constituent cell types and their source-cell mean expression profiles. Spatial aggregation retained measured cell locations where available; simulated designs sampled cells into prescribed mixtures on synthetic grids. Seven data sets were used for reference-free evaluation. The reference-based panel comprised Xenium lymph node, MERFISH liver and STARmap. Lymph node and liver used references from separate assays, whereas STARmap was evaluated with both a same-source reference and an independent Allen reference [32, 61]. Data sources, mixture construction, filtering and reference preparation are detailed in Supplementary Methods S5 and Data availability.

#### 5.3.2 Histology benchmarks and regional targets

Normal1 and Normal2 gastric pseudo-spots were constructed by summing Xenium counts from cells within non-overlapping capture disks [34]. Normal1 provided constituent-cell fractions assigned to pathology regions, whereas Normal2 provided qualitative image annotations. MOB and HER2ST G2/H1 supplied measured expression, registered H&E images and regional labels [1, 35, 36]. The number of annotated regions defined the comparison resolution, while spot-level regional labels were withheld from fitting. Capture geometry, annotation assignment and common evaluation support are specified in Supplementary Methods S6.

#### 5.3.3 Independent RNA–protein correspondence and ATAC benchmarks

Independent RNA–protein correspondence was evaluated using paired Xenium measurements from one RCC section, aggregated into common spatial bins. Each assay was fitted separately, and their inferred component distributions were compared without treating either assay as ground-truth cell fractions.

Spatial ATAC benchmarks followed deconvATAC [18]. The Slide-tags melanoma benchmark retained measured tissue geometry, while eight brain and heart designs used simulated mixtures [42–44]. ATAC counts and true cell-type fractions were derived from the same constituent nuclei. Reference annotations informed peak selection, but reference profiles and paired RNA were withheld from reference-free fitting. The fixed-reference ATAC profiles included source cells that contributed to the target mixtures. Preparation procedures are detailed in Supplementary Methods S7 and S8.

#### 5.3.4 Multi-sample and paired-modality applications

The colorectal cancer analysis included 12 liver sections from five patients with published pathology annotations [45]. The all-gene analysis used patient and nested-condition profile deviations; comparison with mNSF used a common panel of 480 genes (Supplementary Methods S9).

Paired tonsil RNA counts and isotype-normalized protein measurements were fitted without references. P22 RNA counts and deposited ATAC gene activity scores were fitted using reference profiles harmonized into ten cell classes [3, 54, 55]. No additional smoothing or imputation was applied to the deposited P22 gene activity scores. Feature panels, assay balancing and assay-only control fits are specified in Supplementary Methods S10.

### 5.4 Benchmarking and evaluation

#### 5.4.1 Comparator configurations and component numbers

Reference-free comparators were STdeconvolve, gwSPADE, SpatialCD, SPICEMIX, BayesTME and RETROFIT [10–15]. Reference-based RNA comparators were RCTD, cell2location, CARD and spatialDWLS [5–8]. Histology comparisons additionally included CellPie and FAST [16, 17], and multi-sample analysis included mNSF [19]. Methods received the same starting molecular measurements within each comparison, followed by their native preprocessing. Reference-free methods received the same specified component number, while reference-based components were defined by the supplied references. Retained features and optimization budgets followed each method’s workflow. Software versions, fitting settings and computational resources are detailed in Supplementary Methods S4.5, S4.6 and the analysis protocols. Published reference-based ATAC scores were reported separately from local comparisons.

Reference-free composition benchmarks specified *K* from the target cell types, and histology comparisons used the annotated regional resolution. Protein-only reconstruction cross-validation selected *K* = 9 for the independent RCC comparison. The colorectal cancer analysis used *K* = 10, tonsil used *K* = 11 based on the granularity of the RNA clustering, and P22 retained ten reference-defined cell classes. Selection procedures are detailed in the corresponding supplementary protocols.

#### 5.4.2 Component matching and validation design

After reference-free fitting, one-to-one Hungarian assignment matched inferred components to evaluation targets by maximizing PCC. RNA composition and histology evaluations used the complete evaluation support for matching and retained the assignment across metrics. These scores describe recovery on the evaluated data. Expression-profile comparisons reused the composition assignment and evaluated genes fitted by all compared methods. Reference-based estimates retained their supplied cell-type identities.

RCC correspondence and reference-free ATAC evaluations used four spatially interleaved groups. For each group, the component assignment was learned on the other three groups and evaluated on the held-out group. All spots entered model fitting; only component matching was held out. RCC correlations and hotspot Dice were averaged across component–fold pairs, whereas ATAC scores used the assembled out-of-fold matrix. RCC partition agreement used full-data matching. Separately, protein-only selection of *K* held out both spots and features for reconstruction testing (Supplementary Methods S7 and S8.5).

#### 5.4.3 Evaluation metrics and molecular interpretation

Composition recovery was evaluated using Pearson correlation (PCC), concordance correlation (CCC), root-mean-square error (RMSE), mean absolute error (MAE), total variation distance (TVD) and Jensen–Shannon measures. Expression-profile recovery used PCC over common fitted genes. Regional evaluation compared component weights with regional fractions or indicator labels, and tissue partitions with annotations using adjusted Rand index (ARI) and normalized mutual information (NMI). Boundary agreement was assessed using F1 and area under the receiver operating characteristic curve (AUROC). Histology partitions were defined by each spot’s largest native component weight; normalized CellPie factors served as composition proxies. Independent RNA–protein correspondence was assessed using component-weight correlations, hotspot Dice and partition agreement. Metric definitions, averaging axes and undefined-value conventions are provided in Supplementary Methods S4. RNA and histology analyses used Jensen–Shannon divergence, whereas ATAC analyses used its square-root distance.

Colorectal cancer marker associations and Hallmark enrichment characterized the fitted molecular profiles, separately from their agreement with pathology annotations. Tonsil marker enrichment was calculated in regions with high component weights. Germinal-center evaluation used independent pathologist-defined DGAT annotations [53], matched by barcode and the original image registration; spots with missing labels were excluded from annotation-based scoring. P22 markers excluded from fitting were used to provide descriptive anatomical context. Selected marker maps, regional enlargements and pathway analyses were used to interpret the fitted components. Selection rules, annotation provenance and calculations are detailed in Supplementary Methods S9.3, S9.4, S10.4 and S10.5, and the corresponding analysis protocols.

#### 5.4.4 Numerical repeats and score aggregation

Reference-free RNA scores were averaged over three numerical seeds on fixed mixtures before averaging equally across data sets. Overall mean ranks assigned equal weight to data-set–metric comparisons. The separate reference-free STARmap analysis also averaged three seeds. Other comparisons used one fit per method and analysis condition. Measured-ST sections and ATAC silver designs received equal weight within their respective summaries. Colorectal cancer scores were first averaged over sections within each patient and then equally over patients. Numerical seeds, simulated spots and selected sections were not treated as independent biological replicates.

### 5.5 Use of generative AI tools

We used OpenAI’s ChatGPT and Codex (GPT-6 Astra) for language polishing and programming assistance during the preparation of this work. For manuscript preparation, these tools were used selectively to improve readability, clarity, and flow while preserving the authors’ intended scientific meaning. Programming assistance was limited to code debugging, refactoring, and implementation suggestions. The study conception, methodological design, scientific analyses, interpretation of results, and conclusions were developed by the authors. All AI-assisted text was reviewed and revised by the authors, and all AI-assisted code was reviewed, tested, and modified as appropriate. The authors take full responsibility for the accuracy, integrity, and final content of the manuscript and associated code.

## 6 Data availability

Public source measurements, reference data and evaluation annotations are grouped below by analysis task. Data preparation and the construction of study-specific inputs are described in Supplementary Methods S5–S10.

For the reference-free RNA benchmark, mouse medial preoptic area (MPOA) MERFISH measurements and coordinates are available from the original Dryad deposit [22] (https://doi.org/10.5061/dryad.8t8s248); we used the pseudo-spot corpus distributed with STdeconvolve and SpatialCD [10, 12]. Annotated mouse kidney MERFISH data are available from the *SingleCellData (annotated)* Figshare deposit [23] (https://figshare.com/articles/dataset/SingleCellData_annotated_/19310672). Mouse mammary scRNA-seq data are available under GEO accession GSE150580 [24] (https://www.ncbi.nlm.nih.gov/geo/query/acc.cgi?acc=GSE150580). Cerebellum source cells accompanying the Slide-seq study are available through Single Cell Portal accession SCP354 [25] (https://singlecell.broadinstitute.org/single_cell/study/SCP354/slide-seq-study). Mouse lung counts and annotations are available from the Tabula Muris Senis Figshare collection [26] (https://figshare.com/projects/Tabula_Muris_Senis/64982). Human fetal-intestine data are available under GEO accession GSE158702 [27] (https://www.ncbi.nlm.nih.gov/geo/query/acc.cgi?acc=GSE158702). The cell-count and label files used for the cerebellum and 12-post-conception-week intestinal subsets were obtained from the RETROFIT benchmark repository [15] (https://github.com/qunhualilab/retrofit-scripts). Human lymph-node single-cell counts, sample LNReactive_BC9-10, are available from the 10x Genomics *320k scFFPE From 8 Human Tissues 320k, 16-Plex* Flex release (https://www.10xgenomics.com/datasets/320k_scFFPE_16-plex_GEM-X_FLEX). The cell-group labels used for pseudo-spot construction are a locally annotated derivative of these measurements.

For the reference-based RNA benchmark, Xenium lymph-node measurements are available from the 10x Genomics *Preview Data: FFPE Human Lymph Node with 5K Pan Tissue and Pathways Panel* release (https://www.10xgenomics.com/datasets/preview-data-xenium-prime-gene-expression); the Flex reference counts come from the release described above. MERFISH liver measurements are available from the annotated Figshare deposit [23] (https://figshare.com/articles/dataset/SingleCellData_annotated_/19310672), with liver single-cell references from Tabula Muris Senis [26] (https://figshare.com/projects/Tabula_Muris_Senis/64982). STARmap measurements originated from Wang et al. [29]; the target pseudo-spots and same-source reference are available as Dataset 10 of the Li et al. benchmark [30] (https://github.com/QuKunLab/SpatialBenchmarking). The independent Allen V1/ALM Smart-seq reference originated from Tasic et al. [61] (https://brain-map.org/our-research/cell-types-taxonomies/cell-types-database-rna-seq-data/mouse-v1-and-alm-smart-seq) and was retrieved through the Spotless data archive [32] (https://doi.org/10.5281/zenodo.8211492).

For the histology analyses, normal gastric Xenium measurements and H&E images are available from the iSCALE study [34]: Normal1, BS06-9313-1 (https://doi.org/10.5281/zenodo.15164978), and Normal2, AMS-47004 (https://doi.org/10.5281/zenodo.15164947). The authors’ processed pathology resources are available at https://upenn.box.com/s/cburekr425ibu276wyxki09q35z2o3x0. The retrieved Normal1 annotations contain region polygons; the Normal2 annotated image was used qualitatively. Mouse olfactory bulb (MOB) Replicate 11 expression, H&E and registration files are available from the original Spatial Research release [1] (https://www.spatialresearch.org/resources-published-datasets/doi-10-1126science-aaf2403/), with five-layer evaluation annotations from MERINGUE [35] (https://doi.org/10.1101/gr.271288.120). Processed HER2ST data for sections G2 and H1, including counts, H&E, coordinates and pathological region annotations, are available from the authors’ Zenodo deposit [36] (https://doi.org/10.5281/zenodo.4751624).

The paired human renal cell carcinoma (RCC) RNA–protein measurements used for independent decomposition are available from the 10x Genomics *Xenium Protein FFPE Human Renal Carcinoma* release, analyzed with Xenium Onboard Analysis 4.0.0 (https://www.10xgenomics.com/datasets/xenium-protein-ffpe-human-renal-carcinoma).

The human melanoma Slide-tags multiome data underlying the ATAC gold standard are available under Single Cell Portal accession SCP2176 [42] (https://singlecell.broadinstitute.org/single_cell/study/SCP2176/slide-tags-multiomic-snrna-seq-snatac-seq-on-human-melanoma). The cerebral-cortex multiome data underlying Brain_1–Brain_4 are available from Zhu et al. [43]: ATAC under GEO GSE204682 (https://www.ncbi.nlm.nih.gov/geo/query/acc.cgi?acc=GSE204682) and RNA under GSE204683 (https://www.ncbi.nlm.nih.gov/geo/query/acc.cgi?acc=GSE204683). The heart multiome data underlying Heart_1–Heart_4 are available through Heart Cell Atlas v2 [44] (https://www.heartcellatlas.org/), with RNA and ATAC deposits E-MTAB-12916 (https://www.ebi.ac.uk/biostudies/arrayexpress/studies/E-MTAB-12916) and E-MTAB-12919 (https://www.ebi.ac.uk/biostudies/arrayexpress/studies/E-MTAB-12919), respectively. Processed references, benchmark resources and published comparison scores are available from the deconvATAC Zenodo deposit [18] (https://doi.org/10.5281/zenodo.15089738); the eight silver-standard designs were reconstructed locally using its published simulation procedure. The paired brain and heart resources supplied ATAC fragment counts and cell annotations for these benchmarks; RNA measurements were not fitted.

The colorectal cancer macro- and micrometastasis measurements are available under GEO accession GSE294385 [45] (https://www.ncbi.nlm.nih.gov/geo/query/acc.cgi?acc=GSE294385). We used 12 liver sections from five patients, with spot-level pathology annotations from the authors’ CRC_micromets_ST repository (https://github.com/yliuup/CRC_micromets_ST), including its Meta_data directory, and molecular-program gene lists from the study’s supplementary tables. The 50 MSigDB Hallmark gene sets used for enrichment analysis [47] were obtained from the frozen Enrichr MSigDB_Hallmark_2020 library (https://maayanlab.cloud/Enrichr/#libraries).

The paired tonsil RNA–protein measurements, H&E image and spatial registration files are available from the 10x Genomics *Visium CytAssist Gene and Protein Expression Library of Human Tonsil with Add-on Antibodies, H&E, 6.5 mm (FFPE)* release (https://www.10xgenomics.com/datasets/visium-cytassist-gene-and-protein-expression-library-of-human-tonsil-with-add-on-antibodies-h-e-6-5-mm-ffpe-2-standard). We used the official Space Ranger 2.1.0 outputs, including the isotype-normalized protein measurements. The independent pathologist-defined GC annotations came from the DGAT data release [53], linked from https://github.com/osmanbeyoglulab/DGAT: Tonsil_AddOns_ADT.h5ad, field obs/pathology, for the same tonsil section.

Paired P22 mouse-brain RNA and ATAC data from Zhang et al. [3] are available under GEO accession GSE205055 (https://www.ncbi.nlm.nih.gov/geo/query/acc.cgi?acc=GSE205055). The joint analysis used RNA counts and the authors’ deposited gene activity scores from the P22mousebrain_spatial_RNA_ATAC.rds object distributed through their UCSC Cell Browser release (https://cells.ucsc.edu/brain-spatial-omics/p22-atac/). The external RNA reference was the Zeisel mouse nervous-system atlas [54], retrieved through the Bioconductor scRNAseq/ExperimentHub resource scRNAseq/zeisel-nervous/2.6.0 (https://bioconductor.org/packages/scRNAseq). The external ATAC reference comprised Snap gene-count matrices and published annotations from the Li mouse cerebrum atlas [55], available through CATlas (https://catlas.org/mousebrain/; Snap files at https://catlas.org/catlasv1/catlas_downloads/mousebrain/snap/).

## 7 Code availability

The spDecon Python package is available at https://github.com/dsong-lab/spDecon.

## 9 Acknowledgments

The authors appreciate the comments and feedback from members of the DS Lab at UConn Health (https://dsong-lab.github.io/).

## Author contributions

S.X. and D.S. conceived the study. S.X. and D.S. wrote the manuscript. Shaoyu Li and D.S. revised the manuscript. S.X. developed the spDecon software. S.X. performed the data analyses. Shuaiqi Li contributed to discussions on real-data applications.

