## Supplementary Information for "spDecon: a simple, unified model for spatial omics deconvolution"

Supplementary Methods S1–S3 give the model derivations and numerical procedures. Section S4 defines software and evaluation conventions. Sections S5–S10 provide the data construction, fitting settings and readouts for each analysis.

### S1 Core model, initialization and numerical optimization

This section expands the core model and fitting workflow in Methods, Sections 5.1.1 and 5.2. Initialization constructs starting factors; branch fitting uses the original non-negative measurements under Eq. (3). Final spatial, histology and coupled-profile refinements use their complete objectives, with settings in Sections S5.4, S2.4 and S9.2.

#### S1.1 Loss normalization and spatial derivatives

For the generalized KL divergence in Eq. (3), a zero observation contributes its reconstructed value, including zero when both entries vanish. A positive observation reconstructed as zero has infinite loss.

The simplex constraints imply $\sum_g \mu_{gs} = t_s$, so the linear terms $-G + \mu$ in generalized KL cancel after summing features. On the feasible set, the molecular objective can therefore be written as

$$\mathcal{L}(P, C) = \frac{1}{N} \sum_{g,s} G_{gs} \log \frac{G_{gs}}{t_s (CP)_{gs}} = \text{constant} - \frac{1}{N} \sum_{g,s} G_{gs} \log (CP)_{gs}. \tag{S1}$$

The constant is independent of $C$ and $P$. This reduction permits allocation-based updates and explains why gradients computed from the reduced loss can differ from unrestricted generalized-KL gradients by column-wise constants without changing simplex-projected steps.

Multiplying the complete objective by a positive constant leaves its minimizers unchanged. In particular,

$$N \mathcal{L}_{\mathrm{HE}} = D(G \| \mu) + \lambda_I \sum_s t_s D(Q^{\mathrm{HE}}_{\cdot s} \| H P_{\cdot s}) + (N \lambda_S) \mathcal{L}^{\mathrm{HE}}_{\mathrm{TV}}.$$

Thus removing $1/N$ from the molecular and morphology terms requires multiplying the spatial coefficient by $N$. The same rule applies to profile-deviation coefficients when a joint objective is rescaled. Figure 1 uses schematic coefficients; the numerical settings reported here refer to the normalized objectives. The normalizer is fixed by the supplied measurements and is not a fitted parameter.

For $d_{su} = P_{\cdot s} - P_{\cdot u}$ and $\ell_{su} = (\|d_{su}\|_2^2 + \epsilon^2)^{1/2}$, the spatial gradient at spot $s$ is

$$\nabla_{P_{\cdot s}} \mathcal{L}_{\mathrm{TV}} = \sum_{u:(s,u) \in E} \frac{a_{su}}{\ell_{su}} (P_{\cdot s} - P_{\cdot u}). \tag{S2}$$

Each undirected edge contributes opposite signs to its two endpoints. This gradient is added to the molecular gradient before projection, line search and stationarity checks. For the majorization–minimization solvers, concavity of the square root gives a quadratic upper bound at the current iterate. With $q_{su} = \lambda_S a_{su} / \ell_{su}$ fixed during that update, twice the weighted degree, $h_s = 2 \sum_u q_{su}$, bounds the resulting graph-Laplacian quadratic by independent spot terms.

#### S1.2 Initialization and full-feature restoration

The three branches are denoted $\mathcal{A}$ (all features), $\mathcal{R}$ (highly variable features) and $\mathcal{L}$ (molecular profile-based clustering). Spot totals are balanced for initialization:

$$t_{\mathrm{med}} = \mathrm{median}_s \, t_s, \qquad e_s = \frac{t_s}{t_{\mathrm{med}}}, \qquad G^{\mathrm{bal}}_{gs} = \frac{G_{gs}}{e_s}. \tag{S3}$$

All-feature initialization factorizes $G^{\mathrm{bal}} \approx VU$, with $U \in \mathbb{R}_+^{K \times S}$ and $V \in \mathbb{R}_+^{F \times K}$. NNDSVDa is followed by multiplicative KL-NMF updates, using at most 200 iterations and tolerance $10^{-4}$ [41, 57].

The highly variable feature branch uses a null model in which spots share the same relative feature composition and differ only in total signal. Its expected signals and clipped Pearson residuals are

$$\mu^{\mathrm{null}}_{gs} = \max\left( t_s \frac{\sum_u G_{gu}}{N}, 10^{-10} \right), \qquad R_{gs} = \mathrm{clip}\left( \frac{G_{gs} - \mu^{\mathrm{null}}_{gs}}{\sqrt{\mu^{\mathrm{null}}_{gs}}}, -\sqrt{S}, \sqrt{S} \right). \tag{S4}$$

Pearson scaling accounts for the dependence of count variance on the mean, and clipping limits the influence of extreme observations. Features are ranked by the population variance of these residuals across spots. The branch retains

$\min(5000, \max\{K, \lceil 0.25F \rceil\})$ features, resolving ties in input order, and applies the same KL-NMF settings to their balanced measurements.

For the neighborhood branch, let $\mathcal{F}_{\text{det}}$ contain features detected in more than 5% of spots. The transformed input is

$$Z_{gs} = \log\left(1 + 10^4 \frac{G_{gs}}{\max\{\sum_{h \in \mathcal{F}_{\text{det}}} G_{hs}, 10^{-10}\}}\right), \qquad g \in \mathcal{F}_{\text{det}}. \tag{S5}$$

Randomized PCA reduces the spot vectors to $\min(50, S-1, |\mathcal{F}_{\text{det}}|)$ dimensions. Louvain clustering uses an initial $\min(20, S-1)$ neighbors, resolution boundaries $[0.5, 2.0]$ and ten internal random states (0–9), choosing the state with the highest graph modularity [58]. If the search cannot obtain exactly $K$ groups, the neighbor count increases by a factor of 1.5, rounded upward and capped at $S-1$; an unsuccessful final search raises an error. Benchmark-specific resolution-search exceptions are recorded with the corresponding data sets. Group labels initialize nearly one-hot $U$ with a $10^{-10}$ floor, and group-mean log profiles initialize $V$. Ten multiplicative Frobenius-NMF updates soften the memberships. This graph uses molecular similarity rather than tissue coordinates.

*Full-feature restoration and factor conversion.* For the highly variable feature and molecular profile-based branches, we retain $U$ and recover profiles over all balanced-count features:

$$V^{\text{full}} = G^{\text{bal}} U^{\mathsf{T}} (U U^{\mathsf{T}} + \eta I_K)^{-1}, \qquad \eta = 10^{-8} \max\left(\frac{\operatorname{tr}(U U^{\mathsf{T}})}{K}, 1\right). \tag{S6}$$

Entries are floored at $10^{-10}$, followed by 75 updates with $U$ fixed:

$$V \leftarrow V \odot \frac{[G^{\text{bal}} \oslash (VU)] U^{\mathsf{T}}}{\mathbf{1}_F (U \mathbf{1}_S)^{\mathsf{T}}}. \tag{S7}$$

Here $\odot$ and $\oslash$ are element-wise operations; denominators and profile entries are protected by $10^{-10}$. With $q_k = \sum_g V_{gk}$, each branch is converted to the constrained factors by

$$P^{(0)} = \operatorname{ColNorm}(\operatorname{diag}(q) U), \qquad C^{(0)} = \operatorname{ColNorm}(V), \tag{S8}$$

Here ColNorm divides each column by its sum. The profile totals transfer the scale of $V$ into the spot weights before column normalization. The all-feature branch already supplies full profiles and uses the same conversion.

#### S1.3 Alternating updates on the original measurements

Each branch minimizes Eq. (3) on the original $G$. Columns of both factors satisfy

$$\Delta_\delta^{d-1} = \{x \in \mathbb{R}^d : x_j \geq \delta, \ \sum_j x_j = 1\}, \qquad \delta = 10^{-8}. \tag{S9}$$

With $A = CP$ and $\epsilon = 10^{-12}$, the gradients are

$$E_{gs} = \frac{t_s - G_{gs} / \max(A_{gs}, \epsilon)}{N}, \qquad \nabla_P \mathcal{L} = C^{\mathsf{T}} E, \qquad \nabla_C \mathcal{L} = E P^{\mathsf{T}}. \tag{S10}$$

For fixed $C$, weights are updated by column-wise projected-gradient steps:

$$P \leftarrow \operatorname{Project}_{\Delta_\delta^{K-1}} (P - \alpha \nabla_P \mathcal{L}). \tag{S11}$$

The initial step gives a maximum column-centered displacement of 0.05. Armijo backtracking uses coefficient $10^{-4}$ and at most 40 halvings; subsequent step proposals use Barzilai–Borwein scaling when the curvature denominator is positive. Step sizes lie in $[10^{-20}, 10^8]$.

For fixed $P$, the profile update allocates feature signal among components:

$$r_{gsk} = \frac{C_{gk} P_{ks}}{\sum_{j=1}^K C_{gj} P_{js}}, \qquad T_{gk} = \sum_s G_{gs} r_{gsk}. \tag{S12}$$

The pooled signal $T$ is computed as $C \odot [(G \oslash \max(A, \epsilon)) P^{\mathsf{T}}]$, followed by

$$C_{gk} \leftarrow \delta + (1 - F\delta) \frac{T_{gk}}{\sum_h T_{hk}}, \tag{S13}$$

and column renormalization for floating-point drift. Each outer iteration permits at most 100 weight updates and 100 profile updates.

#### S1.4 Alignment, consensus and stopping criteria

Completed branch profiles are matched to the all-feature branch using cosine similarity:

$$
\begin{aligned}
\Xi_{kj}^{(a)} &= \frac{(C_{\cdot k}^{(\mathcal{A})})^{\mathsf{T}} C_{\cdot j}^{(a)}}{\|C_{\cdot k}^{(\mathcal{A})}\|_2 \|C_{\cdot j}^{(a)}\|_2}, \\
\pi_a &= \underset{\pi \in \mathfrak{S}_K}{\arg\max} \sum_{k=1}^{K} \Xi_{k,\pi(k)}^{(a)}, \qquad a \in \{\mathcal{R}, \mathcal{L}\}.
\end{aligned}
\tag{S14}
$$

Hungarian assignment finds the permutation [59], with profile norms floored at $10^{-12}$. The same permutation reorders rows of $P$ and columns of $C$. Writing the aligned factors as $\widetilde{P}^{(a)}, \widetilde{C}^{(a)}$, their consensus uses fixed weights of one third:

$$
P_{\mathrm{con}} = \mathrm{ColNorm}\left(\frac{1}{3}\sum_{a=1}^{3} \widetilde{P}^{(a)}\right), \qquad C_{\mathrm{con}} = \mathrm{ColNorm}\left(\frac{1}{3}\sum_{a=1}^{3} \widetilde{C}^{(a)}\right). \tag{S15}
$$

These factors initialize the final refinement on the original $G$. In spatial, histology and joint analyses, $(P_0, C_0) = (P_{\mathrm{con}}, C_{\mathrm{con}})$ denotes the consensus before any post-consensus refinement. The appropriate spatial, image and profile-coupling terms enter the subsequent optimization together (Supplementary Methods S5.4, S2.4 and S9.2). The stopping rules below describe the molecular branch fits and the molecular-only solver; they do not replace the full-objective stopping checks of these extensions.

For a factor $X$ with $d$ entries per column, stationarity is measured by

$$
\kappa(X) = \max_{i,j} \left| X - \mathrm{Project}_{\Delta_\delta^{d-1}} (X - \nabla_X \mathcal{L}) \right|_{ij}. \tag{S16}
$$

With $\mathcal{L}_t$ denoting the objective after outer iteration $t$, convergence requires

$$
\kappa(P) \le 10^{-4}, \qquad \kappa(C) \le 10^{-4}, \qquad \frac{|\mathcal{L}_t - \mathcal{L}_{t-1}|}{\max(|\mathcal{L}_{t-1}|, 10^{-12})} \le 10^{-6} \tag{S17}
$$

for five consecutive iterations, after at least three outer iterations. The maximum is 500 outer iterations; reaching the limit is recorded separately from convergence. Initialization runs on CPU, and refinement requests CUDA float32 with a CPU fallback. The final loss is recomputed in float64. These criteria assess numerical stationarity of the fitted objective.

#### S1.5 End-to-end fitting procedure

The following procedure describes one numerical seed of a reference-free fit. Numerical seeds repeat this complete procedure; the three initialization branches are internal to each fit. Table S1 summarizes the core settings.

1. Read the non-negative fitting matrix, positive spot totals, component number and applicable coordinates. For joint fitting, also read the block identities, experimental-design mappings or matched assay locations. Construct the fixed graph and, where applicable, image summaries and feature correspondences without evaluation labels.
2. Construct all-feature, residual-selected and molecular-neighborhood starts using Eqs. (S3)–(S5). Restore full-feature profiles where required and convert each factor pair using Eqs. (S6)–(S8).
3. For each branch independently, return to the original measurements. Alternate constrained $P$ and $C$ updates, evaluate the molecular objective and projected stationarity residuals, and stop at the branch criterion or record that the iteration cap was reached. Retain the fitted factors and convergence status.
4. Match each branch's profile columns to the all-feature solution by Eq. (S14). Apply the same permutation to the corresponding weight rows. Average the three aligned pairs with weights $1/3$ and renormalize to obtain Eq. (S15).
5. Initialize the requested complete model from this unrefined consensus. For histology, initialize $H$ under its block constraints. For fresh multi-sample fitting, copy the common starting profile to the observed profile groups. For paired reference-free fitting, use the balanced stacked measurements. Keep graph edges, image summaries and calibrated coefficients fixed during refinement.
6. Update the free factors under the complete molecular, spatial, morphology and profile-deviation objective. Recompute group means from effective profiles after profile updates. Accept accelerated or polishing steps only under the specified objective safeguard; check all free-factor stationarity residuals and relative objective change at the recorded intervals. Save the factors, objective trace, constraints and convergence status.
7. Apply evaluation-only component assignment or display alignment after fitting. Do not feed target fractions, tissue labels, marker-map agreement or evaluation scores into these updates.

Fixed-reference fitting replaces profile initialization and updates by a supplied ordered signature matrix. RNA composition benchmarks and P22 begin from uniform weights. Fixed-reference ATAC instead aligns each structured start to the supplied profiles, fits only its weights, averages the three weight estimates and refines with the profiles still fixed. The all-gene colorectal cancer fit uses the documented patient-only warm start in Supplementary Methods S9.2. These branches retain the same separation between fitting and evaluation.

Table S1: Core initialization and molecular-branch settings. Extension-specific settings are reported with their respective objectives and data sets.

| Step | Setting |
| --- | --- |
| Balanced initialization | Divide spot totals by their median; no change to the subsequent fitting matrix |
| All-feature and selected-feature NMF | NNDSVDa, KL multiplicative updates, at most 200 iterations, tolerance $10^{-4}$ |
| Residual-selected panel | $\min(5000, \max\{K, \lceil 0.25F \rceil\})$ features; residual clipping at $\pm\sqrt{S}$ |
| Molecular-neighborhood start | Detection $> 5\%$; up to 50 PCs; initial 20 neighbors; ten internal Louvain states; ten Frobenius-NMF updates |
| Full-feature restoration | Ridge scale in Eq. (S6); 75 fixed-membership KL profile updates |
| Molecular branch optimization | At most 500 outer iterations and 100 updates per factor block; simplex floor $10^{-8}$ |
| Branch stopping | Both projected residuals $\leq 10^{-4}$ and relative loss change $\leq 10^{-6}$ for five successive checks, after at least three outer iterations |
| Alignment and consensus | Profile-cosine Hungarian assignment; three equal weights; column renormalization |

### S2 Histology extension: features and optimization

#### S2.1 Image features and spot-level morphology

Pretrained histological embeddings have also been used for spatial gene-expression resolution enhancement [62]. Registered, unannotated H&E images were rescaled to $0.5\,\mu\mathrm{m}$ per pixel. Histological features combined local morphology and broader tissue context using frozen HIPT and UNI encoders [20, 21]. HIPT processed $256 \times 256$-pixel tiles subdivided into $16 \times 16$-pixel patches, using 16 shifted passes. Contextual features were interpolated to the patch grid and concatenated with local features and downsampled RGB channels. UNI processed $224 \times 224$-pixel tiles; normalized patch-token outputs were reshaped into a $14 \times 14$ grid and assembled at their original image positions, with RGB and two normalized image-coordinate channels appended. Both encoders thus supplied features on an $8 \times 8\,\mu\mathrm{m}^2$ grid. Each whole-section feature block underwent PCA retaining at least 99% of variance, using an exact-covariance calculation. No RNA measurements, reference profiles or region labels entered these image features.

We adapted the continuous features to the deconvolution model using two independent 16-word dictionaries. For each encoder, MiniBatchKMeans used up to 30,000 sampled within-capture feature positions, seed 0, five initializations, batch size 2,048 and at most 300 iterations. For encoder $b$, let $\Omega_s^{(b)}$ contain its image positions inside spot $s$ and let $z^{(b)}(u)$ be the assigned image word. Define

$$q_{hs}^{(b)} = \frac{1}{|\Omega_s^{(b)}|} \sum_{u \in \Omega_s^{(b)}} \mathbf{1}\{z^{(b)}(u) = h\}, \qquad Q_{\cdot s}^{\mathrm{HE}} = \frac{1}{2} \begin{bmatrix} q_{\cdot s}^{\mathrm{HIPT}} \\ q_{\cdot s}^{\mathrm{UNI}} \end{bmatrix} \in \mathbb{R}_+^{32}. \tag{S18}$$

Each block sums to $1/2$. The dictionaries describe image patterns, with 16 words per encoder independently of molecular rank $K$. The resulting non-negative frequencies enter the coupled KL objective through the shared spot weights $P$. $Q^{\mathrm{HE}}$ remains fixed during deconvolution; $H$ is learned.

#### S2.2 Spatial graph and morphology-dependent weights

Each spot proposes its four nearest neighbors. If $d_0$ is the median nearest-neighbor distance, candidate edges with $d_{st} > 1.5d_0$ are removed, directed weights are symmetrized by their maximum, and each undirected edge is counted once:

$$w_{st}^{\mathrm{coord}} = \exp[-d_{st}^2/(2d_0^2)], \qquad Z = \sum_{(s,t) \in E} w_{st}^{\mathrm{coord}} > 0. \tag{S19}$$

Morphology-dependent weights are

$$h_{st} = \sum_{j=1}^{32} (\sqrt{Q_{js}^{\mathrm{HE}}} - \sqrt{Q_{jt}^{\mathrm{HE}}})^2, \qquad w_{st}^{\mathrm{HE}} = w_{st}^{\mathrm{coord}} \exp(-h_{st}/\tau), \tag{S20}$$

where $\tau$ is the median strictly positive $h_{st}$; coordinate weights are retained if none are positive. For $v_s = t_s/(N/S)$ and $\nu_{st} = 2v_s v_t/(v_s + v_t)$, the penalty is

$$\mathcal{L}_{\mathrm{TV}}(P) = \sum_{(s,t) \in E} \frac{w_{st}}{Z} \nu_{st} \left[ \sqrt{\|P_{\cdot s} - P_{\cdot t}\|_2^2 + \epsilon^2} - \epsilon \right], \qquad \epsilon = 0.02. \tag{S21}$$

In Eq. (4), these coefficients correspond to $a_{st} = w_{st}\nu_{st}/Z$. The RNA+TV arm uses $w^{\mathrm{coord}}$ and the H&E arm uses $w^{\mathrm{HE}}$. Both use the coordinate-weight normalizer $Z$ and fixed edges. Thus the paired comparison includes both morphology reconstruction and morphology-dependent spatial coupling.

##### S2.3 Fixed coefficients

The default calibration multipliers were $\alpha_I = 0.30$ and $\alpha_S = 0.05$. For a column-wise simplex gradient, define $\mathcal{T}(J) = J - K^{-1}\mathbf{1}_K(\mathbf{1}_K^{\mathsf{T}}J)$. Gradient-scale calibration has the form

$$u_I = \frac{\|\mathcal{T}(E_R)\|_F}{\max(\|\mathcal{T}(E_I)\|_F, 10^{-12})}, \quad u_S = \frac{\|\mathcal{T}(E_R)\|_F}{\max(\|\mathcal{T}(E_S)\|_F, 10^{-12})}, \quad \lambda_I = 0.30u_I, \quad \lambda_S = 0.05u_S. \tag{S22}$$

All five sections followed the same calibration procedure. Within each section, calibration used the HIPT–UNI morphology matrix $Q^{\mathrm{HE}}$ supplied to joint fitting. Calibration started from the aligned RNA consensus $(P_0, C_0)$ at $P_c = 0.9P_0 + 0.1/K$ and $C = C_0$. Initial $H$ was fitted to $Q^{\mathrm{HE}}$ with the spot-signal weights and encoder-block constraints used in the joint objective. Here, $E_R$, $E_I$ and $E_S$ are gradients with respect to $P$ of the molecular loss, morphology loss with unit coefficient, and coordinate-TV penalty with unit coefficient, respectively. The image gradient includes $t_s/N$, and the spatial gradient includes the edge-signal factor $\nu_{st}$ in Eq. (S21). Spatial calibration uses coordinate weights $w^{\mathrm{coord}}$ so that both arms share the same $\lambda_S$. The H&E arm then uses $Q^{\mathrm{HE}}$ to define its morphology-dependent edge weights. Coefficients in Table S2 remain fixed during fitting. Annotation labels and evaluation scores do not enter calibration.

Table S2: Fixed coefficients for the paired histology fits. All fits used $\epsilon = 0.02$ and seed 0.

| Data set | $\lambda_I$ | $\lambda_S$ | H&E iterations |
|---|---:|---:|---:|
| MOB | 0.011059815 | 0.001934039 | 800 |
| HER2ST G2 | 0.022056959 | 0.005107579 | 2,010 |
| HER2ST H1 | 0.016064371 | 0.004268967 | 1,180 |
| Normal1 | 0.093955955 | 0.040991433 | 850 |
| Normal2 | 0.113014097 | 0.026713816 | 210 |

##### S2.4 Direct joint optimization from consensus

Each arm started from the same equal-weight consensus of the three aligned RNA branch fits, $(C_0, P_0) = (C_{\mathrm{con}}, P_{\mathrm{con}})$ in Eq. (S15). Initial $H$ was obtained by exposure-weighted nonnegative least squares followed by block normalization and weighted-KL profile updates. Columns of $C$ and $P$ sum to one, and morphology profiles satisfy

$$H_{hk} \geq \delta, \qquad \sum_{h \in \mathcal{I}_b} H_{hk} = \tfrac{1}{2}, \qquad b \in \{\mathrm{HIPT}, \mathrm{UNI}\}, \quad \delta = 10^{-8}. \tag{S23}$$

The same numerical floor applies to $C$ and $P$.

The float64 MM solver directly optimized Eq. (7) over $C, P, H$, with safeguarded SQUAREM acceleration [63] and up to five internal $P$-polishing steps every 50 cycles. Profile updates used floor-constrained EM substeps; $P$ updates retained the complete coupled objective. The RNA+TV control used the same solver and consensus while optimizing $C, P$ without image reconstruction.

With $\Pi_P, \Pi_C$ denoting column-simplex projections and $\Pi_H$ the block-simplex projection, the joint stationarity criterion was

$$\kappa = \max\left\{\|P - \Pi_P(P - S\nabla_P\mathcal{L}_{\mathrm{HE}})\|_{\max}, \|C - \Pi_C(C - \nabla_C\mathcal{L}_{\mathrm{HE}})\|_{\max}, \|H - \Pi_H(H - \nabla_H\mathcal{L}_{\mathrm{HE}})\|_{\max}\right\}. \tag{S24}$$

Checks every ten cycles required $\kappa \leq 10^{-4}$ and relative objective change at most $10^{-6}$, using denominator $\max(1, |\mathcal{L}_{\mathrm{previous}}|)$, after at least twenty cycles and before a 20,000-cycle cap. All ten paired fits met these local stopping criteria; they do not establish a global optimum.

##### S2.5 Morphology derivatives and profile allocation

Writing $V = HP$ and $E_I = N^{-1}(\mathbf{1} - Q^{\mathrm{HE}} \oslash V)\,\mathrm{diag}(t)$, the complete gradients are

$$\begin{aligned} \nabla_H\mathcal{L}_{\mathrm{HE}} &= \lambda_I E_I P^{\mathsf{T}}, \\ \nabla_P\mathcal{L}_{\mathrm{HE}} &= \nabla_P\mathcal{L} + \lambda_I H^{\mathsf{T}}E_I + \lambda_S\nabla_P\mathcal{L}_{\mathrm{TV}}^{\mathrm{HE}}. \end{aligned} \tag{S25}$$

The morphology allocation for feature $h$ and component $k$ is

$$A_{hk}^{H} = H_{hk}\sum_s t_s \frac{Q_{hs}^{\mathrm{HE}}P_{ks}}{(HP)_{hs}}.$$

Numerical denominators are floored. The profile step minimizes the allocation auxiliary $-\sum_{hk} A^H_{hk} \log H_{hk}$ separately within each encoder block under Eq. (S23). Molecular profiles use their corresponding allocation auxiliary. Spatial weight steps retain both molecular and morphology terms together with the graph majorizer in Supplementary Methods S1.1. The shared weights therefore receive both measurement gradients before constrained optimization; morphology is not a post-fit smoothing operation.

### S3 Joint sample and modality models

#### S3.1 Design mappings, centering and identifiability

The mappings in Eq. (8) assign sections to experimental-design levels; several sections can share a profile. The colorectal cancer analysis uses patient and within-patient condition levels (Section S3.3). Conditions are centered within patients, and patient means are centered across patients. This shared profile need not equal the mean of all section profiles when the design is unbalanced. Additional design factors require explicit mappings and identifiability constraints: zero-sum constraints alone cannot separate fully confounded effects in a crossed design.

For single-factor coupling, let $r = 1, \ldots, R$ index groups and let $\widetilde{C}^{(r)}$ denote comparable profiles. Common-panel samples use $\widetilde{C}^{(r)} = C^{(r)}$; paired modalities use the matched-feature scaling below. Centering gives

$$C_{\text{shared}} = \frac{1}{R} \sum_r \widetilde{C}^{(r)}, \qquad \widetilde{C}^{(r)} = C_{\text{shared}} + \varDelta^{(r)}, \qquad \sum_r \varDelta^{(r)} = 0. \tag{S26}$$

For fixed effective profiles, this mean minimizes the quadratic deviation penalty:

$$\underset{A}{\arg\min} \sum_{r=1}^{R} \|\widetilde{C}^{(r)} - A\|_F^2 = \frac{1}{R} \sum_r \widetilde{C}^{(r)} = C_{\text{shared}}. \tag{S27}$$

The implementation fits effective profiles and recomputes their mean, rather than optimizing redundant shared and deviation variables independently. This determines their decomposition for given profiles without establishing uniqueness of the factorization.

In the common-panel model, profile columns sum to one, so deviation columns sum to zero over features. Nonzero deviations must therefore include positive and negative entries; imposing non-negativity would force them to zero. The scaled cross-modal profiles are not separately simplex-normalized. Non-negativity always applies to effective reconstruction factors. Deviations describe relative profile differences and do not distinguish biological from technical effects or establish differential-expression significance.

#### S3.2 Multiple samples with group-specific molecular profiles

Let $\ell$ index tissue sections and let $r(\ell)$ identify the sample or patient whose molecular profile is used by section $\ell$. All sections share $F$ fitted molecular features and $K$ component identities. Each $C^{(r)} \in \mathbb{R}_+^{F \times K}$ and $P^{(\ell)} \in \mathbb{R}_+^{K \times S_\ell}$ has unit column sums, and $t_s^{(\ell)}$ is the observed total over the fitted features. With $N = \sum_{\ell,g,s} G_{gs}^{(\ell)}$, the joint objective is

$$\begin{aligned}
\mathcal{L}_{\text{sample}} = {} & \frac{1}{N} \sum_\ell D\Big(G^{(\ell)} \Big\| C^{(r(\ell))} P^{(\ell)} \operatorname{diag}(t^{(\ell)})\Big) \\
& + \frac{\eta F}{2RK} \sum_r \|C^{(r)} - C_{\text{shared}}\|_F^2 + \lambda_S \mathcal{L}_{\text{TV}}.
\end{aligned} \tag{S28}$$

The consensus averages groups equally, whereas the molecular loss weights their observations by measured signal through the common denominator $N$. This is the single-factor case of Eq. (9), with $w_r = 1/N$ and $\lambda_\varDelta = \eta F/(2RK)$.

The spatial term averages a smoothed vector total-variation penalty over all within-section edges:

$$\mathcal{L}_{\text{TV}} = \frac{1}{|\mathcal{E}|} \sum_{(i,j) \in \mathcal{E}} \left[ \sqrt{\|p_i - p_j\|_2^2 + \epsilon^2} - \epsilon \right]. \tag{S29}$$

Every undirected edge is counted once with unit weight. Sections retain separate coordinates and have no cross-section edges. The patient-only fit used to initialize the hierarchical colorectal cancer model used $\eta = 10$, $\lambda_S = 0.05$ and $\epsilon = 0.02$. These coefficients multiply the losses as written and do not use the histology calibration.

##### S3.3 Patient and nested-condition profiles for colorectal liver metastases

For the colorectal cancer cohort, let $p = 1, \ldots, D$ index patients and let $c \in \mathcal{C}_p$ index the observed conditions of patient $p$. The effective expression profiles satisfy

$$
\begin{aligned}
\overline{C}^{(p)} = \frac{1}{|\mathcal{C}_p|} \sum_{c \in \mathcal{C}_p} C^{(p,c)}, \qquad C_{\text{shared}} = \frac{1}{D} \sum_p \overline{C}^{(p)}, \\
C^{(p,c)} = C_{\text{shared}} + \Delta^{(p)} + \delta^{(p,c)}, \qquad \Delta^{(p)} = \overline{C}^{(p)} - C_{\text{shared}}, \quad \delta^{(p,c)} = C^{(p,c)} - \overline{C}^{(p)}.
\end{aligned} \tag{S30}
$$

Thus $\sum_p \Delta^{(p)} = 0$ and $\sum_{c \in \mathcal{C}_p} \delta^{(p,c)} = 0$. Effective profiles and spot weights remain non-negative with unit column sums; the deviations are signed. Conditions contribute equally to their patient's mean regardless of their numbers of sections, and the five patients contribute equally to the shared profile. Sections sharing a patient and condition use the same effective profile but retain their own weights and coordinates. The objective is

$$
\begin{aligned}
\mathcal{L}_{\text{CRC}} = {} & \frac{1}{N} \sum_{\ell} D\Big( G^{(\ell)} \Big\| C^{(p(\ell),c(\ell))} P^{(\ell)} \operatorname{diag}(t^{(\ell)}) \Big) \\
& + \frac{\eta_P F}{2DK} \sum_p \|\Delta^{(p)}\|_F^2 + \frac{\eta_C F}{2DK} \sum_p \frac{1}{|\mathcal{C}_p|} \sum_{c \in \mathcal{C}_p} \|\delta^{(p,c)}\|_F^2 + \lambda_S \mathcal{L}_{\text{TV}}.
\end{aligned} \tag{S31}
$$

We used $D = 5$, $K = 10$, $\eta_P = 10$, $\eta_C = 20$, $\lambda_S = 0.05$ and TV smoothing $\epsilon = 0.02$. The molecular likelihood remains total-count weighted; the equal-patient centering does not make it patient balanced. The existing exploratory penalty settings were retained without tuning to pathology agreement or pathway direction.

##### S3.4 Paired modalities, feature matching and profile scaling

For paired assays, let $G^{(r)}$ denote each non-negative assay matrix after its fixed scalar signal balancing, with columns ordered by matched spatial location. Stack the matrices and their native profile blocks vertically:

$$
G_+ = \begin{bmatrix} G^{(1)} \\ \vdots \\ G^{(R)} \end{bmatrix}, \qquad C_+ = \begin{bmatrix} C^{(1)} \\ \vdots \\ C^{(R)} \end{bmatrix}, \qquad G_+ \approx C_+ P \operatorname{diag}(t_+). \tag{S32}
$$

Here $t_{+,s} = \sum_{r,g} G_{gs}^{(r)}$, $N_+ = \sum_s t_{+,s}$, and columns of $C_+$ and $P$ sum to one. Individual modality blocks of $C_+$ need not have unit column sums. The reconstruction term in Eq. (12) is the sum of the modality-block KL losses, with shared $P$, shared spot totals $t_+$ and common normalizer $N_+$. This is the paired formulation used for tonsil RNA–protein and P22 RNA–ATAC.

The profile coupling uses $L$ explicitly matched features in the same correspondence order. Define $q_g^{(r)} = \sum_s G_{gs}^{(r)} / N_+$ and let $C_{\text{match}}^{(r)}$ and $q_{\text{match}}^{(r)}$ select the matched rows. For positive matched feature frequencies, the comparable profiles are

$$
\widetilde{C}^{(r)} = \frac{1}{L} \operatorname{diag}(q_{\text{match}}^{(r)})^{-1} C_{\text{match}}^{(r)}, \qquad \mathcal{R}_{\Delta} = \frac{\eta L}{2RK} \sum_r \|\Delta^{(r)}\|_F^2. \tag{S33}
$$

Thus $\lambda_{\Delta} = \eta L/(2RK)$ in Eq. (12); $\eta$ is the implementation parameter, and $L/(2RK)$ is its fixed normalizer. Scaling compares feature-relative contributions within components, while the reconstruction retains the native assay dimensions. RNA–protein links use one-to-one gene–antibody target correspondences; ambiguous targets and features lacking a partner are excluded from the coupling but remain in the fitting panel. RNA–ATAC links match gene identifiers between RNA and gene activity features. This transformation does not equate RNA abundance with protein abundance or chromatin activity.

For two modalities, writing $A^{(r)} = L\widetilde{C}^{(r)}$ gives the equivalent pairwise penalty

$$
\mathcal{R}_{\Delta} = \frac{\eta}{8KL} \|A^{(1)} - A^{(2)}\|_F^2. \tag{S34}
$$

The reference-free tonsil fits use $\eta = 10$ and apply Eq. (S29) once to the shared $P$, with $\lambda_S = 0.05$ and $\epsilon = 0.02$. No additional private weight vectors are introduced.

For fixed-reference paired fitting (Methods, Section 5.1.6), the supplied modality profiles must share the same ordered component identities, match their respective assay feature rows and use scales compatible with the balanced inputs. Their stacked matrix $C_{+,\text{ref}}$ is non-negative with unit column sums over the combined panel; separate unit normalization of every modality block would not satisfy this stacked constraint. Holding this matrix fixed gives

$$
\widehat{P} = \operatorname*{arg\,min}_{P \geq 0,\ \sum_k P_{ks} = 1} \frac{1}{N_+} D(G_+ \| C_{+,\text{ref}} P \operatorname{diag}(t_+)) + \lambda_S \mathcal{L}_{\text{TV}}(P). \tag{S35}
$$

Any profile-deviation penalty is constant with respect to $P$ and can be omitted. Matched-feature coupling is therefore unnecessary for estimating the shared weights once all profiles are fixed. This is the fixed-profile restriction of the paired model; tonsil estimates profiles without references, whereas P22 holds its ten-class reference profiles fixed.

#### S3.5 Coupled-profile derivatives and majorization updates

For common-panel single-factor coupling, differentiating the centered quadratic penalty gives

$$\nabla_{C^{(r)}} \mathcal{R}_{\Delta} = \frac{\eta F}{RK} \Delta^{(r)}. \tag{S36}$$

The dependence of the mean on every profile is included: the additional mean-derivative terms cancel because $\sum_r \Delta^{(r)} = 0$. In the nested colorectal cancer model, differentiation with respect to one effective condition profile yields

$$\nabla_{C^{(p,c)}} (\mathcal{R}_P + \mathcal{R}_C) = \frac{F}{DK|\mathcal{C}_p|} \left[ \eta_P \Delta^{(p)} + \eta_C \delta^{(p,c)} \right]. \tag{S37}$$

Both penalties therefore enter profile estimation, including the unequal numbers of observed conditions per patient. For matched modality rows, the scaling in Eq. (S33) gives

$$\nabla_{C^{(r)}_{\text{match}}} \mathcal{R}_{\Delta} = \frac{\eta}{RK} \operatorname{diag}(q^{(r)}_{\text{match}})^{-1} \Delta^{(r)}. \tag{S38}$$

Unmatched rows receive no profile-coupling gradient. Reconstruction and simplex constraints still apply to their complete native blocks.

The shared–deviation solver operates on the effective non-negative profiles. At the current factors, normalized allocation counts for profile group $r$ are

$$A^{(r)}_{gk} = \frac{C^{(r)}_{gk}}{N} \sum_{\ell: r(\ell)=r} \sum_s \frac{G^{(\ell)}_{gs} P^{(\ell)}_{ks}}{(C^{(r)} P^{(\ell)})_{gs}}. \tag{S39}$$

Denominators use the numerical floor. These counts define the molecular auxiliary $-\sum_{r,g,k} A^{(r)}_{gk} \log C^{(r)}_{gk}$. The profile penalty is quadratic in the effective profiles. For the nested model, its exact Hessian over profile groups is assembled from the patient-averaging, patient-centering and within-patient residual operators. A curvature bound at least as large as its greatest eigenvalue supplies a separable quadratic majorizer. For a current profile vector $x^{(0)}$, its linear term is the penalty gradient minus $hx^{(0)}$; the molecular allocation counts are fixed during this auxiliary update.

Each profile-column or spatial-weight subproblem has the form

$$\underset{x_j \geq d,\ \sum_j x_j = 1}{\text{minimize}} \left\{ -\sum_j a_j \log x_j + \frac{h}{2} \sum_j x_j^2 + \sum_j b_j x_j \right\}. \tag{S40}$$

For $h > 0$, its solution is

$$x_j = \max \left\{ d, \frac{\sqrt{(b_j + \nu)^2 + 4ha_j} - (b_j + \nu)}{2h} \right\}, \qquad \sum_j x_j = 1, \tag{S41}$$

where the scalar multiplier $\nu$ enforces the sum constraint. The implementation uses an algebraically equivalent stable expression and a scalar root search. Zero-curvature cases use the corresponding constrained allocation update. Multiplying all subproblem coefficients by a common positive value does not change the solution.

After updating profiles, molecular weight-allocation counts are computed from the new profiles and the current $P$. The spatial quadratic bound uses Eq. (S2), curvature $h_s = 2\sum_u q_{su}$ and linear term $\nabla_{P_{\cdot s}}(\lambda_S \mathcal{L}_{\text{TV}}) - h_s P_{\cdot s}$. The implementation scales both the molecular and spatial coefficients by the number of spots before solving the same simplex subproblem. Isolated spots use the zero-spatial-curvature update. The nested profile auxiliary permits up to five inner cycles with safeguarded extrapolation; final accelerated steps and in-loop polishing are checked against the complete objective. The effective profiles determine the shared mean and signed deviations after every update, so centering is enforced algebraically rather than by a post-fit correction.

#### S3.6 Full-objective refinement and convergence

The shared–deviation fits use double-precision majorization–minimization with safeguarded SQUAREM acceleration [63]. Molecular profile and spatial weight updates retain the reconstruction, deviation and spatial terms throughout optimization. Profile updates majorize the quadratic coupling and enforce the effective-profile simplex constraints; spot updates retain the spatial penalty. Additional in-loop profile or weight polishing is accepted only when the complete objective does not increase. The group mean is recomputed from the effective profiles. Fresh fits start from the unrefined aligned three-branch consensus; the all-gene CRC warm start is specified below. Convergence checks combine scaled projected and pairwise KKT residuals with relative objective change; the criteria are $10^{-4}$ and $10^{-7}$, respectively. Meeting them establishes numerical stationarity, not a global optimum.

### S4 Benchmarking conventions, software and evaluation metrics

These definitions support Methods, Section 5.4. Locally fitted methods start from common prepared measurements, spot identifiers and a specified component count, followed by their own preprocessing. The comparisons therefore evaluate the recorded workflows, rather than equalizing feature panels, parameter counts or optimization budgets. Target fractions, source profiles and region labels are reserved for evaluation except for their stated roles in construction, upstream feature preparation, specifying $K$ or building an explicitly supplied reference. Benchmark-specific supports, splits and implementations are given with each experiment below.

#### S4.1 Component matching, composition and profile recovery

Let $T \in \mathbb{R}_+^{K \times S}$ denote reference fractions and $\widehat{P}$ the corresponding estimates on the scoring support. For tissue regions, $T$ contains one-hot indicators; for cross-assay correspondence, it is replaced by the other inferred weight matrix. Here $S$ and $K$ count scored spots and types, and $C^\star$ denotes source molecular profiles.

For vectors $x, y \in \mathbb{R}^n$, Pearson correlation is

$$\operatorname{corr}(x, y) = \frac{\sum_i (x_i - \bar{x})(y_i - \bar{y})}{\left[\sum_i (x_i - \bar{x})^2 \sum_i (y_i - \bar{y})^2\right]^{1/2}}. \tag{S42}$$

Anonymous components are matched on assignment spots $\mathcal{A}$ by

$$\widehat{\pi} = \underset{\pi \in \mathfrak{S}_K}{\arg\max} \sum_{k=1}^{K} \operatorname{corr}\left(\widehat{P}_{\pi(k),\mathcal{A}}, T_{k,\mathcal{A}}\right), \qquad \widetilde{P}_{ks} = \widehat{P}_{\widehat{\pi}(k),s}. \tag{S43}$$

All fitted components are retained. Fixed-reference predictions use the supplied identities; reference-free assignment uses the support specified for each benchmark. This evaluation matching is separate from initialization-branch alignment.

Type-averaged proportion PCC and CCC are

$$\mathrm{PCC} = \frac{1}{K} \sum_{k=1}^{K} \operatorname{corr}(\widetilde{P}_{k\cdot}, T_{k\cdot}), \tag{S44}$$

$$\mathrm{CCC} = \frac{1}{K} \sum_{k=1}^{K} \frac{2 \operatorname{cov}(\widetilde{P}_{k\cdot}, T_{k\cdot})}{\operatorname{var}(\widetilde{P}_{k\cdot}) + \operatorname{var}(T_{k\cdot}) + (\overline{\widetilde{P}}_{k\cdot} - \bar{T}_{k\cdot})^2}. \tag{S45}$$

CCC uses population moments. Spearman correlation applies Eq. (S42) to within-vector ranks. Composition errors are

$$\mathrm{RMSE} = \left[\frac{1}{SK} \sum_{s,k} (\widetilde{P}_{ks} - T_{ks})^2\right]^{1/2}, \qquad \mathrm{TVD} = \frac{1}{2S} \sum_{s,k} |\widetilde{P}_{ks} - T_{ks}|. \tag{S46}$$

For reference-based RNA, $\mathrm{MAE} = (SK)^{-1} \sum_{s,k} |\widetilde{P}_{ks} - T_{ks}|$ uses the same support as RMSE.

For probability vectors, let $D_{\mathrm{KL},2}(p \| q) = \sum_{k: p_k > 0} p_k \log_2(p_k / q_k)$ and $M_s = (\widetilde{P}_{\cdot s} + T_{\cdot s})/2$. Then

$$\begin{aligned} J_s &= \tfrac{1}{2}\left[D_{\mathrm{KL},2}(\widetilde{P}_{\cdot s} \| M_s) + D_{\mathrm{KL},2}(T_{\cdot s} \| M_s)\right], \\ \mathrm{JSD}_2 &= \frac{1}{S} \sum_s J_s. \end{aligned} \tag{S47}$$

$$\mathrm{JSdist}_2 = \frac{1}{S} \sum_s \sqrt{J_s}. \tag{S48}$$

RNA pseudo-spot and histology comparisons report JSD; ATAC reports JS distance, averaging the per-spot square roots rather than taking the square root of the mean divergence. Both use base-two logarithms and $0 \log 0 = 0$.

Expression-profile PCC uses the same component assignment and the genes fitted by all methods, $\mathcal{G}^\cap$:

$$\mathrm{PCC}_{\mathrm{profile}} = \frac{1}{K} \sum_{k=1}^{K} \operatorname{corr}\left(\widehat{C}_{\mathcal{G}^\cap, \widehat{\pi}(k)}, C^\star_{\mathcal{G}^\cap, k}\right). \tag{S49}$$

#### S4.2 Partitions, regions and cross-modal correspondence

For partitions $U, V$, let $n_{ij}$ count spots in their intersecting groups, with $a_i = \sum_j n_{ij}$ and $b_j = \sum_i n_{ij}$. Define

$$N_{\text{pair}} = \binom{S}{2}, \quad A_{\text{pair}} = \sum_{i,j} \binom{n_{ij}}{2}, \quad A_U = \sum_i \binom{a_i}{2}, \quad A_V = \sum_j \binom{b_j}{2}.$$

The adjusted Rand index is

$$\text{ARI} = \frac{A_{\text{pair}} - A_U A_V / N_{\text{pair}}}{\frac{1}{2}(A_U + A_V) - A_U A_V / N_{\text{pair}}}. \tag{S50}$$

Mutual information and marginal entropies are

$$\begin{aligned} I(U;V) &= \sum_{i,j:n_{ij}>0} \frac{n_{ij}}{S} \log\left(\frac{S n_{ij}}{a_i b_j}\right), \\ H(U) &= -\sum_i \frac{a_i}{S} \log \frac{a_i}{S}, \qquad H(V) = -\sum_j \frac{b_j}{S} \log \frac{b_j}{S}. \end{aligned} \tag{S51}$$

NMI uses arithmetic-mean entropy normalization:

$$\text{NMI} = \frac{2I(U;V)}{H(U) + H(V)}. \tag{S52}$$

The scikit-learn definitions were used, including perfect agreement for identical trivial partitions. Dominant labels come from each spot's largest component weight. Ties follow the original component order for histology and the full-data matched order for cross-assay correspondence.

Region PCC compares each component-weight vector with its matched region indicator. Region AUROC uses the corresponding one-versus-rest weights and averages equally over regions.

#### S4.3 Hotspots and tissue boundaries

For hotspot sets $A, B$ and boundary-event counts $\text{TP}, \text{FP}, \text{FN}$,

$$\text{Dice}(A, B) = \frac{2|A \cap B|}{|A| + |B|}, \qquad \text{boundary F1} = \frac{2\text{TP}}{2\text{TP} + \text{FP} + \text{FN}}. \tag{S53}$$

Independent RNA–protein correspondence uses hotspot fractions $f \in \{0.05, 0.10, 0.15, 0.20, 0.25, 0.30\}$. A nonconstant vector $x$ selects $\{s : x_s > \text{quantile}_{1-f}(x) + 10^{-12}\}$. If no spot passes the threshold, its first maximum is retained. Vectors with range at most $10^{-12}$ have empty hotspots, and two empty sets receive Dice zero. Scores average over thresholds and then equally over component–fold pairs.

Histology boundary events are changes in reference or predicted dominant labels across the fixed evaluation edges. Boundary F1 is zero if its precision–recall denominator vanishes. Boundary AUROC uses $r_{ij} = \sum_k (\sqrt{\widehat{P}_{ki}} - \sqrt{\widehat{P}_{kj}})^2$ along edge $(i, j)$. For any continuous score $r$,

$$\text{AUROC} = \Pr(r_+ > r_-) + \tfrac{1}{2} \Pr(r_+ = r_-), \tag{S54}$$

The empirical probability averages over positive–negative pairs. AUROC is undefined if either class is absent; histology does not drop an undefined region AUROC from the region mean. No usable evaluation edges gives an undefined boundary score.

#### S4.4 Undefined values and score aggregation

RNA pseudo-spot, independent cross-assay and ATAC PCC helpers return zero when the product of centered vector norms is at most $10^{-12}$; CCC helpers use the same threshold on the population-moment denominator. Histology floors these denominators at $10^{-15}$, retaining constant components with zero correlation.

Reference-free RNA scores are averaged over seeds within each data set before data-set averaging. The separate STARmap analysis in Fig. 2D calculates correlations and errors within spots; its mean per-spot RMSE differs from matrix-wide RMSE. ATAC scores use the pooled four-fold aligned matrix. Per-type RMSE summaries in Supplementary Table S23 report errors separately by type; the aggregate ATAC comparison reports matrix-wide RMSE. HER2ST sections and silver designs have equal weight in their respective summaries.

Cross-assay correspondence averages held-out component–fold scores; full-data partition scores are calculated once. All matching and averaging choices are fixed within each reported comparison.

Table S3: Software versions used for locally fitted comparison methods. “Not specified” indicates that the source code did not declare a package version.

| Method | Version | Protocol |
| --- | --- | --- |
| STdeconvolve | 1.3.2 | Section S5.2 |
| gwSPADE | 0.1.0 | Section S5.2 |
| SpatialCD | Not specified | Section S5.2 |
| SPICEMIX | Not specified | Section S5.2 |
| BayesTME | 1.0.0 | Section S5.2 |
| RETROFIT | 1.12.0 | Section S5.2 |
| RCTD | 1.2.0 (spacexr, Bioconductor) | Section S5.6 |
| cell2location | 0.1.5 | Section S5.6 |
| CARD | 1.1 | Section S5.6 |
| spatialDWLS | 1.1.2 (Giotto legacy) | Section S5.6 |
| CellPie | Not specified | Section S6.3 |
| FAST | 1.0 | Section S6.3 |
| mNSF | 0.1.5 | Section S9.5 |

#### S4.5 Software versions and settings

Table S3 lists the software versions used for the comparison analyses. Preprocessing, graph construction and fitting settings are described in the corresponding protocols. Settings for independent RNA–protein analyses are given in Section S7.2. Published reference-based ATAC scores were taken from the source benchmark (Section S8).

The RNA benchmark environment used NumPy 1.26.4, SciPy 1.13.1, pandas 2.3.3, scikit-learn 1.7.2, PyTorch 2.10.0+cu128 and R 4.5.2. STdeconvolve used topicmodels 0.2.17. The cell2location environment used Python 3.10.14, scvi-tools 1.3.3, Pyro 1.9.1, Lightning 2.6.5 and AnnData 0.11.4. mNSF used TensorFlow 2.13.1.

#### S4.6 Computational resources

Computational analyses were performed on a workstation equipped with an AMD Ryzen Threadripper PRO 7985WX 64-Core Processor with 64 physical cores / 128 threads, 503 GB of system memory, and an NVIDIA RTX PRO 6000 Blackwell Max-Q Workstation Edition GPU with 96 GB of GPU memory. GPU-accelerated analyses used NVIDIA driver 570.195.03 with CUDA 12.8 support.

### S5 RNA pseudo-spot benchmarks

Measurements $G \in \mathbb{R}_{\geq 0}^{F \times S}$, profiles $C \in \mathbb{R}_{\geq 0}^{F \times K}$ and proportions $P, T \in \mathbb{R}_{\geq 0}^{K \times S}$ follow the main-text notation. Archived files retain their native storage layouts.

#### S5.1 Reference-free design and mixture construction

The seven data sets in Table S4 were fitted by spDecon, STdeconvolve, gwSPADE, SpatialCD, SPICEMIX, BayesTME SVI and RETROFIT. All methods received the same raw counts before native preprocessing and the same component number $K$, defined by the retained source populations. Counts, coordinates, input genes and mixtures were fixed across numerical fitting seeds $\mathcal{R} = \{1, 3, 5\}$, giving 147 fits and 21 per method. Each spDecon fit included all three initialization branches, consensus and final refinement. Labels and true profiles or proportions were withheld during fitting; spatial methods additionally received coordinates and section identifiers. A common $K$ does not equalize parameter counts or computational budgets.

For source-cell counts $X_{cg}$, annotated population $z_c$ and cells $\mathcal{C}_s$ assigned to spot $s$, with $n_s = |\mathcal{C}_s|$, local aggregation used

$$G_{gs} = \sum_{c \in \mathcal{C}_s} X_{cg}, \qquad T_{ks} = \frac{1}{n_s} \sum_{c \in \mathcal{C}_s} \mathbf{1}\{z_c = k\}, \qquad \sum_{k=1}^{K} T_{ks} = 1. \tag{S55}$$

Truth is the realized cell-count fraction, conditional on the supplied annotations, rather than a sampling probability or transcript fraction. Source links are given in Data availability.

MPOA used the released STdeconvolve/SpatialCD corpus of 3,072 spots and 135 genes across 12 sections [10, 12], derived from the MERFISH measurements of Moffitt and colleagues [22]; its nine-population fractions were reconstructed from constituent cells in $100 \times 100\,\mu\mathrm{m}$ bins. Kidney was locally aggregated from the annotated MERFISH counts and centroids of 126,547 cells released by Liu and colleagues [23]: nonempty $100 \times 100\,\mu\mathrm{m}$ bins gave 2,933 spots with all 307 genes and eight labels. Coordinates were the mean positions of constituent cells.

Table S4: RNA pseudo-spot benchmark across seven data sets. Features are input genes before method-native filtering. The supplied $K$ is the number of retained annotated source populations; every method is fitted with exactly $K$ latent components.

| Data set | Spots | Features | $K$ | Construction |
|---|---|---|---|---|
| MPOA | 3,072 | 135 | 9 | Mouse MERFISH; 12 spatial sections |
| Kidney | 2,933 | 307 | 8 | Mouse MERFISH; spatial bins |
| Mammary | 900 | 1,000 | 3 | Mouse scRNA-seq; 12 cells/spot |
| Cerebellum | 1,000 | 1,000 | 11 | Mouse scRNA-seq; 20 cells/spot |
| Fetal intestine | 1,000 | 1,000 | 8 | Human 12-PCW scRNA-seq; 20 cells/spot |
| TMS lung | 1,024 | 1,000 | 10 | Mouse scRNA-seq; 20 cells/spot |
| Lymph node | 1,024 | 1,000 | 11 | Human single-cell Flex; 20 cells/spot |

Mammary mixtures used young-mouse GSE150580 cells [24], following the STdeconvolve simulation family [10]: 12 cells per spot on a $30 \times 30$ grid, with luminal–pericyte and pericyte–macrophage mixture regions. Cerebellum and fetal intestine used cell-count and label files distributed with RETROFIT [15], attributed to the Slide-seq resource [25] and intestinal-development atlas [27]. Both used $40 \times 25$ grids, 20 cells per spot and at most five candidate populations per spot. The fetal-intestine source contained 200 cells, 25 per population, at 12 post-conception weeks; these were simulated mixtures, not original Visium spots.

TMS lung used droplet-based Tabula Muris Senis counts harmonized to ten lineages [26]. Lymph node used a locally annotated human Flex matrix, `LNReactive_BC9-10`, retaining eleven groups with at least 100 pooled cells and excluding the 99-cell mast-cell group; these annotations were not Xenium labels. Alternating sorted donor IDs defined the TMS lung sampling and held-out-profile pools; alternating cell IDs within each type defined the lymph-node pools because donor metadata were unavailable. The primary profile targets were normalized mean raw expression in the sampling pools, not the saved held-out profiles, so profile PCC was not an out-of-donor validation.

For these two data sets, $U_{ks}$ was Gaussian-smoothed standard-normal noise with $\sigma = 3$ grid units and reflecting boundaries. Over $S = 32 \times 32$ spots, cell-type counts were generated by

$$
\begin{aligned}
Z_{ks} &= \frac{U_{ks} - \bar{U}_{k\cdot}}{\left[S^{-1} \sum_{u=1}^{S} (U_{ku} - \bar{U}_{k\cdot})^2\right]^{1/2}}, \\
p_{ks}^{\text{sample}} &= \frac{\exp(2Z_{ks})}{\sum_{j=1}^{K} \exp(2Z_{js})}, \\
(n_{1s}, \ldots, n_{Ks}) &\sim \text{Multinomial}\left(20, p_{\cdot s}^{\text{sample}}\right), \qquad T_{ks} = n_{ks}/20.
\end{aligned}
\tag{S56}
$$

We sampled $n_{ks}$ cells per type without replacement within a spot and summed raw counts, using mixture-generation seed 0. Cells could recur across simulated spots; neither these spots nor numerical seeds were independent biological replicates.

Input panels retained all MPOA and kidney genes. Mammary used 1,000 genes ranked by variance-to-mean dispersion after a 5–95% detection filter; cerebellum and fetal intestine used 1,000 genes ranked by variation in library-normalized log counts after a 1–99.5% filter. TMS lung and lymph node used 1,000 Seurat-flavor highly variable genes from normalized log pseudo-spot counts. Feature selection did not use recovery scores.

#### S5.2 Reference-free method settings

Method configurations were based on the corresponding publications and official GitHub implementations. Each method's native preprocessing and optimization workflow was retained, with benchmark-specific settings and implementation changes described below. All methods used the supplied component number $K$ and requested seed and returned estimates for every input spot. For MPOA, spatial graphs were constructed separately within each section, without cross-section edges; SPICEMIX treated the 12 sections as replicates sharing molecular profiles.

*spDecon.* spDecon used the core configuration described in Sections 5.1 and S1.4, with CPU initialization and CUDA float32 refinement. Final refinement from the consensus initialization incorporated coordinate-based total-variation regularization without histological information (Supplementary Methods S5.4).

*STdeconvolve.* STdeconvolve followed the `cleanCounts--restrictCorpus--fitLDA--getBetaTheta` workflow [10]. Minimum library size, gene-read count and detection count were each set to one, with `removeAbove=1`, `removeBelow=0.05`, `alpha=0.05` and at most 1,000 overdispersed genes. MPOA used the released corpus without additional filtering. Fixed-$K$ variational-EM LDA used one worker and the native iteration schedule. Outputs were extracted using `perc.filt=0.05` and `betaScale=1000` (STdeconvolve 1.3.2; topicmodels 0.2.17).

*gwSPADE.* gwSPADE 0.1.0 [11] used a generalized additive mean–variance fit ($k = 5$), a Benjamini–Hochberg threshold of 0.05, adjusted-variance bounds of $10^{-3}$–$10^{3}$, count thresholds of one and at most 1,000 genes. Initial LDA was followed by BDC-weighted LDA with 1,500 iterations, $\alpha = 1/K$ and $\beta = 0.01$, using uncompressed integer counts.

*SpatialCD.* SpatialCD [12] used a four-neighbor graph and a corpus prepared with STdeconvolve. Settings were $\nu = 10$, eight workers, 100 LDA iterations, 15 ADMM iterations and three outer passes, followed by the final fit/transform step. The hard-coded LDA seed of 42 was replaced with the requested seed; spatial updates and solver schedules were unchanged.

*SPICEMIX.* SPICEMIX [13] retained genes detected in more than 5% of spots and transformed counts as $\log(1 + 10^4 G_{gs}/\sum_g G_{gs})$, with spot totals calculated over the retained panel. Fitting used a four-nearest-neighbor graph, Louvain initialization, ten NMF warm-up iterations, 200 main iterations and an affinity penalty of $10^{-6}$, with CUDA float64 arithmetic. A file-loading compatibility fix replaced removed NumPy aliases with equivalent 64-bit types. Final non-negative latent states were normalized over components within each spot.

*BayesTME.* BayesTME [14] used the spatial SVI stage with $\rho = 0.5$, 10,000 steps, 100 posterior draws, the spatial guide and the irregular-layout five-neighbor rule, running on CPU. Proportions were obtained as posterior-mean cell probabilities, and profiles as posterior means of the product of component scale and gene-expression distribution. Bleeding correction was omitted because the cell-summed mixtures lacked measured off-tissue background.

*RETROFIT.* RETROFIT 1.12.0 [15] used raw gene-by-spot counts, 4,000 iterations, $\lambda = 0.01$ and $\kappa = 0.5$. All $K$ factors were retained, and each spot column of the native $H$ matrix was normalized over factors. Molecular profiles were obtained as $W_{g\ell}\theta_\ell + \lambda$. No reference-guided annotation, factor selection or many-to-one merging was performed.

Software versions are listed in Section S4.5. Numerical libraries were restricted to one thread per process; SpatialCD retained its eight-worker configuration.

#### S5.3 Matching, common genes and score aggregation

Each fit used one full-support Hungarian assignment based on across-spot proportion PCC, retained for all six metrics without profile rematching or post-matching renormalization. Matching and scoring used the same spots, so recovery was descriptive rather than independent annotation validation. Metric definitions and numerical conventions are given in Supplementary Methods S4.

For genes $\mathcal{G}_{dmr}$ genuinely fitted by data set $d$, method $m$ and seed $r$, every profile comparison in data set $d$ used

$$\mathcal{G}_d^{\cap} = \bigcap_{m=1}^{7} \bigcap_{r \in \mathcal{R}} \mathcal{G}_{dmr}.$$

The common panels contained 53 genes for MPOA, 97 for kidney, 306 for mammary, 374 for cerebellum, 317 for fetal intestine, 303 for TMS lung and 251 for lymph node. Genes excluded during SPICEMIX fitting were not counted as fitted genes merely because its exports zero-filled them. Profile PCC used the source-population targets described above and the same component assignment as proportion scoring.

**S5.3.1 Seed averaging and ranks** For score $a_{dmrq}$ and metric $q$, seeds were averaged within a data set before averaging data sets equally:

$$\bar{a}_{dmq} = \frac{1}{3} \sum_{r \in \mathcal{R}} a_{dmrq}, \qquad A_{mq} = \frac{1}{7} \sum_{d=1}^{7} \bar{a}_{dmq}. \tag{S57}$$

The six metrics were $\mathcal{Q} = \{\mathrm{PCC}, \mathrm{CCC}, \mathrm{RMSE}, \mathrm{TVD}, \mathrm{JSD}_2, \mathrm{PCC}_{\mathrm{profile}}\}$. With $h_q = 1$ for correlations and $h_q = -1$ for errors, competition ranks were

$$r_{dmq} = 1 + \sum_{m' \neq m} \mathbf{1}\{h_q \bar{a}_{dm'q} > h_q \bar{a}_{dmq}\}, \qquad R_m = \frac{1}{7|\mathcal{Q}|} \sum_{d=1}^{7} \sum_{q \in \mathcal{Q}} r_{dmq}, \quad |\mathcal{Q}| = 6. \tag{S58}$$

Exact ties received the minimum occupied rank; lower $R_m$ is better. The reported first-place count was

$$W_m = \sum_{d=1}^{7} \sum_{q \in \mathcal{Q}} \mathbf{1}\{r_{dmq} = 1\}. \tag{S59}$$

Thus, each of the 42 data-set–metric comparisons had equal weight, irrespective of spot, gene or population counts. Base-two JSD was computed by squaring the per-spot Jensen–Shannon distance before averaging. Population moments were used for CCC; PCC and CCC were zero when their denominators were at most $10^{-12}$, with those components retained in the mean. No inferential significance test treated numerical seeds or reused cells as biological replicates.

#### S5.4 Effect of coordinate-based spatial regularization

The reference-free spDecon results in Fig. 2A,B use coordinate-based total-variation (TV) regularization during the final joint refinement of $C$ and $P$ from the aligned three-branch consensus. We evaluated paired fits with and without TV for seven data sets and seeds 1, 3 and 5. Both settings started from the same unrefined consensus and used the same CUDA float32 optimizer, block-update order, constraints and stopping criteria. TV was added to the objective, the $P$ gradient, line search and convergence checks; the $C$ update was unchanged. The optimizer allowed at most 500 outer iterations and 100 steps per block, requiring relative objective change at most $10^{-6}$ and projected KKT residuals at most $10^{-4}$ for both factors over five consecutive checks. All 42 fits converged.

Coordinates defined a symmetric four-nearest-neighbor graph, retaining edges within 1.5 times the median nearest-neighbor spacing and using Gaussian distance weights; MPOA sections were processed separately. The penalty in Eq. (S21) used $w_{st}^{\mathrm{HE}} = w_{st}^{\mathrm{coord}}$, $\nu_{st} = 1$ and $\epsilon_{\mathrm{TV}} = 0.02$, normalized by total edge weight. The spatial coefficient was calibrated once per data set from seed 1. At $P_c = 0.9P_0 + 0.1\mathbf{1}_K\mathbf{1}_S^{\mathsf{T}}/K$ and $C = C_0$, its centered gradient norm was set to 5% of the centered molecular-gradient norm. The resulting coefficient was reused across seeds, without reference profiles, histology or truth-based tuning. Evaluation retained the same spots, component matching and common fitted-gene panels as the main benchmark.

Spatial TV improved mean RMSE in all seven data sets and proportion PCC in five, with PCC decreasing in MPOA and kidney (Table S5A). Equal-data-set mean RMSE decreased from 0.1371 to 0.1349, while PCC increased from 0.7626 to 0.7656. CCC, TVD and JSD also improved on average, whereas expression-profile PCC decreased from 0.8363 to 0.8332 (Table S5B). Thus, the coordinate-based penalty improved composition error in these data sets but did not improve every recovery metric. This comparison concerns the final refinement from consensus and does not isolate the spatial term in the histology extension.

Table S5: **Effect of coordinate-based spatial TV.** A, Mean recovery across seeds 1, 3 and 5 for paired fits from the same consensus. B, Six scores averaged first across seeds and then equally across data sets. RNA-only uses zero spatial weight; +TV is the setting in Fig. 2A,B.

**A. Recovery in each data set**

| | Proportion PCC ↑ | | RMSE ↓ | |
|---|---|---|---|---|
| Data set | RNA-only | +TV | RNA-only | +TV |
| MPOA | 0.5912 | 0.5899 | 0.1289 | 0.1269 |
| Kidney | 0.6694 | 0.6630 | 0.1790 | 0.1774 |
| Mammary | 0.9377 | 0.9383 | 0.1805 | 0.1800 |
| Cerebellum | 0.9464 | 0.9493 | 0.0815 | 0.0801 |
| Fetal intestine | 0.6924 | 0.7104 | 0.1601 | 0.1530 |
| TMS lung | 0.7917 | 0.7941 | 0.1176 | 0.1159 |
| Lymph node | 0.7093 | 0.7139 | 0.1122 | 0.1108 |

**B. Equal-data-set mean scores**

| Setting | PCC ↑ | CCC ↑ | RMSE ↓ | TVD ↓ | JSD ↓ | Profile PCC ↑ |
|---|---|---|---|---|---|---|
| RNA-only | 0.76260 | 0.69012 | 0.13711 | 0.31189 | 0.15617 | 0.83628 |
| +TV | 0.76555 | 0.69192 | 0.13487 | 0.30925 | 0.15426 | 0.83318 |

#### S5.5 Effect of structured initialization and consensus

We assessed the initialization and consensus workflow using the seven RNA pseudo-spot data sets in Table S4. This ablation used RNA-only spDecon to isolate the initialization workflow; its baseline therefore differs from the spatial-TV setting in Fig. 2A,B. A basic model started from one random pair of factors $C$ and $P$ and directly applied the same constrained KL optimizer. Each component's initial feature profile and each spot's initial component weights were sampled independently from symmetric Dirichlet distributions with all concentration parameters equal to one, then projected onto the same lower-bounded simplices. This model omitted the three structured initializations, separate branch fits, alignment and consensus. We ran it with seeds 1, 3 and 5, giving 21 additional fits, and reused the 21 original spDecon fits. Both settings used the same raw counts, $K$, spot totals, CUDA float32 arithmetic and per-fit optimization limits and stopping criteria (Supplementary Methods S1.4). All fits converged. Neither setting used spatial coordinates, histology, reference profiles or ground-truth labels during fitting. Evaluation retained the primary benchmark's component matching, common profile-gene panels and score aggregation (Supplementary Methods S5.3).

To assess whether repeated random initialization accounted for the recovery gain, we additionally evaluated best-of-three and best-of-four random-start controls for the same seven data sets and three seeds. For each data-set–seed pair, we fitted four independent Dirichlet starting pairs using the same data, constraints and per-fit optimizer settings. The three-start control used the first three candidates from this pool, and the four-start control used all four; each retained the candidate with the lowest full-feature generalized KL divergence per count, recomputed in float64 without ground-truth information. All 84 fixed-start candidates converged. The three-start control matched the number of structured branch fits, and the four-start control matched the number of KL solver calls in the full workflow (three branches plus final refinement). These controls did not match total computational effort, including structured-start construction.

Relative to the single-random-start baseline, original spDecon improved mean RMSE in all seven data sets and performed better in 41 of the 42 data-set–metric comparisons after averaging the three seeds. The exception was mammary proportion PCC, which was 0.9460 for random initialization and 0.9377 for original spDecon (Table S6A). Across equally weighted data sets, original spDecon performed better on all six recovery metrics; mean RMSE decreased from 0.1570 to 0.1371, a 12.7% reduction (Table S6B).

With three or four random starts, mean RMSE was 0.1508 and 0.1522, respectively, compared with 0.1371 for original spDecon, corresponding to RMSE reductions of 9.1% and 9.9% (Table S6B). Original spDecon had better equal-data-set means on all six recovery metrics than either multistart control and lower mean RMSE in six of the seven data sets; mammary was the exception for both. Thus, the recovery advantage of the complete initialization and consensus workflow persisted when the random baseline was given three or four starts.

Compared with the single-random-start baseline, recovery scores also varied less across numerical seeds. We calculated the sample standard deviation of each metric across the three seeds within each data set, then averaged these standard deviations across data sets. The mean standard deviation decreased from 0.0341 to 0.0018 for proportion PCC and from 0.01565 to 0.00050 for RMSE. These results support improved recovery accuracy and numerical stability from the complete initialization and consensus workflow. The comparisons evaluate the workflow as a whole and do not isolate the contributions of structured starting factors, branch searches and consensus. Numerical seeds are fitting repeats, not independent biological replicates.

Table S6: Effect of the initialization and consensus workflow on RNA pseudo-spot recovery. Original spDecon uses the complete three-initialization and consensus workflow. A, Data-set means across seeds 1, 3 and 5; Random denotes a single random factor pair followed by constrained KL optimization. B, Recovery scores averaged first across seeds and then equally across the seven data sets. Random best-of-three and best-of-four controls select the lowest-KL candidate from three and four random starts, respectively, without ground-truth information. Profile PCC measures expression-profile recovery; JSD is base-two divergence. Arrows indicate the favorable direction.

**A. Recovery in each data set**

| | Proportion PCC ↑ | | RMSE ↓ | |
|---|---|---|---|---|
| Data set | Random | Original | Random | Original |
| MPOA | 0.4962 | 0.5912 | 0.1486 | 0.1289 |
| Kidney | 0.5591 | 0.6694 | 0.2179 | 0.1790 |
| Mammary | 0.9460 | 0.9377 | 0.1864 | 0.1805 |
| Cerebellum | 0.7829 | 0.9464 | 0.1084 | 0.0815 |
| Fetal intestine | 0.5711 | 0.6924 | 0.1822 | 0.1601 |
| TMS lung | 0.6216 | 0.7917 | 0.1403 | 0.1176 |
| Lymph node | 0.7022 | 0.7093 | 0.1154 | 0.1122 |

**B. Equal-data-set mean scores**

| Setting | PCC ↑ | CCC ↑ | RMSE ↓ | TVD ↓ | JSD ↓ | Profile PCC ↑ |
|---|---|---|---|---|---|---|
| Random, single start | 0.66845 | 0.59931 | 0.15705 | 0.37156 | 0.21316 | 0.72695 |
| Random, best of 3 | 0.68692 | 0.61404 | 0.15077 | 0.35429 | 0.19629 | 0.75748 |
| Random, best of 4 | 0.68493 | 0.61020 | 0.15217 | 0.35802 | 0.19866 | 0.75370 |
| Original spDecon | 0.76260 | 0.69012 | 0.13711 | 0.31189 | 0.15617 | 0.83628 |

##### S5.6 Fixed-reference RNA workflow

The three-data-set panel in Fig. 2C comprised Xenium lymph node, fine-grained MERFISH liver and same-source STARmap. In that order, it contained 255, 253 and 189 common spots after CARD quality filtering; 4,405, 306 and 882 shared genes; 12, 12 and 15 reference types; 7, 7 and 12 scoring groups; and COSG top50 marker unions of 556, 227 and 541 genes. Lymph node used a separate Flex assay with unresolved donor relationship, and liver used Tabula Muris Senis droplet cells [23, 26]. The STARmap reference comprised all 1,523 spatial cells forming its target mixtures, without a reference–target cell split, making it an optimistic same-source control. The panel was selected retrospectively rather than independently held out; separate assays did not establish independent donors or annotations.

##### S5.6.1 Target construction and spot selection

Xenium lymph-node counts were summed over cells whose registered centroids lay in nonoverlapping circles of radius 100 H&E pixels ($27.4\,\mu$m). Eligible spots contained at least one cell and positive shared-gene counts. MERFISH liver used $100 \times 100\,\mu$m bins. For each data set, eligible identifiers were ranked by a fixed SHA256 hash of data-set and spot identifiers; the first 256 were retained and restored to original order. Selection used neither cell-type composition nor model predictions. CARD's default count filter subsequently excluded one selected lymph-node spot and three selected liver spots; these four spots were excluded from every method's evaluation. Fractions retained all assigned cells in their denominator, including labels outside the scoring groups. STARmap reused the 189-spot published benchmark [29, 30]; reconstruction of its $750 \times 750$ native-pixel bins from all 1,523 cells exactly matched the released counts and cell-type totals. Spots were aggregation units, not independent biological replicates.

##### S5.6.2 COSG markers and fixed-profile estimation

The choice of fitting genes can affect deconvolution performance, with effects differing across data sets [31]. For reference counts $X_{cg}$ on shared genes $\mathcal{G}$, let $L_c = \sum_{g \in \mathcal{G}} X_{cg}$. COSG 1.1.3 ranked $\log(1 + 10^4 X_{cg}/L_c)$ with $\mu = 1$ [56]. Up to 50 positive, finite-score markers per type were retained if detected in at least 10% of its cells and at least three cells. This top50 rule was applied across all four reference conditions after exploratory benchmarking; marker ranking used reference cells without target-composition labels. The deduplicated union $\mathcal{H}$ was not padded, and target proportions did not enter selection. Independently of ranking, cell-balanced profiles on the complete shared panel were

$$A_{gk} = \overline{L}_k \frac{1}{|\mathcal{C}_k|} \sum_{c \in \mathcal{C}_k} \frac{X_{cg}}{L_c}, \qquad \overline{L}_k = \frac{1}{|\mathcal{C}_k|} \sum_{c \in \mathcal{C}_k} L_c. \tag{S60}$$

This gives cells equal weight in profile shape while preserving type-specific mean totals; it does not estimate platform-specific gene effects. Feature rows were restricted to $\mathcal{H}$, and columns were normalized, floored at $10^{-12}$ and normalized again. The fixed-reference generalized-KL fit used raw target counts on $\mathcal{H}$, CPU float64, four threads, one uniform start $P_{ks} = 1/K$, at most 100,000 steps and weight KKT tolerance $10^{-10}$, without three-start consensus, coordinate smoothing or histology. Let $\widehat{P}$ denote the fitted signal weights and $r_k = \sum_{g \in \mathcal{H}} A_{gk}$ the total signal of type $k$'s unnormalized reference profile on the fitting panel. Cell-number fractions were calculated as

$$\widehat{P}_{ks}^{\text{cell}} = \frac{\widehat{P}_{ks}/r_k}{\sum_{j=1}^{K} \widehat{P}_{js}/r_j}. \tag{S61}$$

This calibration assumes that relative type-specific reference yields represent the target; it is not a batch-correction fit.

##### S5.6.3 Comparators and shared scoring groups

RCTD used the spacexr Bioconductor fork 1.2.0 in full mode, seed 0 and four threads, with native gene-observation and differential-expression filters. Its native weights were normalized per spot for the comparison. Exact coverage thresholds are listed in Supplementary Table S7. cell2location 0.1.5 used raw-mean reference signatures rather than negative-binomial reference regression, with `N_cells_per_location`=10, `detection_alpha`=20, 30,000 mapping epochs and 1,000 posterior samples. spatialDWLS used the authors' workflow in Giotto legacy 1.1.2 [7, 64]: totals of 6,000 and $\log_2(1 + x)$ normalization, up to 100 reference Gini markers per type, target HVG selection and PCA, a shared-nearest-neighbor graph with 10 PCs and $k = 10$, and Leiden resolution 0.4. `runDWLSDeconv` used `n_cell`=20, `cutoff`=2 and seed 1234; cell numbers were not read from truth. Its native output received no spDecon yield calibration. Same-source STARmap used 393 unique reference Gini markers and 60 target HVGs, returning all 189 spots and 15 types. For liver and both STARmap reference conditions, PCA used the official Giotto API with ten computed PCs and an iteration limit of 10,000. CARD 1.1 used its official count filtering, informative-gene selection and solver defaults; its native proportions received no additional yield calibration [8].

Frozen maps aggregated labels into the declared scoring groups. Unmapped target cells and reference types remained in the original denominators; selected groups were not renormalized. For same-source STARmap, RCTD and cell2location roundoff in per-spot totals was corrected over all 15 types before selecting the 12 scored types; spatialDWLS was unchanged. RMSE and MAE used all scored spot–group entries, whereas PCC and CCC were calculated across spots per group and then averaged across groups. PCC and CCC denominators at most $10^{-12}$ gave zero scores retained in the mean; negative roundoff within $10^{-10}$ of zero was not clipped. Unrounded scores determined minimum-tie ranks, with equal weight for each data set and each of the four metrics. Mean metric values also weighted data sets equally.

Shared groups covered only part of the lymph-node target cells, whose annotations were putative; unscored cells remained in the full-composition denominator. STARmap scored 12 shared types while preserving the full 15-type denominator. Mean-rank conclusions are restricted to the three data sets and tested configurations, without a significance claim or an isolated causal claim for COSG or reference balancing.

Table S7: RCTD coverage thresholds for the four RNA reference conditions. All fits used full mode, seed 0 and four threads. Across conditions, `pixel_count_min`=1, `UMI_max`=20,000,000 and `ref_n_cells_max`=10,000; native gene-observation and differential-expression thresholds were retained. Column headings abbreviate the corresponding `createRctd` arguments.

| Condition | UMI min | UMI min sigma | Reference UMI min | Reference cells min |
| --- | ---: | ---: | ---: | ---: |
| Xenium lymph node | 62 | 61 | 100 | 25 |
| MERFISH liver | 81 | 80 | 1 | 15 |
| STARmap, same-source reference | 100 | 198 | 1 | 9 |
| STARmap, independent Allen reference | 100 | 198 | 100 | 25 |

#### S5.7 Reference-based and reference-free deconvolution of STARmap

Figure 2D,E compared reference-free spDecon with five reference-based methods on the same 189 STARmap pseudo-spots. The reference-based methods used an independent Allen Smart-seq reference [61] and followed the method-specific workflows described in Supplementary Methods S5.6. Raw Allen counts were obtained through Spotless [32] and matched to the benchmark annotations. The condition retained 882 shared genes, 15 reference types, 12 scoring groups and a 490-gene COSG union. Fixed-reference spDecon used the same COSG top50 rule ($\mu = 1$), cell-balanced profile construction and cell-fraction conversion as in Supplementary Methods S5.6, without spatial TV. This fit used at most 3,000 steps and weight KKT tolerance $10^{-6}$.

Reference-free spDecon used all 882 target genes with $K = 15$ and seeds 0, 1 and 2. Each fit started from its unrefined three-branch consensus and jointly optimized $C$ and $P$ with coordinate-based TV. The graph, penalty and calibration followed Supplementary Methods S5.4, with $\epsilon_{\mathrm{TV}} = 0.02$ and $\lambda_S = 0.0073513153$ calibrated from seed 1 and reused across all three seeds. All three TV fits met the stopping criteria. Native proportions were evaluated without external-reference annotation, marker selection or yield calibration. For each seed, a one-to-one Hungarian assignment maximized across-spot PCC against the full 15-type truth; the same assignment served all metrics. The 12 shared types were then selected without renormalizing the full-composition denominator. All 189 spots served both matching and scoring.

All methods were evaluated on the same 189 spots and 12 shared cell types using the same scoring procedure. PCC, CCC, RMSE and MAE in Fig. 2D were calculated across types within each spot, with reference-free scores averaged across seeds within a spot before averaging spots. Figure 2D displays PCC, RMSE and MAE; all four scores are reported in Supplementary Table S12. These axes differ from the across-spot, type-macro correlations and global RMSE used for Fig. 2C. Figure 2E uses the prespecified reference-free seed 0 and the same reference-based fits, including CARD; gray retains unscored composition mass. This benchmark compares complete deconvolution workflows, with each method retaining its own feature processing and calibration. Reference-free components were matched to the ground-truth cell types for evaluation.

### S6 Histology and spatial-composition benchmark details

#### S6.1 Data, annotations and evaluation availability

The two pseudo-spot data sets used measured Xenium counts from normal human gastric sections in the iSCALE release [34]. Normal1 (BS06-9313-1) contains gastric and duodenal structures; Normal2 (AMS-47004) contains gastric mucosal and muscular layers. The 377 measured genes were retained in both. For measured ST, MOB used Replicate 11 expression, H&E and registration from the original ST release, with five anatomical-layer assignments from the MERINGUE reanalysis [1, 35]. HER2ST G2 and H1 used author-selected tissue spots, all genes with nonzero section totals, registered H&E and the published pathologist region labels [36]. Unlabeled spots remained in the fitting input but were excluded from quantitative evaluation.

#### S6.2 Cell-centroid aggregation into gastric pseudo-spots

Normal1 and Normal2 were obtained from Zenodo records 15164978 and 15164947, respectively, with H&E images and pathology annotations from the iSCALE release [34]. We constructed pseudo-spots using non-overlapping circular capture regions of diameter $55\,\mu\mathrm{m}$ on a hexagonal lattice with horizontal pitch $100\,\mu\mathrm{m}$, vertical pitch $100\sqrt{3}/2\,\mu\mathrm{m}$ and alternating-row offset $50\,\mu\mathrm{m}$. The first center was anchored at $(50, 50)\,\mu\mathrm{m}$ in Xenium coordinates. Counts from cells whose centroids fell within each capture region were summed to generate pseudo-spots. Pathology-region-associated cell fractions were calculated from the constituent cells, providing known composition targets while preserving the observed spatial organization.

For capture center $x_s$, let $\mathcal{A}_s = \{c : \|x_c - x_s\|_2 \leq 27.5\,\mu\mathrm{m}\}$ be its captured cells. Counts and evaluation fractions were calculated from precisely the same cells:

$$G_{gs} = \sum_{c \in \mathcal{A}_s} X_{gc}, \qquad T_{rs} = \frac{\sum_{c \in \mathcal{A}_s} \mathbf{1}\{a_c = r\}}{|\mathcal{A}_s|}. \tag{S62}$$

Table S8: Histology benchmark data and annotation availability. Input dimensions precede method-specific preprocessing; common support is the intersection used for the eight-method comparison.

| Data set | Tissue and assay | Input spots | Genes | $K$ | Common | Source |
| --- | --- | ---: | ---: | ---: | ---: | --- |
| Normal1 | Human normal stomach/duodenum; Xenium pseudo-spots | 9,008 | 377 | 13 | 5,861 | [34] |
| Normal2 | Human normal stomach; Xenium pseudo-spots | 9,395 | 377 | 6 | – | [34] |
| MOB | Mouse main olfactory bulb; ST | 260 | 15,928 | 5 | 260 | [1, 35] |
| HER2ST G2 | Human HER2-positive breast cancer; ST | 467 | 14,898 | 6 | 402 | [36] |
| HER2ST H1 | Human HER2-positive breast cancer; ST | 613 | 14,602 | 6 | 530 | [36] |

Normal1 has cell-linked pathology-region fractions (5,904 valid spots before the method intersection). Normal2 has an author-provided pathology screenshot but no retrieved cell-linked region annotation, and is qualitative only. HER2ST has pathological region labels; MOB has published layer assignments. Region-category counts specify $K$, whereas spot labels and target fractions are withheld from model fitting.

Cells were not moved, resampled or assigned to multiple captures. Cells outside the disks were not captured; the intervening gaps reflect the chosen array geometry. We verified gene-wise count conservation across captured cells. Capture centers were retained for fitting when they had positive RNA counts and complete usable image-feature coverage. The corresponding image footprint was obtained by transforming the physical capture circle through the section registration, rather than assuming that a circle remains circular under an arbitrary affine transform. No pathology labels or recovery scores selected the grid origin, capture scale or RNA input.

Normal1 contained 505,043 source cells, of which 138,745 contributed to 9,008 fitted pseudo-spots; Normal2 contained 369,748 source cells, of which 101,368 contributed to 9,395 pseudo-spots. Median captured cell counts were 13 and 11, respectively. For Normal1, author GeoJSON regions assigned cell centroids after registration. Nested annotations used the smallest containing region; incompatible overlaps were treated as ambiguous. Unannotated and ambiguous cells remained in the RNA counts. Primary quantitative evaluation required at least five captured cells and a unique annotation for every captured cell, yielding 5,904 valid pseudo-spots. These targets are fractions of cells associated with tissue regions, not region-area fractions or independently annotated fine cell types. Normal2's screenshot was retained for qualitative anatomical comparison; missing cell-region fractions were not replaced by zeros or inferred component labels.

Normal1 used the published image registration. For Normal2, the missing registration was recovered using the authors' published measured-RNA maps and original cell counts and checked on other genes before fitting. This registration step does not add RNA to the image embedding. The supplemental Normal2 overlay uses the registered annotation screenshot only for display. It does not treat its rasterized contours as an exact cell-level reference.

#### S6.3 Comparator preprocessing and fitting

We compared CellPie and FAST with spDecon fitted with and without histological information. Histology-informed methods received the same starting count matrix, spot coordinates and registered H&E image without annotation overlays, and constructed their own image representations. RNA-only spDecon used the same counts and coordinates. Component numbers were fixed at $K = 5$ for MOB, $K = 6$ for G2 and H1, and $K = 13$ for Normal1, corresponding to the annotated regional resolution. CellPie and FAST were fitted on all supplied spots, including those without evaluation labels. Spot-level pathology labels and regional fractions were reserved for evaluation and were not used for fitting, gene filtering or modality-weight tuning.

Six additional reference-free methods were evaluated on Normal1, MOB, G2 and H1 using the same starting count matrix and $K$ within each section, with coordinates supplied where supported and method-specific preprocessing retained. Evaluation used normalized component weights. Normal2 was analyzed only with the two spDecon configurations and was excluded from the all-method quantitative ranking.

*CellPie.* CellPie used the authors' released `intNMF` implementation and HER2 preprocessing example [16] (https://github.com/ManchesterBioinference/CellPie). RGB histograms were calculated using 100 bins per channel at patch scales of 1, 2 and 3 times the spot diameter, yielding 900 image features per spot. Preprocessing retained genes detected in at least 100 spots, applied total-count normalization and $\log(1 + x)$ transformation to expression, and min–max scaled the image features. Joint factorization retained the implementation defaults of modality weight $\alpha = 1$, random initialization, seed 123 and tolerance $10^{-4}$. The 50-epoch budget followed the official HER2 notebook. We fixed `n_topics` to the common benchmark $K$ and fitted all supplied spots.

*FAST.* FAST used the authors' released R/C++ solver [17] (https://github.com/shawnstat/FAST), retaining the package defaults $\lambda_1 = \lambda_2 = 1$, tolerance $10^{-6}$ and a 1,000-iteration limit. Rank was fixed to the common benchmark $K$, with seed 1. Expression was transformed as $\log(1 + \mathrm{CPM})$ using library totals before gene selection. Sections with more than 5,000 genes retained the top 5,000 Seurat VST features. The fitting graph combined physical coordinates with median grayscale intensity from a $5 \times 5$-pixel patch at each registered spot center. Intensity was scaled by the coordinate-to-intensity range ratio in the published distance construction. A binary graph connected each spot to its five nearest entries, including itself, and was symmetrized. Preprocessing and graph construction followed the published description; these steps were implemented locally because the repository did not provide the complete real-data pipeline.

*STdeconvolve.* STdeconvolve 1.3.2 [10] used `cleanCounts` with minimum library size, read count and detection count each set to one. The subsequent `restrictCorpus` step used `removeAbove=1`, `removeBelow=0.05`, $\alpha = 0.05$ and at most 1,000 overdispersed genes. Zero-count rows in the selected corpus were omitted. Fixed-$K$ `fitLDA` used one core, the installed VEM tolerance and a 1,000-iteration limit. Outputs were extracted using `getBetaTheta` with `perc.filt=0.05` and `betaScale=1000`. In the installed VEM implementation, requested seeds 0 and 1 mapped to the same effective random state.

*SpatialCD.* SpatialCD [12] used the STdeconvolve-prepared corpus and the directed four-neighbor incidence graph, with $\nu = 10$, three outer iterations, at most 100 LDA iterations and 15 ADMM iterations, and seed 0. For Normal1, equivalent sparse graph assembly and parallel independent-topic solves reduced memory use and runtime; equivalence was checked against the serial implementation.

*gwSPADE.* gwSPADE 0.1.0 [11] applied its native count cleaning and overdispersion screening, retaining at most 1,000 genes. LDA initialization was followed by 1,500 BDC-weighted updates with $\alpha = 1/K$, $\beta = 0.01$ and seed 0. Counts were used without token-count compression.

*BayesTME.* BayesTME [14] used its native ribosomal-gene filter and log-count standard-deviation ranking, retaining at most 1,000 genes. Fitting used the irregular-layout five-neighbor graph, $\rho = 0.5$, 10,000 spatial-SVI updates and 100 posterior samples. Reported weights were normalized posterior-mean cell probabilities. Bleeding correction was not applied.

*RETROFIT.* RETROFIT 1.12.0 [15] used all prepared input genes, with $L = K$, 4,000 updates, $\lambda = 0.01$, $\kappa = 0.5$ and seed 0. Native factors were normalized within each spot without reference-guided annotation or component merging.

*SPICEMIX.* SPICEMIX [13] retained genes detected in more than 10% of spots and transformed counts as $\log(1 + 10^4 G_{gs} / \sum_g G_{gs})$, with totals calculated over the selected panel. Fitting used the undirected union of four-neighbor edges, Louvain initialization, ten NMF warm-up iterations, 200 main iterations, an affinity penalty of $10^{-6}$, power 2 and seed 0. For Normal1, spots expressing fewer than ten genes in the selected 256-gene panel were excluded, leaving 8,831 spots for fitting with the native optimizer. The fitted solution contained only two nonzero components out of 13. Undefined PCCs for the remaining 11 all-zero components were assigned zero under the common scoring rule.

#### S6.4 Common support, matching and regional evaluation

For each quantitatively scored section, the broader eight-method benchmark defined the common support as the intersection of valid annotation spots and available predictions. The four-method comparison with CellPie and FAST retained exactly this support; missing predictions were not imputed. Normal1 contained 5,861 common pseudo-spots, whereas paired spatial and marker displays retained the 5,904 spots with valid regional fractions. MOB, G2 and H1 contained 260, 402 and 530 common spots. Each method contributed one fixed primary fit per section. Finite, nonnegative weights were normalized per spot for composition evaluation. CellPie's normalized factors were treated as regional-composition proxies and were not interpreted as calibrated cell-type fractions.

A PCC-maximizing Hungarian assignment matched components to annotation categories on the complete evaluation support (Eq. (S43)); the same assignment was retained across metrics and local windows. Matching used regional fractions for Normal1 and one-hot region labels for measured ST. For Normal2, components were aligned between the two arms by expression-profile cosine similarity, without assigning them pathology-region names. Matching and scoring on the same section provide descriptive recovery estimates, not cross-fitted or out-of-sample validation.

ARI and NMI compared argmax-component partitions with dominant annotated regions. For Fig. 3E, all four methods used the maximum entry in each spot's native component-weight vector, without column rescaling, KMeans or marker-based annotation. Per-spot normalization preserves this argmax. A fixed rank does not require every component to dominate a spot: FAST returned 13 components for Normal1, of which 12 appeared as dominant components on the evaluation support. Normal1 reference labels were the regions with the largest cell fractions; measured-ST reference labels were the published regional assignments. ARI is invariant to label permutations and did not use component-to-region matching. Region PCC and one-versus-rest AUROC in the broader benchmark were averaged equally over annotated categories. Boundary evaluation used the fixed coordinate graph restricted to the common support: boundary F1 compared the binary events $z_i \neq z_j$ and

$\widehat{z}_i \neq \widehat{z}_j$, while boundary AUROC used $\sum_k(\sqrt{P_{ki}} - \sqrt{P_{kj}})^2$ as a continuous score. The evaluation graphs contained 530, 744, 979 and 9,820 edges for MOB, G2, H1 and Normal1, respectively. These graphs were separate from method-specific fitting graphs.

##### S6.5 Composition metrics, marker displays and interpretation

Normal1 composition metrics followed Eqs. (S44)–(S47): PCC and CCC were means across all 13 regional categories, RMSE used all spot-by-category entries, and TVD and base-two JSD were means across spots. Figure 3D shows 13 region-wise PCC and CCC values for the four-method histology comparison; Fig. 3E shows whole-support ARI and boundary F1. Complete four-method composition and partition scores are given in Supplementary Table S15. The broader eight-method comparison is shown in Supplementary Fig. S3. Box plots show medians, interquartile ranges and 1.5-IQR whiskers; these regional values are not biological replicates. The paired Normal1 analysis also included 124 mixed-region spots on the 5,904-spot support: PCC increased from 0.443 to 0.528, whereas RMSE increased from 0.202 to 0.209. Histology therefore did not improve every metric in every mixture subset. Molecular signal fractions and centroid-derived cell fractions can also differ because cells contribute different total RNA counts.

Candidate markers were ranked by $C_{gk} \log_2[(C_{gk} + 10^{-8})/(\max_{l \neq k} C_{gl} + 10^{-8})]$. Eligible genes had positive scores, at least 20 counts and detection in at least 5% of fitted spots (minimum three), after excluding mitochondrial and ribosomal symbols. Marker examples were selected using component–region correspondence, observed expression and published biological support. Normal1 shows Brunner's glands, duodenal surface glands and surface epithelial glands. G2 shows cancer in situ, immune infiltrate and invasive cancer in the main figure, with an adipose-associated example in Supplementary Table S18. MOB and H1 use layer-associated or epithelial/immune examples. Normal2 shows unlabeled components with coherent molecular programs, without calculating region enrichment against missing truth. Selected markers and descriptive statistics are listed in Supplementary Table S18; additional MOB marker maps and the H1 spatial comparison are shown in Supplementary Figs. S7 and S8.

Component maps use a fixed 0–1 scale. Gene maps show observed linear counts per 10,000, normalized using all input genes and capped at each gene's 99th percentile across the displayed spots; the "$\geq$" endpoint indicates saturation. Displayed $r$ values are PCCs between $\log(1+\mathrm{CP10k})$ and the corresponding fitted component weights. Rings mark the matched annotated region where labels are available. Dot color is the within-gene rescaled regional mean of log expression and dot area is the detection fraction.

Spatial enlargements used spot-centered windows spanning seven median nearest-neighbor spacings. Eligible windows lay within the image and contained at least 20 evaluation spots, five boundary edges and five nonboundary edges. The retained window maximized RMSE reduction for Normal1 or boundary-F1 gain for measured ST, with matching fixed on the whole section. For G2, 334 windows met these criteria; the selected 40-spot window contains 56 evaluation edges, of which 13 cross annotated regions. Ties in boundary-F1 gain are resolved by retaining the window with more spots, then by center-spot identifier. All-method tables use the entire common support. Normal2 uses anatomical windows without an accuracy score. Hexagonal tiles in its display visualize the dominant component of each pseudo-spot and are not cell- or pixel-level segmentation. No extra spatial smoothing was applied. For visibility, Normal1 overview pies were enlarged 1.8-fold and gastric marker symbols 1.65-fold; zoom pies use the physical capture radius. H&E was uniformly resampled, with reduced opacity beneath expression overlays and no local contrast adjustment. MOB physical scale was inferred from the assay capture diameter.

#### S7 Independent RNA–protein decomposition

##### S7.1 Shared measurements and rank selection

The analysis used the 10x Xenium Human Kidney FFPE Protein release processed with Xenium Onboard Analysis 4.0.0. Its 465,534 retained cells from one RCC section were aggregated into fixed $200\,\mu\mathrm{m}$ bins with at least 20 cells, yielding 1,595 aligned bins, 405 RNA features and 27 proteins. RNA comprised transcript counts; proteins were nonnegative fluorescence-derived measurements. Cell annotations and reference fractions were withheld from fitting and rank selection. The component weights describe assay-specific signals rather than identically calibrated cell fractions.

Protein-only rank selection evaluated the spDecon core over $K = 2, \ldots, 12$. Seed-73082 spot permutations and seed-73083 feature permutations were assigned cyclically to three folds and fixed across ranks. These were random partitions. For each spot fold, seed-0 fitting used the other two thirds of spots and all features. Profiles were then frozen, and each feature fold was hidden in turn at test spots. Only the remaining two thirds of features determined test weights and exposure; test spots did not contribute to training or initialization.

For an observed feature set $\mathcal{O}$, define $b_k = \sum_{j \in \mathcal{O}} C_{jk}$ and $C_{jk}^{\mathcal{O}} = C_{jk}/b_k$. Conditional mixture weights $u_{ki}$ were estimated from $G_{\mathcal{O},i}/\sum_{j \in \mathcal{O}} G_{ji}$ with fixed $C^{\mathcal{O}}$, then transformed as

$$P_{ki} = \frac{u_{ki}/b_k}{\sum_l u_{li}/b_l}, \qquad \widehat{t}_i = \frac{\sum_{j \in \mathcal{O}} G_{ji}}{\sum_k P_{ki} b_k}, \qquad \widehat{G}_{\mathcal{H},i} = \widehat{t}_i (C P_{\cdot i})_{\mathcal{H}}. \tag{S63}$$

Uniform-start conditional EM checked projected stationarity and relative objective change every 50 iterations, with tolerances $10^{-5}$ and $10^{-8}$. Columns still unconverged after 10,000 iterations received SLSQP polishing of the same objective; a final maximum projected residual above $5 \times 10^{-5}$ was rejected. Hidden values were excluded from exposure estimation.

Generalized KL terms $G \log(G/\widehat{G}) - G + \widehat{G}$ were summed over all three hidden feature blocks, then divided by the measured total signal in that spot-validation fold. If $L_{Kr}$ is this normalized loss for rank $K$ and spot fold $r$, selection used $\overline{L}_K = 3^{-1} \sum_r L_{Kr}$ and $\mathrm{SE}_K = \mathrm{SD}(L_{K1}, L_{K2}, L_{K3})/\sqrt{3}$, with sample SD. The one-standard-error rule selected

$$K_{\text{selected}} = \min\{K : \overline{L}_K \leq \overline{L}_{K_*} + \mathrm{SE}_{K_*}\}, \qquad K_* \in \underset{K}{\arg\min}\, \overline{L}_K. \tag{S64}$$

The protein-only procedure selected $K = 9$, which supplied the common resolution for all seven methods in both primary analyses. The standard error served the rank-selection rule and did not represent biological uncertainty. An expression-only automatic-resolution Louvain fallback was used when the fixed-resolution search could not attain a requested rank; the factorization objective and selection rule were unchanged.

#### S7.2 Method-specific RNA and protein fitting

Every method received the same RNA matrix for its RNA fit and the same protein matrix for its protein fit. The two modalities were fitted independently. The retained feature numbers after preprocessing are shown in Table S9; all methods returned the same 1,595 bins.

Table S9: Features retained for independent RNA–protein decomposition. All methods started with 405 RNA features and 27 proteins. Counts refer to features used in the separate full-data fits.

| Method | RNA features | Protein features |
| --- | ---: | ---: |
| spDecon | 405 | 27 |
| STdeconvolve | 114 | 5 |
| gwSPADE | 138 | 8 |
| SpatialCD | 114 | 5 |
| SPICEMIX | 405 | 27 |
| BayesTME | 405 | 27 |
| RETROFIT | 405 | 27 |

*spDecon.* Each assay was decomposed separately at $K = 9$ using seed zero, all supplied features, fresh three-branch consensus initialization and joint generalized-KL plus coordinate-TV optimization. The TV weight was fixed at 0.05, with smoothing constant 0.02. Histology and pathology labels were used only for display and interpretation.

*STdeconvolve and SpatialCD.* Each used the prepared count-cleaning and overdispersed-feature corpus, leaving 114 RNA features and five proteins. STdeconvolve ran fixed-$K$ LDA with seed zero and its standard factor extraction. SpatialCD fitted that corpus with its four-neighbor graph, $\nu = 10$, three outer passes, 100 LDA and 15 ADMM iterations, and seed 42. Their five retained proteins were GranzymeB, CD4, CD20, CD138 and CD45RA.

*gwSPADE.* Its own overdispersion screen retained 138 RNA features and eight proteins, followed by LDA initialization and 1,500 BDC-weighted updates with $\alpha = 1/K$, $\beta = 0.01$ and seed zero.

*SPICEMIX.* All targeted-panel features were retained. Fitting used log-transformed library-normalized measurements, a four-neighbor graph, Louvain initialization, ten NMF initialization iterations, 200 main iterations and seed zero. The CPU implementation used $\min(50, F)$ principal components for an input with $F$ features.

*BayesTME.* All input features entered spatial SVI with a five-neighbor graph, $\rho = 0.5$, 10,000 steps, 100 posterior samples and seed 42.

*RETROFIT.* All input features entered the model with $L = K = 9$, 4,000 iterations, $\lambda = 0.01$, $\kappa = 0.5$ and seed 12.

##### S7.3 Component matching and correspondence scores

Each method contributed one full-data RNA fit and one protein fit at $K = 9$. Fitting settings and retained features are specified above. The spDecon coordinate graph joined four nearest neighbors, retained edges no longer than 1.5 times the median nearest-neighbor spacing, and used symmetric Gaussian distance weights. H&E and pathology annotations were withheld. Seeds were fixed before evaluation.

All estimated weight matrices were aligned by spot identifier and column-normalized. Let $r_x(i)$ and $r_y(i)$ be zero-based stable ordinal coordinate ranks, retaining input order for tied coordinates. The primary fold assignment was

$$f_i = [r_x(i) + 2r_y(i)] \bmod 4. \tag{S65}$$

In each fold, Hungarian assignment maximized summed RNA–protein component PCC on the other three folds, pairing each method with its own assay fit. The nine pairs were scored on the held-out fold with the assignment fixed. Only matching was held out; both assay fits used all bins. PCC and Spearman correlation were averaged equally over the 36 component–fold pairs, with average ranks for Spearman and zero correlation for constant maps. Figure 4B displays the four-fold mean for each of the nine components. CCC was calculated on the same held-out pairs and reported alongside PCC and Spearman correlation in Supplementary Table S20.

For each test-fold component map $p$ and fraction $a \in \{0.05, 0.10, 0.15, 0.20, 0.25, 0.30\}$, the hotspot was $\{i : p_i > \mathrm{quantile}_{1-a}(p) + 10^{-12}\}$. A nonconstant map with no selected spot retained its maximum; maps with range at most $10^{-12}$ had empty hotspots. Dice (Eq. (S53)) was averaged first across the six thresholds and then across the 36 component–fold pairs. Two empty hotspots scored zero. This quantile rule does not guarantee an exact hotspot size when values are tied.

A separate full-data PCC assignment fixed component order before argmax, including tie resolution. For matched component $k$, binary labels indicated whether $k$ had the largest weight at each bin; ARI compared these component-versus-rest partitions across assays. When both masks were constant, the comparison was undefined; one constant mask gave ARI zero. All nine pairs were retained in the recorded results. Figure 4B summarizes component-wise ARI, and C shows every RNA–protein mask comparison for spDecon. Overall nine-way ARI was retained as a complementary partition measure (Supplementary Table S20). Full-data PCC matching also supplied the continuous maps in Fig. 4D and Supplementary Fig. S10. Each method's displayed pair numbers refer only to that method. Full-data map scores describe assay agreement separately from the matching-held-out scores.

##### S7.4 Marker and pathology interpretation

We examined observed marker signals and the supplied pathology polygons for selected matched spDecon pairs. Marker signals were divided by the total measured signal of their own assay panel and multiplied by 10,000; the epithelial RNA signal summed *KRT8* and *KRT18*. These are measured features, not model reconstructions. Component–marker PCC used all 1,595 retained bins. Marker features were included in fitting.

The released affine registration aligned pathology outlines with molecular coordinates. We intersected the full $200\,\mu\mathrm{m}$ square footprint of each retained bin with each annotated region. For each component, the hotspot was defined by the strict top-20% quantile rule above. Regional enrichment was the hotspot area fraction overlapping a region divided by that region's fraction of the total retained-bin footprint. This calculation used area overlaps rather than assigning each bin one pathology label. The immune-infiltration and tumor regions supplied external regional evidence; their annotations did not guide model fitting or component matching. We examined three marker-supported component pairs using fitted profiles and spatial maps (Supplementary Fig. S11; Supplementary Table S21).

#### S8 Spatial ATAC data preparation and benchmark details

##### S8.1 Melanoma gold-standard construction

The melanoma input was the deconvATAC release of Slide-tags human melanoma, `russell_250_atac.h5ad` (Zenodo record 15089738; original study SCP2176) [18, 42]. Its 2,535 spatially localized nuclei were assigned once each to 360 nonempty $250\,\mu\mathrm{m}$ bins. We retained the released object, which contains six more nuclei than the 2,529 reported in the source paper. Fragment counts were summed within bins, and cell-type fractions were calculated from the constituent cell counts. The ten active types were T_CD4, T_CD8, T_reg, mDC, mono-mac, myeloid, pDC, plasma, tumor_1 and tumor_2, giving $K = 10$.

We selected 20,000 highly variable peaks with the original deconvATAC reference-group selection function and released single-cell reference. The peak identifiers matched the HVP20k panel used for fitting. All seven reference-free methods received the same integer fragment counts and $K$; reference-cell annotations informed peak selection, while reference profiles and paired RNA were withheld from fitting. Native filtering retained 360 spots for spDecon, SPICEMIX, BayesTME and RETROFIT, 357 for SpatialCD and STdeconvolve, and 353 for gwSPADE. The shared evaluation support therefore contained 353 spots. Fixed-reference spDecon returned all 360 spots, with scoring support chosen separately for Fig. 4 and the published-score comparison below.

##### S8.2 Brain and heart silver-standard construction

The brain source was a human cerebral-cortex paired reference spanning fetal development to adulthood [43], with 45,549 cells and 13 types (GSE204682/GSE204683 and CELLxGENE annotations). The heart source was the Heart Cell Atlas/Zenodo paired reference [44], with 139,835 cells and 12 types. We used the official deconvATAC simulator, retaining its sampled cell identities, types and region assignments. Reference-cell groups informed the selection of each 20,000-peak panel, as in the gold standard.

Both tissues used four designs:

| Design | Layout | Candidate types by region | Mean cells by region |
| --- | --- | --- | --- |
| 1 | One region | (3) | (5) |
| 2 | One region | (10) | (15) |
| 3 | Four stripes | (10, 5, 10, 5) | (15, 10, 15, 5) |
| 4 | Four circular regions | (3, 5, 3, 5) | (15, 10, 15, 5) |

Cell numbers followed Conway–Maxwell–Poisson sampling with `cell_number_nu=20` per region, `balance=balanced` and simulation seed 0. Requesting 1,000 spots produced a $31 \times 31$ grid with 961 spots. Candidate types per region differ from the number of distinct active types across a design. Reference fractions were calculated from sampled cell counts, not accessibility signal totals.

The supplied reference-free ranks for Brain_1–Brain_4 were $(3, 10, 12, 11)$ and for Heart_1–Heart_4 were $(3, 10, 12, 10)$, counting only types present in each target. All seven methods shared 961 evaluated spots in six designs, 954 in Heart_2 and 843 in Heart_3. Fixed-reference fitting retained all 13 brain or 12 heart reference types and returned all 961 spots per design. Thus, reference-free fitting used the supplied active-type count, whereas Fig. 4 scoring retained the complete reference-type axis for both modes.

##### S8.3 Native fitting settings

Each reference-free method contributed one fit per input. spDecon used fresh three-initialization consensus weights and profiles, followed directly by joint molecular and coordinate-TV optimization. TV calibration used $\alpha_s = 0.05$ and seed 1; final fits used seed 0, smoothing constant 0.02, CUDA float32, relative objective tolerance $10^{-6}$ and projected KKT tolerances $10^{-4}$. The symmetric four-neighbor graph used the same distance cutoff and weights described for RCC. All nine calibrated fits met the recorded convergence criteria. No H&E, paired RNA, target fractions or target cell-type assignments entered fitting or TV calibration. Dataset-specific TV weights are listed in Supplementary Table S19. SpatialCD used a four-neighbor graph, `nu_penalty=10` and `cleanCounts`/`restrictCorpus` preprocessing. STdeconvolve used `cleanCounts`/`restrictCorpus`/`fitLDA`/`getBetaTheta`, fixed $K$, `perc.filt=0.05`, `betaScale=1000` and seed 0. gwSPADE used integer counts, overdispersed-feature selection, LDA initialization and BDC-weighted LDA for 1,500 updates with $\alpha = 1/K$, $\beta = 0.01$ and seed 0.

SPICEMIX used library-size normalization and $\log(1 + x)$ preprocessing, a four-neighbor graph, Louvain initialization, ten NMF initialization iterations, 200 main iterations, affinity penalty $10^{-6}$ and seed 0. BayesTME used its SVI spatial guide on an irregular-layout five-neighbor graph, $\rho = 0.5$, 10,000 steps, 100 posterior samples and seed 42. RETROFIT used version 1.12.0, 4,000 updates, $\lambda = 0.01$, $\kappa = 0.5$ and seed 12.

##### S8.4 Fixed-reference fitting and published-score comparison

Fixed-reference spDecon used HVP20k profiles from all annotated source cells: 2,535 melanoma nuclei, 45,549 brain cells and 139,835 heart cells. These included cells contributing to the pseudo-spots, making this a same-source evaluation. For each type, we calculated its mean raw fragment counts across reference cells, normalized the profile over peaks and projected it onto the probability simplex with entrywise lower bound $10^{-12}$ to obtain $C_{\mathrm{ref}}$. All candidate types were retained, including types absent from individual silver targets. Target fractions and active target-type labels were withheld from reference-based fitting.

Each of the three initializations was aligned to $C_{\mathrm{ref}}$ by a cosine-similarity-maximizing Hungarian assignment of profile columns, with the corresponding permutation applied to proportion rows. We then optimized $P$ with $C_{\mathrm{ref}}$ fixed, averaged the three weight matrices equally, and performed a final fixed-profile refinement. Fits used seed 0, CPU float64, four threads, $P$ KKT tolerance $10^{-10}$, relative objective tolerance $10^{-12}$ and at most 500 outer iterations; all branch and final fits met the recorded convergence criteria. These tighter tolerances were specific to the fixed-reference analysis.

Signal weights were converted to cell fractions using Eq. (S61), with $r_k$ equal to the sum of type $k$'s mean raw reference counts on the actual HVP20k panel before applying the profile floor. This calibration assumes that relative type-specific accessibility yields in the reference represent those in the mixtures. Predictions retained their supplied type identities.

The separate comparison with published reference-based methods used all 360 melanoma spots and 961 spots in each silver design, totaling 8,048 spots. Comparator values for cell2location, RCTD, spatialDWLS, DestVI and Tangram in cell mode came from the authors' released ATAC highly-variable-feature scores associated with their Figure 2; these methods were not rerun locally. We report cell2location's posterior-mean and fifth-percentile readouts separately rather than averaging their scores. Silver summaries weight designs equally. Supplementary Table S24 lists all released comparators and both readouts alongside the fixed-reference spDecon results.

We followed the public deconvATAC workflow, but complete historical inputs and a separate original peak manifest were unavailable for every design, so this does not establish byte-identical inputs throughout. The comparison between spDecon modes also includes their different solver settings and cell-fraction readout procedures, rather than isolating reference information alone.

#### S8.5 Common scoring support and component assignment

Figure 4 used the shared spot supports specified above and complete reference-type axes: ten melanoma, 13 brain and 12 heart types. Reference-free weights were normalized over all fitted components before matching. Absent reference-free types were then assigned zero rows without renormalizing the remaining fractions. Constant-component-row PCC and CCC were zero and remained in the type averages. Reference-based predictions used their supplied type identities and were restricted to the same spots.

For reference-free assignment, spot $s$ belonged to fold

$$f(s) = \bigl(r_x(s) + 2r_y(s)\bigr) \bmod 4, \tag{S66}$$

where coordinate ranks were zero-based and ties were resolved stably in input order. For each fold, Eq. (S43) was solved on the other three folds, and the assignment was applied to the held-out fold. All input spots remained available during factorization. Scores were calculated once from the assembled out-of-fold predictions, rather than averaging fold-wise correlations. Spatial maps used full-data assignments for descriptive display; all eight silver designs are shown in Supplementary Figs. S13–S20.

PCC, CCC, RMSE and TVD followed Supplementary Methods S4.1; the Jensen–Shannon endpoint was mean base-two distance. Silver summaries gave each design equal weight. The complete-type, common-spot scores in Fig. 4 were distinct from the all-input-spot comparison with published reference-based scores.

#### S8.6 Cell-type-resolved melanoma diagnostics

Per-type PCC, CCC, RMSE and mean fractions were calculated on the same 353 melanoma spots from the four-fold aligned reference-free predictions. To quantify the CD4 and CD8 contribution to spDecon's total squared fraction error, we summed squared errors over those two types and divided by the sum over all ten types and all 353 spots. This yielded 52.4% in the calibrated-TV fit (Supplementary Table S23). No types were removed or rematched. Fixed-reference component scores used the same spots and supplied type identities, while the separate published-score comparison retained all 360 spots.

### S9 Colorectal cancer multi-sample analysis

#### S9.1 Colorectal cancer cohort and all-gene input

The cohort consisted of patients 3, 4, 5, 6 and 8, drawn using NumPy's default random-number generator with seed 0 from the 11 patients with standard Visium data in the source study [45]. Their liver sections were M-ST-06; M-ST-09 and M-ST-10; IX_56688, IX_56689, IX_56690, M-ST-17 and M-ST-19; M-ST-11 and M-ST-12; and M-ST-38 and M-ST-27, respectively. All liver sections from the original five-patient draw were included. Selection used organ annotations at the section level and did not select spots by pathology region.

We used Space Ranger filtered counts, retained in-tissue spots with at least 100 total UMIs, summed duplicated gene symbols and aligned the genes measured in every selected section. This produced 102,544 spots on a common measured panel of 17,366 gene symbols. The analysis retained the 17,365 genes with nonzero pooled counts, including mitochondrial and ribosomal genes. The fitting exposures were recomputed from this complete nonzero panel.

The 100,801 annotated spots covered nine Layer-3 categories. Eight were represented in every patient: hepatic lobule, macrometastatic tumor, macrometastatic stroma, micrometastatic tumor, micrometastatic stroma, necrosis, portal-tract bile ducts and portal-tract stroma. Their 99,498 spots defined the primary scoring set. The remaining category, Other, contained 1,303 spots and was present in four patients. These spots and the 1,743 unannotated spots remained in all fits. The shared categories need not occur in every section. Micrometastatic tumor and stroma comprised only 135 and 268 spots, respectively.

Clinical grouping followed the source study's supplementary timelines [45]: P3, FOLFIRI plus Avastin (bevacizumab), months 0–24, with sampling at month 25 (Fig. S2B); P4, CAPOX, months 0–3, with sampling at month 4 (Fig. S2C); P5, initial sampling at month 0 and recurrent sampling at month 6 after FOLFIRI plus bevacizumab during months 4–5 (Fig. S3A); P6, FOLFOX plus bevacizumab during months 7–10, with sampling at month 11 (Fig. S3B); and P8, initial sampling at month 0 and recurrent sampling at month 16 after FOLFIRI plus bevacizumab beginning at month 14 (Fig. S4B). Here these figure numbers refer to the source study. Seven patient–condition groups were observed. P5 had three initial and two recurrent sections; P8 had one of each. Initial denotes sampling before the regimen depicted in that timeline, not confirmed lifetime treatment-naive status. For P3, P4 and P6, $\delta^{(p,c)} = 0$ by the single-condition centering constraint. Their patient deviations describe the observed post-regimen state. No common drug-specific effect was imposed across patients.

#### S9.2 Joint optimization and the colorectal cancer fit

The hierarchical model uses the coupled updates and complete-objective safeguards in Supplementary Methods S3.5 and S3.6.

For the colorectal cancer analysis in Results, Section 2.5, the all-gene fit used the hierarchical objective in Eq. (S31) with 17,365 genes, 102,544 spots, ten components and seven patient–condition profiles. Input filtering followed Supplementary Methods S9.1. The initialization reused a converged all-gene patient-only fit: its spot weights were retained, each patient profile was copied to that patient's observed conditions, and the condition deviations initially equaled zero. This model-specific warm start differs from the fresh consensus used in the 480-gene fit. Profiles and weights were subsequently optimized jointly. The graph contained 297,924 within-section hexagonal edges, with no cross-section edges. Fitting used a $10^{-8}$ numerical floor, checks every 25 iterations and a cap of 40,000 iterations. The all-gene fit converged after 27,900 iterations, with scaled KKT residual $8.64 \times 10^{-5}$ and the relative-objective criterion satisfied.

#### S9.3 All-gene colorectal cancer component readouts

For Fig. 5A–D and Supplementary Fig. S21, readouts used the all-gene patient-and-condition fit. Figure 5E used the separate matched 480-gene fits described below. Display component numbers followed one global cosine-profile Hungarian assignment to a fixed profile matrix used solely as an ordering template. Matching used the overlapping genes and only permuted component indices; the all-gene profiles, deviations and weights were unchanged. The same permutation was applied across patients and sections. Dominant-component labels were evaluated directly against the eight shared Layer-3 pathology categories. Section-level ARI and NMI were averaged within patients and then equally across patients. The cohort and annotation counts are specified in Supplementary Methods S9.1.

Let $c_{gk} = (C_{\text{shared}})_{gk}$. Representative shared genes were ranked by

$$s_{gk} = c_{gk} \log\left(1 + \frac{c_{gk}}{\max\{\max_{j \neq k} c_{gj}, 10^{-12}\}}\right). \tag{S67}$$

The four highest-ranked genes per component were retained, resolving ties alphabetically. The shared-gene dot plot used equal circle sizes and color encoded $\log_2[(c_{gk} + 10^{-8})/(\bar{c}_{g,-k} + 10^{-8})]$, where $\bar{c}_{g,-k}$ is the mean loading in the other nine components. Tonsil bubbles instead summarize observed marker enrichment (Supplementary Methods S10.4).

For spatial marker support, the hepatic C1 panel was ALB, APOA2 and ALDOB, and the stromal C10 panel was COL1A1, COL1A2 and COL3A1. With $L_s$ denoting the total RNA count over the full nonzero common panel, the observed program signal was

$$z_{Ms} = \log\left(1 + 10^4 \frac{\sum_{g \in M} G_{gs}}{L_s}\right). \tag{S68}$$

Thus marker counts were summed before taking the logarithm. PCC between $z_M$ and the corresponding component weight was calculated over all spots in each of the 12 sections, then averaged within patients and across patients equally. For display only, each program's $z_M$ was min–max scaled to $[0, 1]$ across the complete cohort. Representative sections were selected within each patient by the largest number of spots in the relevant pathology region, without using the marker correlation. The displayed marker maps used measured RNA without spatial smoothing. For Fig. 5B, sections within each of P3, P4, P6 and P8 were ranked by decreasing all-gene ARI, and the first section per patient was displayed. Cohort-level summaries included all sections.

#### S9.4 Hallmark enrichment of shared profiles and condition contrasts

We used GSEA [46] with the frozen human `MSigDB_Hallmark_2020` gene-set file and the 50 Hallmark sets [47]. Each set was intersected with the 17,365 fitted genes; permitted set sizes were 15–500 genes. All fitted genes entered each ranking, including zero scores, with alphabetical tie-breaking and no random jitter or top-gene truncation. The primary shared-profile ranking used Eq. (S67). The sensitivity ranking used $\log_2[(c_{gk} + 10^{-8})/(\bar{c}_{g,-k} + 10^{-8})]$. Both used the classic unweighted enrichment statistic (GSEA weight zero).

The final inference used 50,000 uniformly sampled gene sets of the observed intersected size, without replacement within a set, on each fixed ranked list. Random draws used seed 20261009 combined with set size; classic null scores were reused for equal-sized sets. The running-sum enrichment score (ES) was the signed extreme deviation. For an observed positive or negative ES, its null consisted of permutation scores of the same sign. If $b$ of $B_{\pm}$ sign-matched null scores were at least as extreme, the Monte Carlo value was $p = (b + 1)/(B_{\pm} + 1)$. NES divided the observed ES by the absolute mean of this sign-matched null. A missing sign-matched null yielded $p = 1$ and an undefined NES.

Benjamini–Hochberg correction was applied to all $10 \times 50 = 500$ shared component–pathway tests separately for each ranking scheme. Highlighted associations required adjusted $q < 0.05$, the same enrichment direction and at least 100 sign-matched null scores under both schemes. Supplementary Fig. S21 displays the primary shared-profile NES, with dark outlines marking associations meeting this rule. Its 24 rows are the union of up to five eligible positive pathways per component; C8 has one eligible positive pathway. All 240 component–pathway combinations for these rows are shown, including unconfirmed associations, and the original family-wide correction is retained. Right-hand numbers give the within-component positive-pathway rank. Permutations assess gene-set enrichment within fitted profiles; they do not represent independent patients or provide a biological replication test.

For the paired-stage analysis, P5 and P8 were analyzed separately. Genes were ranked by $C_{gk}^{(p,\text{recurrent})} - C_{gk}^{(p,\text{initial})} = \delta_{gk}^{(p,\text{recurrent})} - \delta_{gk}^{(p,\text{initial})}$ and, for sensitivity, by the corresponding log profile ratio. Weighted GSEA used exponent one and the same 50,000-draw null; correction covered all $2 \times 10 \times 50 = 1,000$ patient–component–pathway tests per scheme. A reported stage association required the same NES sign, $q < 0.05$ and at least 100 same-sign null draws under both schemes, at least ten primary leading-edge genes, and at least one section in each condition with 50 or more spots having component weight at least 0.25. Figure 5D shows up to five eligible pathways per NES direction for P5 components C1, C2 and C5, ordered by primary $q$, then absolute NES and pathway name. Effect sizes are $100(\sum_{g \in H} C_{gk}^{(p,\text{recurrent})} - \sum_{g \in H} C_{gk}^{(p,\text{initial})}) / \sum_{g \in H} C_{gk}^{(p,\text{initial})}$ for pathway $H$. They quantify relative profile-mass changes, not percentages of cells or gene-wise differential-expression effects. With two conditions, centered condition deviations are opposite half-contrasts by construction. Pathway inference is exploratory and does not provide a replicated drug-response test.

#### S9.5 Matched-gene comparison with mNSF

We used the authors’ mNSF implementation and followed the DLPFC preprocessing workflow [19]. Genes detected in more than 2% of spots in at least one section were retained, and the top 500 were selected by maximum Poisson deviance across sections. To address numerical failures encountered with genes having zero or very low counts in individual sections, we additionally excluded genes with at most ten total counts in any section, retaining 480 genes without replacement or reranking. Both methods used this identical panel and all 102,544 spots, with spot exposures and size factors recalculated on the retained genes.

mNSF was trained for 500 epochs, as recommended in the official tutorial, using ten factors, a negative-binomial likelihood, inducing points at 35% of each section’s spots, an initial kernel length scale of $10^{-4}$, a learning rate of 0.01 and seed 0. Training used TensorFlow 2.13.1 with legacy Adam, and native interpretation used 100 Monte Carlo draws. spDecon was refitted with a fresh count-only three-branch consensus initialization, the original spatial graph, and the patient/condition design and coefficients in Eq. (S31).

Native mNSF factors were weighted by their total gene loadings and normalized within each spot to obtain relative component contributions. Both methods assigned each spot to its maximum-weight component without additional clustering or smoothing. ARI and NMI were calculated on 99,498 spots in eight shared pathology classes, separately by section, then averaged within patients and equally across five patients. A sensitivity analysis using section-specific stored loadings yielded mNSF ARI/NMI of 0.4986/0.4878, compared with 0.4869/0.4904 for the native output.

Quantitative summaries included all patients. For Fig. 5E, sections with positive spDecon-minus-mNSF differences in both ARI and NMI were ranked by decreasing ARI difference, and the first four were displayed. Hungarian matching based on molecular-profile cosine similarity aligned component colors for visualization only. Pathology annotations were used only after fitting for evaluation and display. All necrotic spots remained in fitting and evaluation, and observed counts were also summarized by pathology class to characterize differences in molecular signal. Full section-level scores are reported in Supplementary Table S25.

### S10 Paired RNA–protein and RNA–ATAC analyses

#### S10.1 Tonsil RNA and protein inputs

We read the official Visium CytAssist human tonsil filtered feature–barcode matrix and aligned its 4,908 tissue barcodes with the released spatial coordinates. The matrix contained 18,085 RNA genes and 41 antibody features. Four isotype controls and two all-zero antibody features were removed, leaving 35 protein measurements. RNA counts were verified against the released raw matrix. The retained protein values were the official isotype-normalized measurements; no protein values were inferred from RNA. These measurements use the normalization $\lfloor 10^4 u_{as} / (1 + \sum_{h \in \text{isotype}} u_{hs}) \rfloor$ from raw antibody UMIs $u$. These already normalized values were read directly for analysis.

RNA genes were ranked by Poisson deviance from a constant-composition model with full-RNA spot totals. Eligibility required detection in at least $\max(20, \lceil 0.01S \rceil)$ spots and excluded names beginning with MT-. The 2,000 highest-ranked eligible genes were selected with stable input-order tie-breaking. For the full-data fit, selection used all 4,908 spots. Protein was multiplied by one scalar, the selected-RNA total divided by the retained-protein total (0.013402517506115633), before concatenation. Fractional balanced values were retained. This equalized total assay signals across the section, without separately normalizing each spot’s two assay totals.

Gene–antibody matching used the released gene symbols and antibody target aliases. Ambiguous family, complex or isoform targets and non-unique correspondences were excluded from coupling while remaining in reconstruction, giving 20 one-to-one links. $K = 11$ followed the exploratory granularity of the official RNA clustering; these algorithmic clusters were not treated as cell-type truth. The graph connected immediate observed neighbors on the Visium hexagonal lattice with unit undirected edges. H&E was used only for the spatial overlay, and no tissue-region annotation was used in fitting.

#### S10.2 P22 molecular inputs and ten-class reference construction

The P22 input came from the original spatial epigenome–transcriptome study [3], using the authors' deposited `P22mousebrain_spatial_RNA_ATAC.rds`. The retained barcodes and coordinates matched all 9,215 locations. The authors' deposited ATAC assay contained 24,027 gene scores; its `data` and `counts` slots were identical in the deposited object. We used these non-negative processed scores directly. No local peak-to-gene aggregation, additional library normalization, log transformation, smoothing or imputation was applied to the final GAS values. Upstream imputation parameters were not recorded in the deposited Seurat command history, so the author scores are not assumed to be unsmoothed raw counts.

Spatial feature selection preceded reference construction. Using seed 20261008, we selected 77 of the 384 spatial blocks ($5 \times 5$ locations per block; approximately 20%), containing 1,856 spots, to exclude from feature selection. The remaining 307 blocks, containing 7,359 spots, formed the feature-selection subset. Within this subset, the initial preparation selected 2,000 genes per assay using the variance of $\log(1 + 10^4 x/\text{assay total})$. Eligible genes were detected in at least $\max(10, \lceil 0.01n \rceil)$ and at most $\lfloor 0.95n \rfloor$ spots, where $n = 7{,}359$, and excluded mitochondrial symbols and the 13 region-associated genes listed below. Both variance and detection rates were calculated only within the feature-selection subset, with ties resolved by input order. ATAC features were ranked using gene-body-plus-2-kb-upstream peak aggregates. For fitting, their values were taken from the author-provided GAS matrix, retaining the 1,947 selected genes present in that matrix and excluding 53 absent names. The reference-based analysis retained these selected panels and further removed genes with zero support across the harmonized reference classes, leaving 1,940 RNA genes and 1,937 GAS features. All 9,215 locations entered the final fits; the spots excluded from feature selection therefore did not constitute an independent test set for Fig. 6.

The RNA reference was derived from the Zeisel mouse nervous-system scRNA-seq atlas [54], whereas the ATAC reference used Snap gene-count matrices from 14 anterior-forebrain samples in the Li snATAC-seq atlas [55]. We harmonized the published reference annotations into ten broad cell classes using the native labels and cross-assay correspondences reported in the P22 study [3]. The resulting references contained 108,861 RNA cells and 115,712 ATAC nuclei. RNA-only, ATAC-only and joint fits used the same harmonized class ordering, so component indices were directly comparable across the three analyses without post-fit matching.

For each assay, reference counts were divided by each cell's full-library total and averaged within the harmonized class. Merging native groups used their actual cell counts as weights before normalization on the fitted feature panel. A floor of $10^{-12}$ was added to the selected reference entries, and each class profile was normalized to sum to one within its assay. This procedure preserves the contribution of differently sized native groups. Source labels, cell counts and class mappings were retained in the analysis records; reference construction did not use the P22 spatial marker maps.

For joint fitting, a single GAS multiplier, 0.5866522132240313, equaled the total selected RNA signal divided by the total selected GAS signal across all 9,215 locations. With assay-normalized reference profiles denoted by $B^{\mathrm{RNA}}$ and $B^{\mathrm{ATAC}}$, the fixed joint reference was

$$C_{+,\mathrm{ref}} = \frac{1}{2} \begin{bmatrix} B^{\mathrm{RNA}} \\ B^{\mathrm{ATAC}} \end{bmatrix}, \qquad \sum_g B_{gk}^{(a)} = 1. \tag{S69}$$

Thus each modality contributed half of every stacked reference column. The joint model used Eq. (S35); assay-only models used their corresponding unit-sum reference block and their own spot totals. Four-neighbor grid edges connected observed adjacent pixels, without edges across gaps. The reference Snap gene counts and spatial author GAS have different preprocessing, and the references contain external, unpaired cells. We therefore interpret the estimated weights as feature-panel signal mixtures, without calibrating them as cell fractions.

#### S10.3 Joint and assay-only optimization

Tonsil used reference-free fitting with $K = 11$. The joint objective combined Eqs. (S32)–(S34) with $\eta = 10$. Initial factors came from the aligned three-branch consensus on the stacked balanced matrix. Each assay-only control used its own fresh three-branch consensus on the corresponding modality block, with the same $K$ and graph but no profile coupling. Both profiles and weights were updated throughout all three tonsil fits.

P22 used fixed-reference fitting with $K = 10$ for the joint, RNA-only and ATAC-only models. Each fit initialized every spot to $P_{ks} = 1/10$ and optimized only $P$. Reference matrices remained fixed from initialization to convergence, and the profile-coupling coefficient was zero. All three models were fitted using the ten-class references; the displayed assay-only maps were not obtained by projecting or splitting the joint weights.

All six fits used double-precision MM/SQUAREM with safeguarded in-loop weight polishing, $\lambda_S = 0.05$ and $\epsilon = 0.02$. Profile polishing was applied only in the reference-free tonsil fits. Reconstruction was normalized by the combined signal total for joint fits and by the corresponding assay total for assay-only fits. Consequently, the same nominal TV coefficient does not imply the same effective regularization of each assay. Checks occurred every 25 cycles and required a scaled KKT residual of at most $10^{-4}$ and relative objective change of at most $10^{-7}$. The tonsil joint cap was 20,000 cycles; its assay-only controls and all P22 fits allowed 80,000. All six fits met these stopping rules. Iteration counts were 12,950, 1,825 and 1,900 for tonsil joint, RNA and protein, respectively, and 100, 100 and 150 for P22 joint, RNA and ATAC. Independent checks confirmed simplex constraints and objective monotonicity; P22 checks additionally confirmed exact preservation of the reference matrices.

For tonsil component-map comparisons, each assay-only fit was aligned to the corresponding assay block of the joint profile using cosine similarity and a one-to-one Hungarian assignment. Matching used neither tissue labels nor spatial marker agreement. It sets display order and does not ensure that every independent component has a strong counterpart. P22 maps retained the common fixed-reference component order and required no post-fit component matching; six of the ten components are displayed in Fig. 6E. Within each tonsil matched column or P22 component, the three weight maps used zero as the lower color limit and the pooled 99th percentile as the common upper limit, with the pooled maximum used for the near-zero P22 neuroblast class. Marker maps used gene- and assay-specific first-to-99th-percentile limits. Clipping affected display only; numerical summaries used the full vectors. P22 maps retained native grid pixels, with a common rotation and nearest-neighbor rendering. No additional spatial smoothing was applied.

#### S10.4 Tonsil marker enrichment and pathology-defined GC evaluation

*Observed marker enrichment.* For component $k$, the high-weight set $H_k$ contained spots at or above the 80th percentile of $P_{k\cdot}$, computed across all 4,908 spots. Each displayed component had 982 high-weight and 3,926 remaining spots, including threshold ties. For assay $a$ and marker $g$, enrichment was

$$\mathrm{FC}_{gk}^{(a)} = \frac{|H_k|^{-1} \sum_{s \in H_k} x_{gs}^{(a)}}{|H_k^c|^{-1} \sum_{s \notin H_k} x_{gs}^{(a)}}. \tag{S70}$$

Here $x_{gs}^{\mathrm{RNA}} = 10^4 G_{gs}/L_s$, with $L_s$ summed over all 18,085 measured RNA genes, and $x_{gs}^{\mathrm{protein}}$ was the official isotype-normalized abundance before the fitting scalar. Means were calculated on these linear scales, without pseudocounts or log transformation.

For Fig. 6B, we selected three shared RNA–protein marker targets per joint component from the 20 exact target pairs represented in both fitted panels. Broad PanCK was excluded from this candidate pool because it is not a gene-specific KRT5 measurement. The selected markers illustrate component-associated molecular features; targets may recur across components. A dagger marks a target with less than 1.5-fold enrichment in either assay (17 of 33 displayed pairs). Bubble color encodes signed $\log_2 \mathrm{FC}$ on a common $[-3, 3]$ scale, and area is proportional to $|\log_2 \mathrm{FC}|$. B- and T-cell interpretations used established tonsil marker biology [52].

The three component–target examples in Fig. 6C were C1–*TMEM173*/STING, C7–*CD3E* and C10–*PAX5*. RNA and protein maps displayed $\log(1 + x_{gs}^{(a)})$, with no extra protein library normalization. Their reported fold enrichments used Eq. (S70), before the display transformation.

*GC annotation provenance and spatial alignment.* Pathologist-defined GC labels came from the DGAT authors’ released `Tonsil_AddOns_ADT.h5ad`, field `obs/pathology`, for their Tonsil_2 sample [53]. This is the same 10x CytAssist human tonsil AddOns section used here. All 4,908 barcodes, array positions and full-resolution spot coordinates matched the official 10x files exactly. The source antibody matrix also matched the released measurements after harmonizing feature-name suffixes. We assigned each spot its released barcode-associated label: 391 GC, 4,515 Other and two missing. Missing labels were retained as missing, and those spots were excluded only from annotation-based summaries. GC labels were not used to fit the model, select its parameters or choose the component correspondence.

H&E alignment reused the released Space Ranger registration. The fields `pxl_col_in_fullres` and `pxl_row_in_fullres` defined $x$ and $y$, respectively. Both coordinates were multiplied by `tissue_hires_scalef` for overlay on the released high-resolution image. No new tissue-to-tissue registration or polygon-to-spot assignment was performed. For boundary display, a least-squares affine map from the Visium hexagonal lattice to the image coordinates positioned a hexagonal neighborhood around each spot; the maximum spot-center residual was below 0.05 high-resolution image pixels. Exposed neighborhood edges of GC-labeled spots defined the outlines, which were identical across the H&E, component and protein maps. These outlines reconstruct the released spot annotations, rather than original manually drawn histology polygons. No contour smoothing or hole filling was applied.

*GC evaluation.* We evaluated joint C10 and its RNA-only and protein-only counterparts using the profile-based Hungarian matches determined before the GC labels were obtained. The matched protein-only component is displayed as C8 in Fig. 6. On the 4,906 labeled spots, we calculated mean weights in GC and Other regions, their ratio, AUROC and average precision (AP), with GC as the positive class. AP was calculated as the sum of precision weighted by successive increments in recall. Dice compared the annotated GCs with spots at or above each component’s 80th weight percentile, determined across all 4,908 spots before excluding the two unlabeled spots from scoring. These thresholded masks were used only for Dice; AUROC, AP and regional means used continuous weights. Box plots show medians, interquartile ranges and the full observed range.

Spatial coherence was summarized separately by Moran’s $I$ on all 4,908 spots using the same binary undirected Visium-neighbor graph for all three fits, without row standardization:

$$I = \frac{S}{|E|} \frac{\sum_{(s,u) \in E} (P_{ks} - \bar{P}_k)(P_{ku} - \bar{P}_k)}{\sum_s (P_{ks} - \bar{P}_k)^2}, \tag{S71}$$

where each undirected edge occurs once and $\bar{P}_k = S^{-1} \sum_s P_{ks}$. The GC evaluation and spatial-coherence summaries are reported in Supplementary Table S26.

The five protein targets in Fig. 6D—CD19, CXCR5, MS4A1/CD20, PAX5 and PDCD1/PD-1—followed the DGAT spatial comparison. Their GC-to-Other ratios used mean linear isotype-normalized abundance in the same annotated groups; maps displayed $\log(1 + x^{\text{protein}})$ with the GC outlines. No region-enrichment $p$ values were calculated.

#### S10.5 P22 component-associated RNA and ATAC spatial distributions

The initial panel preparation excluded 13 region-associated genes selected using the original study's regional interpretation [3]: Pde10a and Adcy5 (striatal); Sox10, Mbp and Tspan2 (corpus callosum); Mef2c, Neurod6, Nrn1 and Cux2 (cortical); and Dlx1, Pax6, Notch1 and Sox2 (ventricular/progenitor-associated). These genes remained excluded from both the spatial fitting matrices and the corresponding reference feature panels.

RNA maps used $\log(1 + 10^4 G_{gs}/L_s)$ with the full RNA library total. ATAC maps used the author GAS before the global fitting scalar, without additional normalization, log transformation or smoothing. Figure 6F displays C6 with *Mbp*, C1 with *Mef2c*, C3 with *Pde10a*, and C5 with *Dlx1*. These pairs were selected to compare component-associated spatial patterns with the RNA and ATAC distributions of each gene. For C5–*Dlx1*, the correspondence was more apparent in GAS than in RNA. Component IDs retain the same harmonized reference ordering across the joint, RNA-only and ATAC-only fits.

Author GAS processing may already incorporate upstream smoothing or imputation; its deposited command history did not establish those settings. We therefore distinguish the absence of added local smoothing from any claim about the raw spatial resolution or independence of the author scores.

### Supplementary tables and figures

Table S10: **Reference-free recovery across seven pseudo-spot data sets.** spDecon includes coordinate-based spatial TV. Values are means ± sample standard deviations across numerical seeds 1, 3 and 5. Best means within each data set and metric are bold; arrows indicate the favorable direction.

| Method | PCC ↑ | CCC ↑ | RMSE ↓ | TVD ↓ | JSD ↓ | Profile PCC ↑ |
|---|---|---|---|---|---|---|
| **MPOA (3,072 spots; 9 cell types)** | | | | | | |
| spDecon | **0.5899** ± 0.0032 | **0.5448** ± 0.0027 | **0.1269** ± 0.0002 | **0.3342** ± 0.0011 | **0.1975** ± 0.0008 | 0.7048 ± 0.0056 |
| BayesTME | 0.4959 ± 0.0553 | 0.4236 ± 0.0607 | 0.1515 ± 0.0083 | 0.4322 ± 0.0244 | 0.2727 ± 0.0187 | 0.5899 ± 0.0460 |
| RETROFIT | 0.5112 ± 0.0516 | 0.4436 ± 0.0522 | 0.1531 ± 0.0131 | 0.4299 ± 0.0460 | 0.2733 ± 0.0417 | 0.5897 ± 0.0218 |
| SPICEMIX | 0.4162 ± 0.0004 | 0.2464 ± 0.0006 | 0.2068 ± 0.0005 | 0.5216 ± 0.0010 | 0.3666 ± 0.0010 | 0.5303 ± 0.0003 |
| SpatialCD | 0.5206 ± 0.0649 | 0.4468 ± 0.0726 | 0.1566 ± 0.0104 | 0.4285 ± 0.0486 | 0.2740 ± 0.0456 | 0.6959 ± 0.0812 |
| gwSPADE | 0.5856 ± 0.0533 | 0.4911 ± 0.0506 | 0.1471 ± 0.0063 | 0.3945 ± 0.0137 | 0.2337 ± 0.0152 | **0.7920** ± 0.0687 |
| STdeconvolve | 0.5189 ± 0.0157 | 0.4651 ± 0.0379 | 0.1549 ± 0.0122 | 0.4201 ± 0.0339 | 0.2890 ± 0.0239 | 0.6052 ± 0.0542 |
| **Kidney (2,933 spots; 8 cell types)** | | | | | | |
| spDecon | **0.6630** ± 0.0053 | **0.5409** ± 0.0061 | **0.1774** ± 0.0025 | **0.4186** ± 0.0048 | **0.2554** ± 0.0071 | **0.7470** ± 0.0112 |
| BayesTME | 0.5192 ± 0.0243 | 0.3884 ± 0.0521 | 0.1886 ± 0.0312 | 0.4719 ± 0.0656 | 0.3083 ± 0.0523 | 0.6456 ± 0.0887 |
| RETROFIT | 0.5077 ± 0.0505 | 0.3653 ± 0.0369 | 0.2008 ± 0.0143 | 0.5025 ± 0.0187 | 0.3384 ± 0.0152 | 0.6331 ± 0.1030 |
| SPICEMIX | 0.4017 ± 0.0245 | 0.3064 ± 0.0209 | 0.2283 ± 0.0108 | 0.5444 ± 0.0371 | 0.3618 ± 0.0478 | 0.4939 ± 0.0140 |
| SpatialCD | 0.5294 ± 0.0247 | 0.4267 ± 0.0288 | 0.2141 ± 0.0373 | 0.4923 ± 0.0812 | 0.3180 ± 0.0633 | 0.6727 ± 0.0125 |
| gwSPADE | 0.5060 ± 0.0577 | 0.4366 ± 0.0872 | 0.2290 ± 0.0398 | 0.5131 ± 0.0964 | 0.3421 ± 0.0906 | 0.5991 ± 0.1103 |
| STdeconvolve | 0.5001 ± 0.1095 | 0.4013 ± 0.1197 | 0.2222 ± 0.0299 | 0.4902 ± 0.0818 | 0.3415 ± 0.0790 | 0.5882 ± 0.0458 |
| **Mammary gland (900 spots; 3 cell types)** | | | | | | |
| spDecon | 0.9383 ± 0.0003 | 0.8316 ± 0.0003 | 0.1800 ± 0.0003 | 0.1927 ± 0.0004 | 0.0527 ± 0.0002 | **0.9966** ± 0.0000 |
| BayesTME | 0.9583 ± 0.0010 | 0.8471 ± 0.0049 | 0.1688 ± 0.0039 | 0.1960 ± 0.0062 | 0.0523 ± 0.0034 | 0.9896 ± 0.0039 |
| RETROFIT | **0.9690** ± 0.0007 | **0.9055** ± 0.0102 | 0.1290 ± 0.0045 | 0.1434 ± 0.0113 | 0.0370 ± 0.0037 | 0.9950 ± 0.0020 |
| SPICEMIX | 0.9559 ± 0.0000 | 0.8960 ± 0.0000 | **0.1208** ± 0.0000 | **0.1321** ± 0.0000 | **0.0350** ± 0.0000 | 0.7789 ± 0.0000 |
| SpatialCD | 0.6402 ± 0.1504 | 0.4890 ± 0.0721 | 0.3763 ± 0.0509 | 0.4205 ± 0.0624 | 0.2470 ± 0.0842 | 0.7782 ± 0.1747 |
| gwSPADE | 0.5372 ± 0.0213 | 0.4431 ± 0.0136 | 0.3919 ± 0.0388 | 0.4267 ± 0.0586 | 0.2654 ± 0.0661 | 0.6757 ± 0.0114 |
| STdeconvolve | 0.5713 ± 0.0278 | 0.4471 ± 0.0367 | 0.4160 ± 0.0380 | 0.4586 ± 0.0545 | 0.3045 ± 0.0608 | 0.6498 ± 0.0173 |
| **Cerebellum (1,000 spots; 11 cell types)** | | | | | | |
| spDecon | **0.9493** ± 0.0022 | **0.8618** ± 0.0028 | **0.0801** ± 0.0009 | **0.2146** ± 0.0035 | **0.0704** ± 0.0015 | **0.9938** ± 0.0009 |
| BayesTME | 0.7872 ± 0.0431 | 0.6938 ± 0.0942 | 0.1127 ± 0.0184 | 0.3141 ± 0.0625 | 0.1571 ± 0.0394 | 0.7761 ± 0.0880 |
| RETROFIT | 0.7953 ± 0.0720 | 0.7566 ± 0.0835 | 0.1081 ± 0.0179 | 0.2695 ± 0.0526 | 0.1457 ± 0.0432 | 0.8356 ± 0.0960 |
| SPICEMIX | 0.8097 ± 0.0014 | 0.7152 ± 0.0011 | 0.1067 ± 0.0012 | 0.2956 ± 0.0064 | 0.1406 ± 0.0046 | 0.6741 ± 0.0066 |
| SpatialCD | 0.8033 ± 0.1466 | 0.7064 ± 0.1251 | 0.1314 ± 0.0268 | 0.3413 ± 0.0670 | 0.1635 ± 0.0768 | 0.8593 ± 0.1452 |
| gwSPADE | 0.8176 ± 0.0123 | 0.7154 ± 0.0160 | 0.1288 ± 0.0046 | 0.3227 ± 0.0126 | 0.1494 ± 0.0063 | 0.8880 ± 0.0115 |
| STdeconvolve | 0.7726 ± 0.0519 | 0.6813 ± 0.0776 | 0.1357 ± 0.0204 | 0.3548 ± 0.0454 | 0.1919 ± 0.0400 | 0.8132 ± 0.0554 |

PCC and CCC are averaged over cell types across spots; RMSE uses all spot–type entries. TVD and base-two JSD are averaged over spots. Profile PCC compares expression profiles on the common fitted-gene panel. Components are matched to truth only for evaluation. Standard deviations describe numerical variation across fits; values are rounded to four decimal places.

Table S10: **Reference-free recovery across seven pseudo-spot data sets (continued).** spDecon includes coordinate-based spatial TV. Values are means ± sample standard deviations across numerical seeds 1, 3 and 5. Best means within each data set and metric are bold; arrows indicate the favorable direction.

| Method | PCC ↑ | CCC ↑ | RMSE ↓ | TVD ↓ | JSD ↓ | Profile PCC ↑ |
|---|---|---|---|---|---|---|
| **Fetal intestine (1,000 spots; 8 cell types)** | | | | | | |
| spDecon | **0.7104** ± 0.0003 | **0.6664** ± 0.0001 | **0.1530** ± 0.0000 | **0.3424** ± 0.0003 | **0.1731** ± 0.0002 | **0.7942** ± 0.0003 |
| BayesTME | 0.6275 ± 0.0288 | 0.5868 ± 0.0260 | 0.1668 ± 0.0040 | 0.3618 ± 0.0110 | 0.2006 ± 0.0091 | 0.7171 ± 0.0113 |
| RETROFIT | 0.5074 ± 0.0834 | 0.4478 ± 0.0990 | 0.2141 ± 0.0369 | 0.4704 ± 0.0793 | 0.3103 ± 0.0703 | 0.5270 ± 0.1493 |
| SPICEMIX | 0.5984 ± 0.0001 | 0.5241 ± 0.0000 | 0.1690 ± 0.0000 | 0.3820 ± 0.0000 | 0.2104 ± 0.0000 | 0.5118 ± 0.0001 |
| SpatialCD | 0.5324 ± 0.0354 | 0.4726 ± 0.0469 | 0.2083 ± 0.0075 | 0.4657 ± 0.0213 | 0.2940 ± 0.0189 | 0.6701 ± 0.0562 |
| gwSPADE | 0.4993 ± 0.0166 | 0.4366 ± 0.0080 | 0.2247 ± 0.0090 | 0.4932 ± 0.0173 | 0.3229 ± 0.0226 | 0.7214 ± 0.0130 |
| STdeconvolve | 0.4735 ± 0.0242 | 0.4238 ± 0.0213 | 0.2288 ± 0.0067 | 0.5070 ± 0.0151 | 0.3436 ± 0.0213 | 0.6461 ± 0.1203 |
| **TMS lung (1,024 spots; 10 cell types)** | | | | | | |
| spDecon | 0.7941 ± 0.0016 | **0.7165** ± 0.0008 | 0.1159 ± 0.0001 | 0.3283 ± 0.0002 | 0.1514 ± 0.0005 | **0.7848** ± 0.0024 |
| BayesTME | 0.6685 ± 0.0112 | 0.6354 ± 0.0005 | 0.1339 ± 0.0016 | 0.3505 ± 0.0045 | 0.1975 ± 0.0062 | 0.6839 ± 0.0413 |
| RETROFIT | 0.5161 ± 0.0626 | 0.4917 ± 0.0729 | 0.1625 ± 0.0168 | 0.4419 ± 0.0497 | 0.2850 ± 0.0426 | 0.5635 ± 0.0477 |
| SPICEMIX | **0.8063** ± 0.0000 | 0.7058 ± 0.0000 | **0.1102** ± 0.0000 | **0.3121** ± 0.0000 | **0.1496** ± 0.0000 | 0.6738 ± 0.0000 |
| SpatialCD | 0.5723 ± 0.0150 | 0.5212 ± 0.0283 | 0.1634 ± 0.0048 | 0.4322 ± 0.0193 | 0.2659 ± 0.0200 | 0.6349 ± 0.0381 |
| gwSPADE | 0.5238 ± 0.1015 | 0.4730 ± 0.1014 | 0.1739 ± 0.0163 | 0.4626 ± 0.0560 | 0.2967 ± 0.0593 | 0.5910 ± 0.1308 |
| STdeconvolve | 0.5335 ± 0.0535 | 0.4819 ± 0.0567 | 0.1777 ± 0.0106 | 0.4621 ± 0.0264 | 0.3072 ± 0.0293 | 0.6199 ± 0.0655 |
| **Lymph node (1,024 spots; 11 cell types)** | | | | | | |
| spDecon | 0.7139 ± 0.0014 | 0.6815 ± 0.0011 | 0.1108 ± 0.0003 | 0.3341 ± 0.0008 | 0.1792 ± 0.0009 | 0.8110 ± 0.0007 |
| BayesTME | 0.7026 ± 0.0439 | 0.6821 ± 0.0467 | 0.1090 ± 0.0066 | 0.3286 ± 0.0268 | 0.1807 ± 0.0227 | 0.7518 ± 0.0665 |
| RETROFIT | 0.7712 ± 0.0434 | **0.7523** ± 0.0436 | **0.0991** ± 0.0098 | **0.2857** ± 0.0159 | **0.1517** ± 0.0178 | **0.8205** ± 0.0223 |
| SPICEMIX | **0.7765** ± 0.0000 | 0.6417 ± 0.0003 | 0.1107 ± 0.0000 | 0.3621 ± 0.0001 | 0.1842 ± 0.0001 | 0.7396 ± 0.0001 |
| SpatialCD | 0.6324 ± 0.0079 | 0.5825 ± 0.0096 | 0.1344 ± 0.0068 | 0.4126 ± 0.0158 | 0.2498 ± 0.0104 | 0.7285 ± 0.0119 |
| gwSPADE | 0.5791 ± 0.0572 | 0.5445 ± 0.0563 | 0.1425 ± 0.0095 | 0.4306 ± 0.0335 | 0.2772 ± 0.0360 | 0.6863 ± 0.0609 |
| STdeconvolve | 0.5506 ± 0.0674 | 0.5120 ± 0.0669 | 0.1529 ± 0.0136 | 0.4547 ± 0.0435 | 0.3130 ± 0.0488 | 0.6756 ± 0.0864 |

PCC and CCC are averaged over cell types across spots; RMSE uses all spot–type entries. TVD and base-two JSD are averaged over spots. Profile PCC compares expression profiles on the common fitted-gene panel. Components are matched to truth only for evaluation. Standard deviations describe numerical variation across fits; values are rounded to four decimal places.

Table S11: **Reference-based composition recovery in three pseudo-spot data sets.** Each value represents one fit on the common spots retained by all five methods. spDecon uses COSG top50 markers without spatial TV. Best values within each data set and metric are bold.

| Method | PCC ↑ | CCC ↑ | RMSE ↓ | MAE ↓ |
|---|---|---|---|---|
| **Xenium lymph node (255 spots; 7 groups)** | | | | |
| spDecon | 0.8160 | 0.7240 | **0.0674** | **0.0422** |
| cell2location | 0.8063 | **0.7501** | 0.0683 | 0.0428 |
| RCTD | 0.8201 | 0.7451 | 0.0787 | 0.0487 |
| CARD | **0.8306** | 0.7343 | 0.0683 | 0.0440 |
| spatialDWLS | 0.7817 | 0.6945 | 0.0953 | 0.0558 |
| **MERFISH liver (fine-grained labels) (253 spots; 7 groups)** | | | | |
| spDecon | 0.5415 | 0.3354 | **0.1001** | 0.0605 |
| cell2location | **0.6502** | 0.3890 | 0.1702 | 0.1091 |
| RCTD | 0.5869 | 0.4528 | 0.1216 | 0.0740 |
| CARD | 0.5995 | 0.2988 | 0.1163 | 0.0766 |
| spatialDWLS | 0.5211 | **0.4828** | 0.1142 | **0.0596** |
| **STARmap (same-source reference) (189 spots; 12 groups)** | | | | |
| spDecon | 0.8851 | 0.8744 | 0.0719 | **0.0310** |
| cell2location | 0.8877 | **0.8799** | **0.0661** | 0.0322 |
| RCTD | **0.8948** | 0.8704 | 0.0727 | 0.0333 |
| CARD | 0.8115 | 0.7930 | 0.0930 | 0.0448 |
| spatialDWLS | 0.8302 | 0.8026 | 0.0930 | 0.0390 |

PCC and CCC are averaged over scored cell-type groups across spots; RMSE and MAE use all scored spot–group entries. CARD quality filtering excludes one lymph-node spot and three liver spots for every method, leaving 697 common spots. The full-composition denominator is retained without renormalizing scored groups. STARmap reference profiles and target mixtures use the same source cells. The same COSG top50 rule was used for all reference-based spDecon RNA comparisons.

Table S12: **STARmap recovery with an independent Allen reference.** Reference-free spDecon with spatial TV is compared with five reference-based methods on 189 pseudo-spots and 12 shared cell types. Fixed-reference spDecon uses COSG top50 markers without spatial TV. Best values are bold.

| Method | PCC ↑ | CCC ↑ | RMSE ↓ | MAE ↓ |
|---|---|---|---|---|
| spDecon (reference-free) | **0.7185** | **0.6257** | **0.1137** | **0.0641** |
| spDecon (reference-based) | 0.6513 | 0.5013 | 0.1324 | 0.0857 |
| RCTD | 0.6559 | 0.4261 | 0.1382 | 0.0863 |
| spatialDWLS | 0.5185 | 0.4856 | 0.1428 | 0.0810 |
| cell2location | 0.5491 | 0.3181 | 0.1498 | 0.0930 |
| CARD | 0.3290 | 0.3194 | 0.1679 | 0.0970 |

Values are mean per-spot scores across the 12 shared types. Reference-free scores are averaged within each spot over seeds 0, 1 and 2 before averaging spots; reference-based methods use one fit each. The full 15-type denominator is retained without renormalizing the shared types. These aggregation axes differ from those in Supplementary Table S11.

Table S13: **Aggregate composition-recovery scores and method ranks.** Data sets receive equal weight. Reference-free means use three seeds per data set; reference-based means use one fit per data set. Best values are bold.

**A. Reference-free recovery across seven data sets**

| Method | PCC ↑ | CCC ↑ | RMSE ↓ | TVD ↓ | JSD ↓ | Profile PCC ↑ | Mean rank ↓ |
| --- | --- | --- | --- | --- | --- | --- | --- |
| spDecon | **0.7656** | **0.6919** | **0.1349** | **0.3093** | **0.1543** | **0.8332** | **1.7143** |
| BayesTME | 0.6799 | 0.6082 | 0.1473 | 0.3507 | 0.1956 | 0.7363 | 3.3571 |
| RETROFIT | 0.6540 | 0.5947 | 0.1524 | 0.3633 | 0.2202 | 0.7092 | 3.6905 |
| SPICEMIX | 0.6807 | 0.5765 | 0.1504 | 0.3643 | 0.2069 | 0.6289 | 3.9762 |
| SpatialCD | 0.6044 | 0.5207 | 0.1978 | 0.4276 | 0.2589 | 0.7199 | 4.3333 |
| gwSPADE | 0.5784 | 0.5057 | 0.2054 | 0.4348 | 0.2696 | 0.7076 | 4.9286 |
| STdeconvolve | 0.5601 | 0.4875 | 0.2126 | 0.4496 | 0.2986 | 0.6569 | 6.0000 |

**B. Reference-based recovery across three data sets**

| Method | PCC ↑ | CCC ↑ | RMSE ↓ | MAE ↓ | Mean rank ↓ |
| --- | --- | --- | --- | --- | --- |
| spDecon | 0.7475 | 0.6446 | **0.0798** | **0.0446** | **2.3333** |
| cell2location | **0.7814** | 0.6730 | 0.1015 | 0.0614 | 2.4167 |
| RCTD | 0.7673 | **0.6894** | 0.0910 | 0.0520 | 2.8333 |
| CARD | 0.7472 | 0.6087 | 0.0925 | 0.0552 | 3.5833 |
| spatialDWLS | 0.7110 | 0.6600 | 0.1009 | 0.0515 | 3.8333 |

Mean ranks average within-data-set ranks over six metrics in A and four metrics in B; exact ties receive the minimum rank. spDecon ranks first in 26 of 42 reference-free data-set–metric comparisons. Reference-free spDecon uses spatial TV; reference-based spDecon uses fixed COSG top50 profiles without TV. These are descriptive benchmark summaries.

Table S14: **Recovery in the displayed cerebellum fits.** All methods use seed 1, 1,000 pseudo-spots and 11 types; spDecon includes spatial TV. Values correspond to Fig. 2B and Supplementary Figs. S1 and S2.

| Method | RMSE | Mean type PCC | Minimum type PCC | Maximum type PCC |
|---|---:|---:|---:|---:|
| spDecon | 0.0794 | 0.9498 | 0.8880 | 0.9859 |
| BayesTME | 0.1072 | 0.8026 | 0.1791 | 0.9893 |
| RETROFIT | 0.1274 | 0.7125 | -0.1557 | 0.9829 |
| SPICEMIX | 0.1074 | 0.8088 | -0.2464 | 0.9700 |
| SpatialCD | 0.1607 | 0.6406 | -0.2113 | 0.9753 |
| gwSPADE | 0.1301 | 0.8313 | 0.1926 | 0.9755 |
| STdeconvolve | 0.1353 | 0.7997 | -0.1909 | 0.9746 |

Type PCCs are the diagonal correlations between matched true and estimated proportions across spots. Components are matched only for evaluation. Single-seed values differ from the three-seed means in Supplementary Table S10.

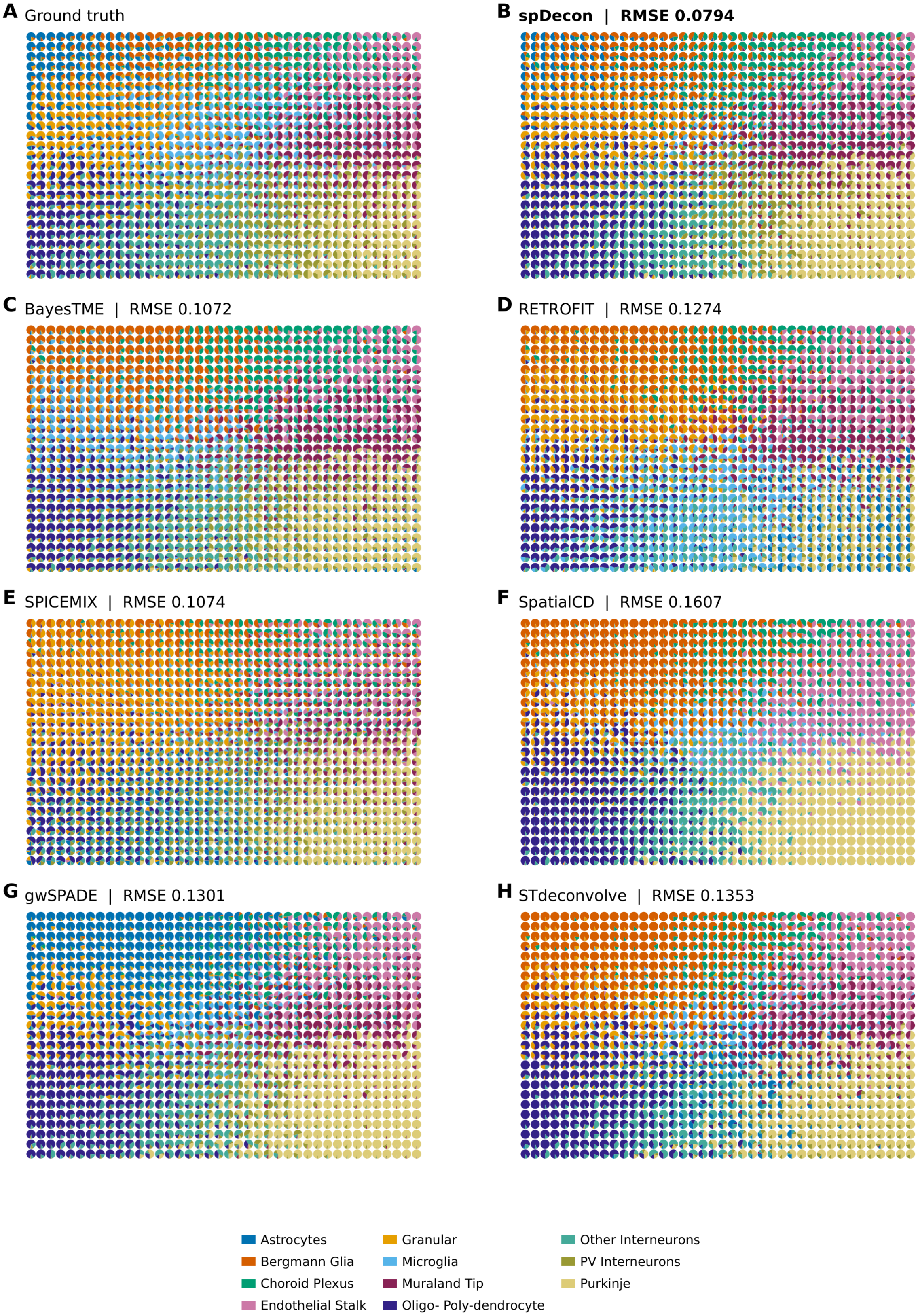



Fig. S1: **Cerebellum composition recovery. A,** Ground truth. **B–H,** spDecon, BayesTME, RETROFIT, SPICEMIX, SpatialCD, gwSPADE and STdeconvolve, respectively. All methods use seed 1, 1,000 pseudo-spots and 11 cell types; spDecon includes spatial TV. Colors identify cell types after evaluation-only matching; titles report RMSE.

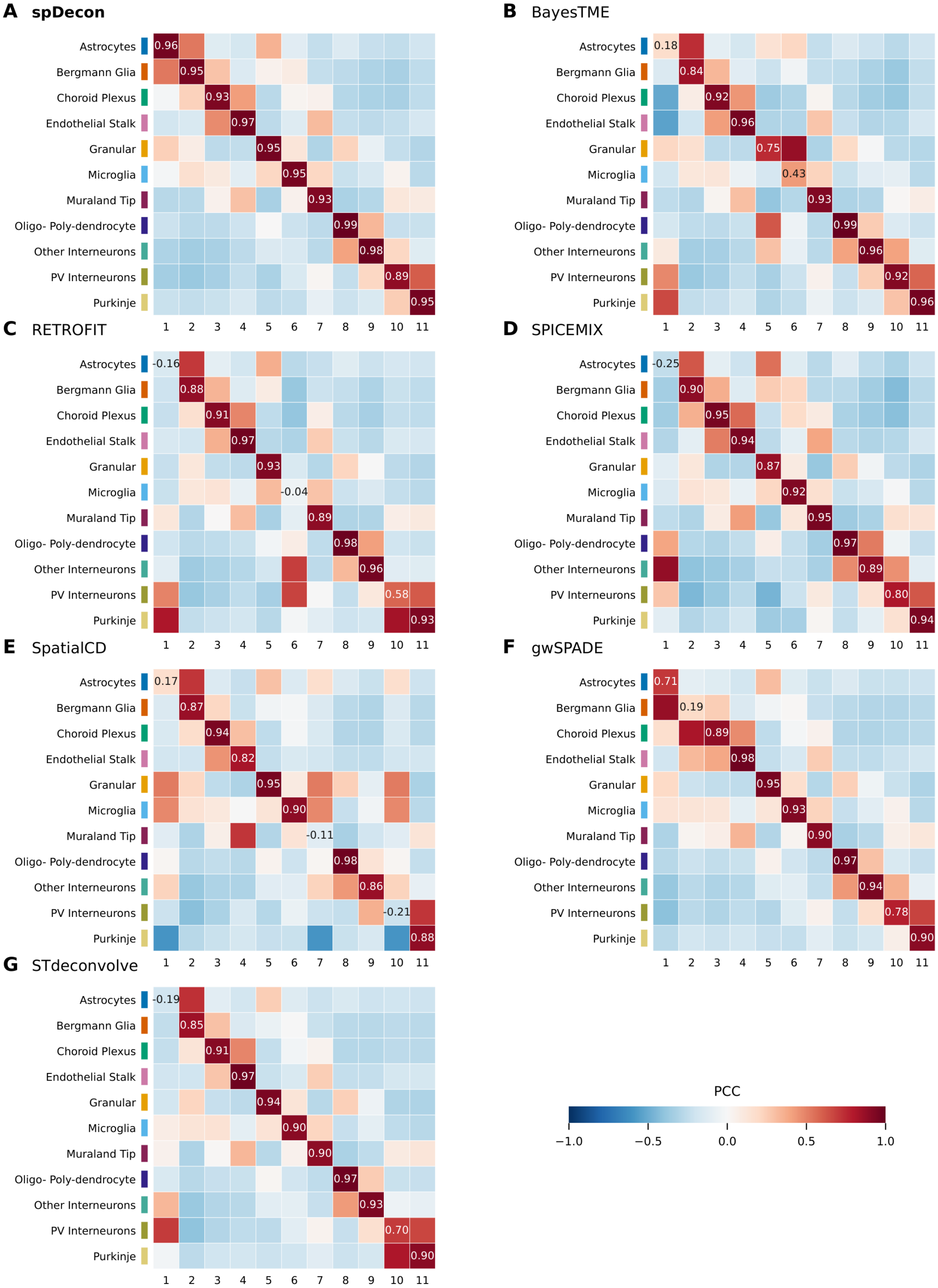


Fig. S2: **Cerebellum cell-type proportion correlations. A–G,** Methods follow panels B–H of Supplementary Fig. S1, using the same seed and spots. Matrices show PCC between true types (rows) and matched estimates (columns, numbered in row order). Diagonal values indicate corresponding types; all panels share a $-1$ to 1 scale.

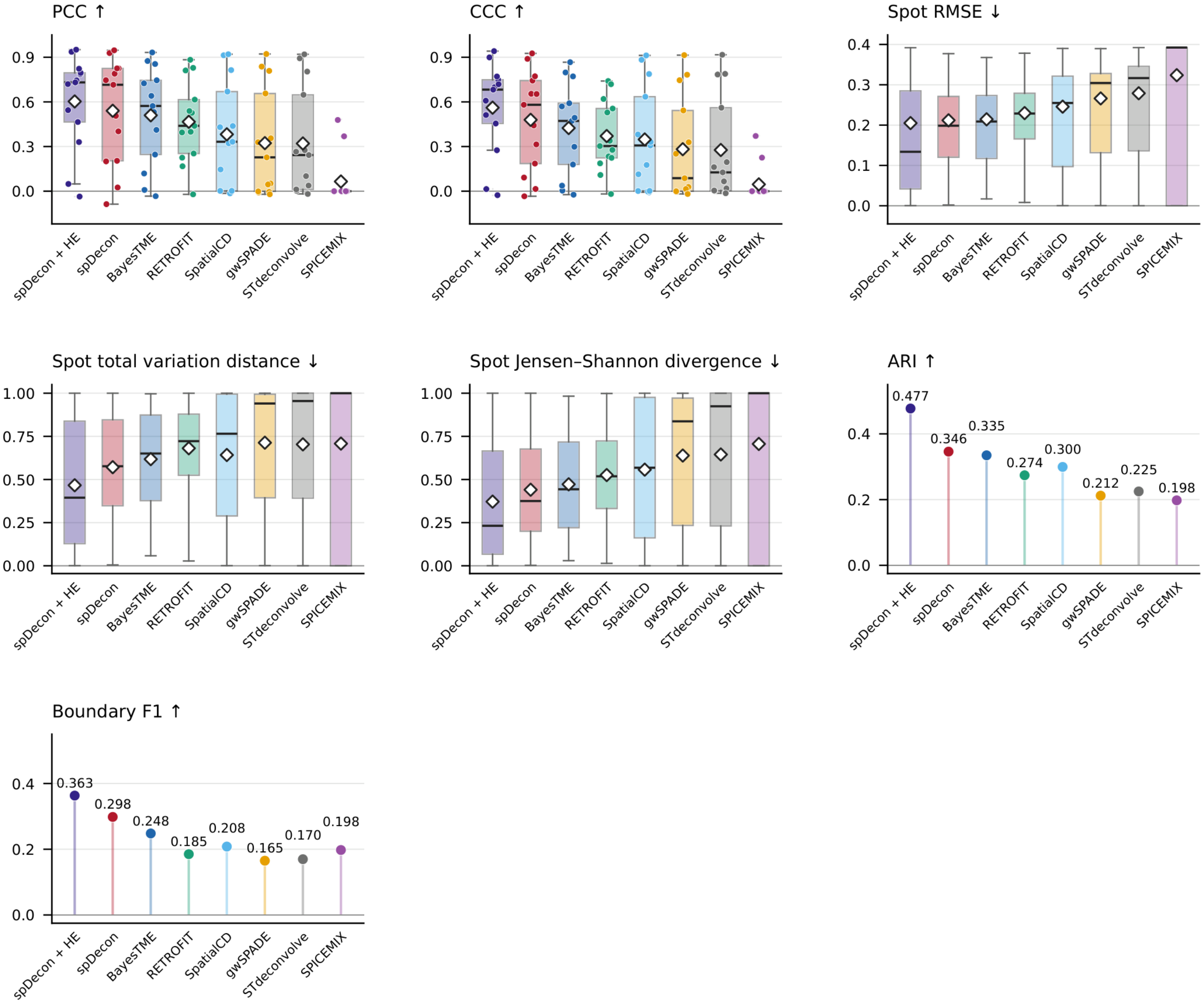


Fig. S3: **Normal1 regional composition and partition recovery in the broader eight-method benchmark.** spDecon with and without H&E is compared with BayesTME, RETROFIT, SpatialCD, gwSPADE, STdeconvolve and SPICEMIX on 5,861 common pseudo-spots and 13 pathology-associated regional categories. PCC and CCC are computed across spots for each matched region; colored points show all 13 regions. The spot-error panels summarize RMSE across the 13 fractions within each spot, total variation distance and base-two Jensen–Shannon divergence. Boxes span the 25th–75th percentiles, center lines indicate medians, and whiskers extend to the most extreme observations within 1.5 interquartile ranges; outliers are retained. White diamonds show aggregate scores: mean regional PCC/CCC, global RMSE, and mean spot-wise TVD/JSD. Global RMSE is the root mean square of spot-wise RMSE. ARI and boundary F1 are single whole-section scores from dominant-component labels; boundary F1 compares cross-region edges in the fixed evaluation graph. Both spDecon arms include spatial TV. SPICEMIX retained spots expressing at least ten selected genes; its fit had 2 of 13 nonzero components. Each method contributes one fit; the distributions describe within-section variation, without significance tests or resampling.

Table S15: **Complete four-method histology comparison underlying Fig. 3D,E.** All methods use the same section-specific component number and evaluation spots. Both spDecon arms include spatial TV; CellPie and FAST use H&E. Each row represents one fit.

| **A. Normal1 regional composition (5,861 spots; 13 regions)** | | | | | |
|---|---|---|---|---|---|
| Method | PCC ↑ | CCC ↑ | RMSE ↓ | TVD ↓ | JSD ↓ |
| spDecon + H&E | 0.6031 | 0.5613 | 0.2050 | 0.4666 | 0.3718 |
| spDecon (RNA + TV) | 0.5406 | 0.4795 | 0.2120 | 0.5714 | 0.4407 |
| CellPie | 0.5259 | 0.3867 | 0.2136 | 0.6560 | 0.4832 |
| FAST | 0.3786 | 0.1898 | 0.2483 | 0.8011 | 0.6304 |

| **B. Tissue partitions from maximum-weight components** | | | |
|---|---|---|---|
| Method | ARI ↑ | NMI ↑ | Boundary F1 ↑ |
| **Normal1 (5,861 spots; $K = 13$)** | | | |
| spDecon + H&E | 0.4773 | 0.6502 | 0.3633 |
| spDecon (RNA + TV) | 0.3461 | 0.5847 | 0.2983 |
| CellPie | 0.4203 | 0.5772 | 0.2369 |
| FAST | 0.1422 | 0.3255 | 0.1605 |
| **MOB (260 spots; $K = 5$)** | | | |
| spDecon + H&E | 0.6288 | 0.6515 | 0.8199 |
| spDecon (RNA + TV) | 0.5210 | 0.6394 | 0.7097 |
| CellPie | 0.6447 | 0.6846 | 0.8327 |
| FAST | 0.5002 | 0.5787 | 0.7491 |
| **HER2ST G2 (402 spots; $K = 6$)** | | | |
| spDecon + H&E | 0.3294 | 0.3941 | 0.4268 |
| spDecon (RNA + TV) | 0.2296 | 0.3252 | 0.4291 |
| CellPie | 0.2903 | 0.3457 | 0.4440 |
| FAST | 0.1291 | 0.2980 | 0.3310 |
| **HER2ST H1 (530 spots; $K = 6$)** | | | |
| spDecon + H&E | 0.4569 | 0.5397 | 0.3055 |
| spDecon (RNA + TV) | 0.3726 | 0.4554 | 0.2902 |
| CellPie | 0.3158 | 0.4769 | 0.2304 |
| FAST | 0.1798 | 0.2791 | 0.2481 |

In A, weights are normalized within spots and matched to regional fractions by a PCC-maximizing Hungarian assignment; the same assignment is used for all metrics. CellPie factors are composition proxies. PCC and CCC are averaged over regions, RMSE uses all spot–region entries, and TVD and base-two JSD are averaged over spots. In B, every method uses the argmax of its native weights. FAST has 12 dominant components in Normal1 despite rank 13. Boundary scores use the same 9,820, 530, 744 and 979 edges for Normal1, MOB, G2 and H1, respectively. FAST uses its default 1,000-iteration budget. Parameter settings and preprocessing are given in Supplementary Methods S6.3; Normal2 has no quantitative annotation target.

Table S16: **Normal1 composition and tissue-partition recovery.** Eight methods on 5,861 common pseudo-spots and 13 regional categories. Best values are bold.

| Method | PCC ↑ | CCC ↑ | RMSE ↓ | TVD ↓ | JSD ↓ | ARI ↑ | Boundary F1 ↑ |
|---|---:|---:|---:|---:|---:|---:|---:|
| spDecon + H&E | **0.6031** | **0.5613** | **0.2050** | **0.4666** | **0.3718** | **0.4773** | **0.3633** |
| spDecon | 0.5406 | 0.4795 | 0.2120 | 0.5714 | 0.4407 | 0.3461 | 0.2983 |
| BayesTME | 0.5099 | 0.4244 | 0.2145 | 0.6179 | 0.4722 | 0.3348 | 0.2481 |
| RETROFIT | 0.4663 | 0.3706 | 0.2298 | 0.6810 | 0.5258 | 0.2741 | 0.1851 |
| SpatialCD | 0.3821 | 0.3477 | 0.2458 | 0.6420 | 0.5571 | 0.2995 | 0.2082 |
| gwSPADE | 0.3230 | 0.2822 | 0.2662 | 0.7132 | 0.6389 | 0.2121 | 0.1652 |
| STdeconvolve | 0.3208 | 0.2768 | 0.2790 | 0.7036 | 0.6450 | 0.2250 | 0.1697 |
| SPICEMIX* | 0.0652 | 0.0459 | 0.3238 | 0.7080 | 0.7061 | 0.1979 | 0.1977 |

Both spDecon arms include TV. PCC/CCC average categories; RMSE uses all entries; TVD and base-two JSD average spots. ARI and boundary F1 are whole-support scores. One fit per method. *Native SPICEMIX after low-expression filtering; only 2 of 13 components remained nonzero. Normal2 is qualitative only and has no corresponding all-method scores.

Table S17: **Tissue-region recovery in three measured ST sections.** Best values within each section are bold; all metrics favor higher values.

| Method | ARI | NMI | Region PCC | Region AUROC | Boundary F1 | Boundary AUROC |
|---|---|---|---|---|---|---|
| **MOB (260 spots; 5 regions)** | | | | | | |
| spDecon + H&E | **0.6288** | **0.6515** | **0.8102** | **0.9564** | **0.8199** | **0.8987** |
| spDecon | 0.5210 | 0.6394 | 0.5583 | 0.8506 | 0.7097 | 0.7891 |
| SPICEMIX | 0.5863 | 0.6393 | 0.7540 | 0.9552 | 0.7979 | 0.8186 |
| RETROFIT | 0.5529 | 0.5903 | 0.5846 | 0.8489 | 0.7754 | 0.8375 |
| BayesTME | 0.5129 | 0.5853 | 0.4993 | 0.8228 | 0.7083 | 0.8214 |
| STdeconvolve | 0.3814 | 0.4710 | 0.4931 | 0.8141 | 0.6459 | 0.7420 |
| gwSPADE | 0.1447 | 0.2964 | 0.4662 | 0.8071 | 0.5631 | 0.7857 |
| SpatialCD | 0.1322 | 0.2848 | 0.4685 | 0.8184 | 0.5405 | 0.7308 |
| **HER2ST G2 (402 spots; 6 regions)** | | | | | | |
| spDecon + H&E | **0.3294** | **0.3941** | **0.5247** | **0.8126** | 0.4268 | 0.6429 |
| spDecon | 0.2296 | 0.3252 | 0.4101 | 0.7238 | 0.4291 | **0.6571** |
| SpatialCD | 0.2361 | 0.2692 | 0.4104 | 0.7896 | 0.3975 | 0.6447 |
| gwSPADE | 0.2286 | 0.2666 | 0.3771 | 0.7755 | 0.4042 | 0.6529 |
| SPICEMIX | 0.2159 | 0.2759 | 0.4078 | 0.7537 | **0.4349** | 0.6137 |
| STdeconvolve | 0.1855 | 0.2505 | 0.3664 | 0.7610 | 0.3938 | 0.6367 |
| BayesTME | 0.1907 | 0.2864 | 0.3549 | 0.7002 | 0.3757 | 0.6355 |
| RETROFIT | 0.1504 | 0.2433 | 0.3290 | 0.7053 | 0.4182 | 0.6250 |
| **HER2ST H1 (530 spots; 6 regions)** | | | | | | |
| spDecon + H&E | **0.4569** | **0.5397** | **0.6985** | **0.9222** | **0.3055** | **0.7716** |
| spDecon | 0.3726 | 0.4554 | 0.6597 | 0.9037 | 0.2902 | 0.7322 |
| SPICEMIX | 0.3167 | 0.4415 | 0.6231 | 0.8863 | 0.2770 | 0.7165 |
| gwSPADE | 0.2187 | 0.3408 | 0.4665 | 0.8110 | 0.2119 | 0.5780 |
| SpatialCD | 0.2357 | 0.3011 | 0.4624 | 0.8365 | 0.1497 | 0.5554 |
| BayesTME | 0.2204 | 0.3020 | 0.4040 | 0.7891 | 0.1739 | 0.6412 |
| RETROFIT | 0.2161 | 0.2985 | 0.4020 | 0.7867 | 0.2128 | 0.6542 |
| STdeconvolve | 0.2164 | 0.2825 | 0.4183 | 0.8078 | 0.1672 | 0.6227 |

Both spDecon variants include TV and share the same RNA consensus. Scores use the common annotated spots within each section and one fixed fit per method. Region scores average matched categories; partition and boundary scores use the whole support.

Table S18: **Selected component-associated genes.** Values describe observed RNA on the spatial-display support, with literature supporting the corresponding expression program.

| Data set | Component | Matched region | Gene | Expression–$P$ PCC | Region AUROC | Reference |
|---|---|---|---|---|---|---|
| Normal1 | C2 | Brunner's gland | *TFF2* | 0.681 | 0.987 | [65] |
| Normal1 | C3 | Duodenal surface gland | *SLC26A3* | 0.843 | 0.995 | [38] |
| Normal1 | C4 | Surface epithelial gland | *GKN2* | 0.795 | 0.956 | [39] |
| Normal2 | C1 | Unassigned | *MYH11* | 0.733 | – | [66] |
| Normal2 | C2 | Unassigned | *GKN2* | 0.768 | – | [39] |
| Normal2 | C6 | Unassigned | *PTPRC* | 0.502 | – | [66] |
| MOB | C2 | GCL | *Nrgn* | 0.710 | 0.936 | [35] |
| MOB | C5 | MCL | *Cdhr1* | 0.597 | 0.842 | [1] |
| HER2ST G2 | C6 | cancer in situ | *MGP* | 0.393 | 0.923 | [36] |
| HER2ST G2 | C4 | adipose tissue | *FABP4* | 0.362 | 0.640 | [36] |
| HER2ST G2 | C5 | immune infiltrate | *HLA-DRA* | 0.357 | 0.712 | [36] |
| HER2ST G2 | C1 | invasive cancer | *GLYATL2* | 0.301 | 0.764 | [36] |
| HER2ST H1 | C2 | breast glands | *SCGB2A2* | 0.559 | 0.751 | [36] |
| HER2ST H1 | C3 | cancer in situ | *ERBB2* | 0.527 | 0.817 | [36] |
| HER2ST H1 | C5 | immune infiltrate | *HLA-DRA* | 0.447 | 0.816 | [36] |

PCC uses log-transformed CP10k and fitted component weights. AUROC compares observed gene expression inside versus outside the matched dominant region; it is not a component-recovery score. Supports: Normal1 5,904; Normal2 9,395; MOB 260; G2 402; H1 530. Normal2 has no verified region labels. Literature associations are not claims of exclusive region specificity: in particular, Omp supports olfactory sensory axons across ONL/GL, and TFF2 supports a mucous-gland program.

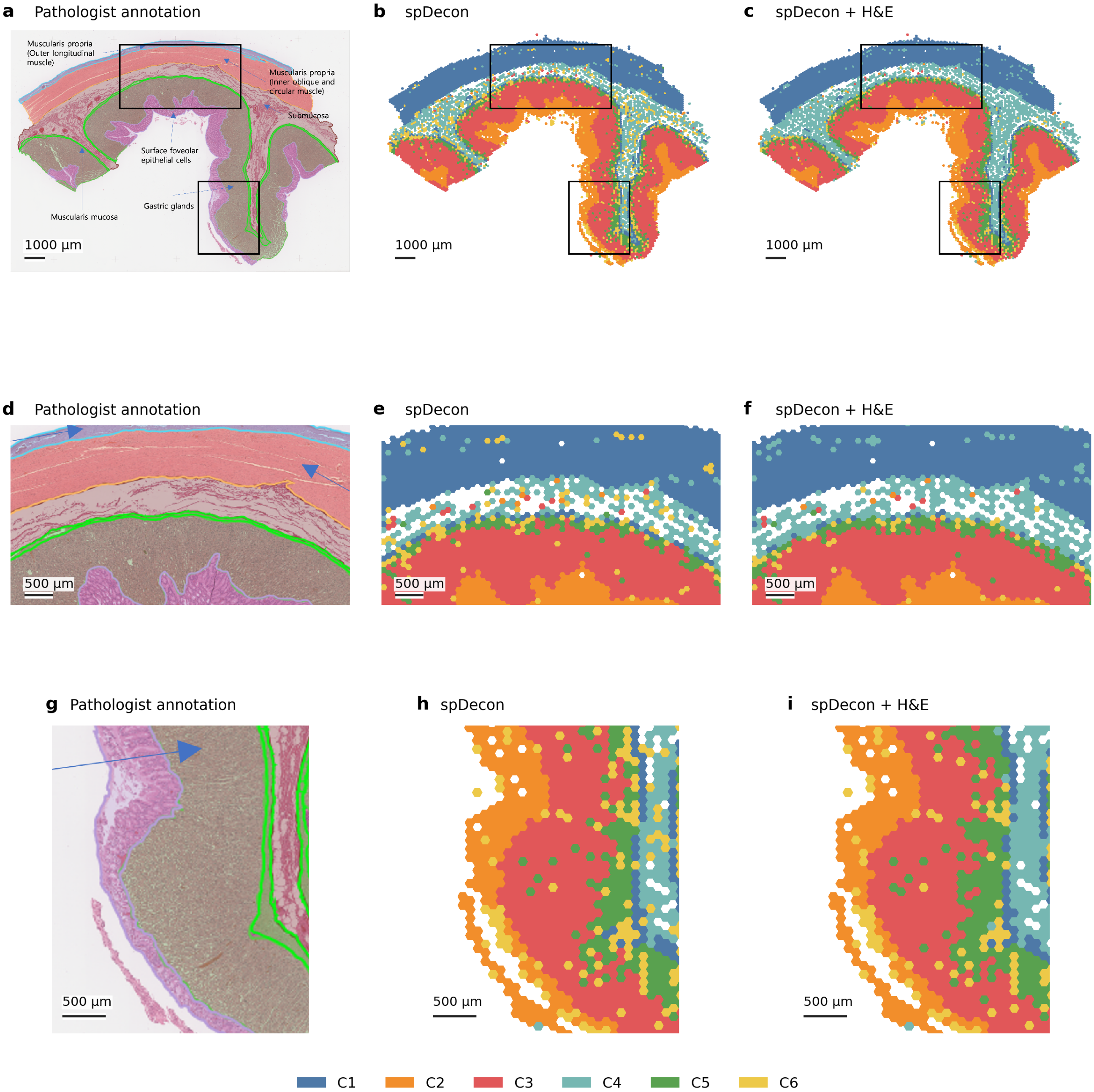


Fig. S4: **Normal2 pathology and component maps.** Author-provided annotation and paired dominant-component maps for 9,395 pseudo-spots, with two anatomical enlargements. colors align components between models; they do not identify the annotation colors. Both arms include TV. Qualitative comparison only.

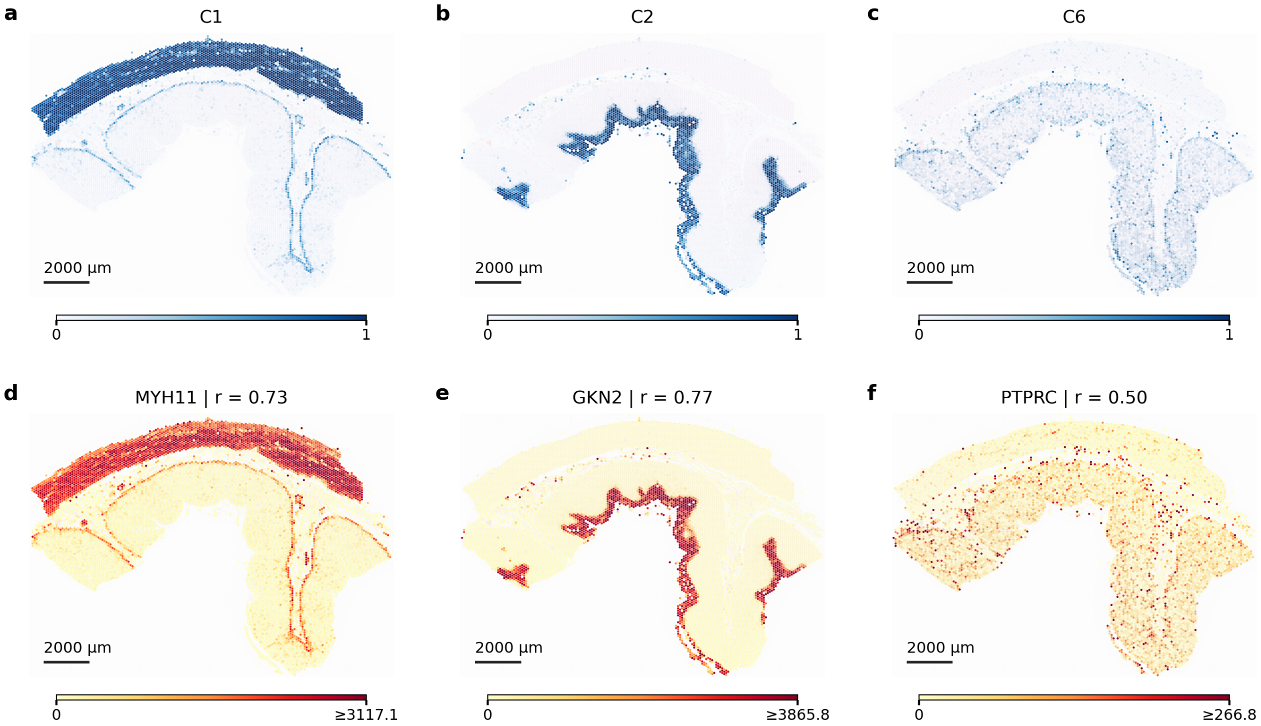


Fig. S5: **Normal2 component-associated expression.** Selected component weights (a–c) and observed marker expression (d–f). Components retain their unsupervised IDs; no regional ground truth is imposed. Gene maps use linear CP10k with gene-wise Q99 caps; $r$ uses log-transformed expression. All components are from the H&E+TV fit.

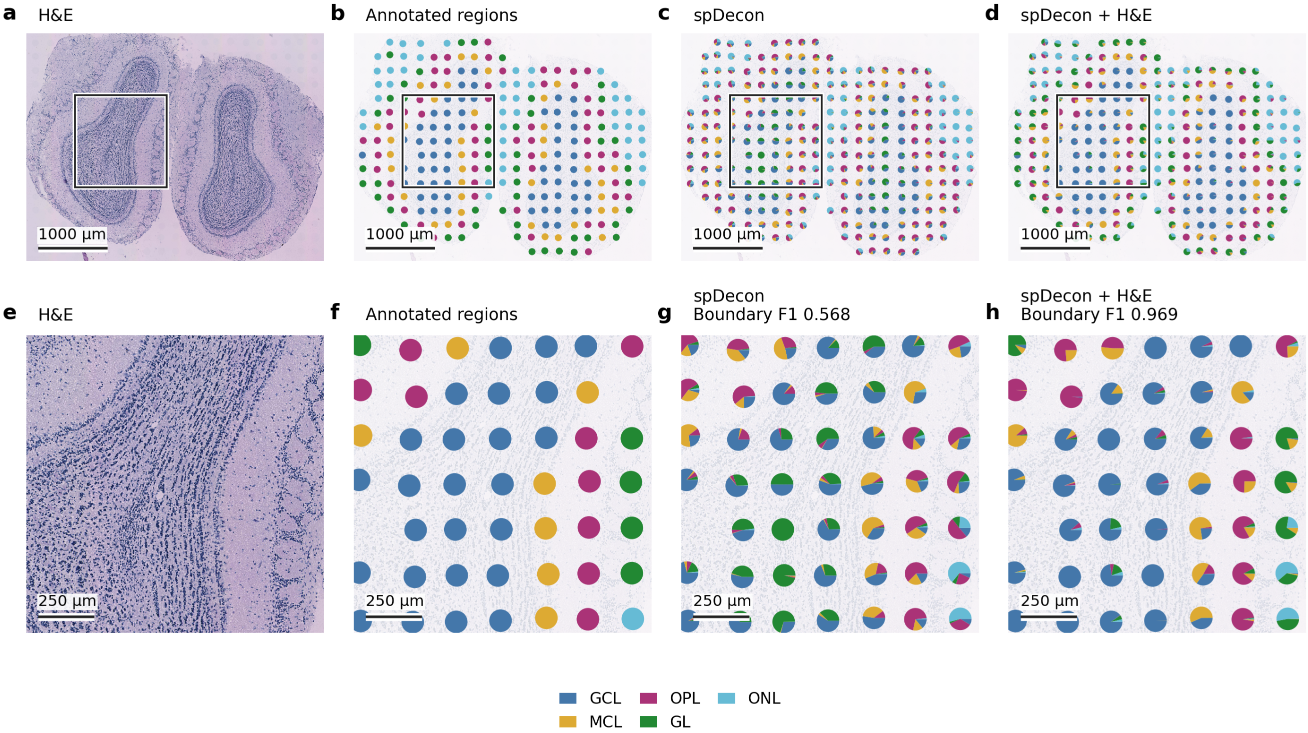


Fig. S6: **MOB spatial recovery.** H&E, region annotations, and paired spDecon mixtures on 260 spots. The lower row shows an enlarged view of the boxed region. colors are matched after fitting; both arms include TV. Scores refer to the enlargement.

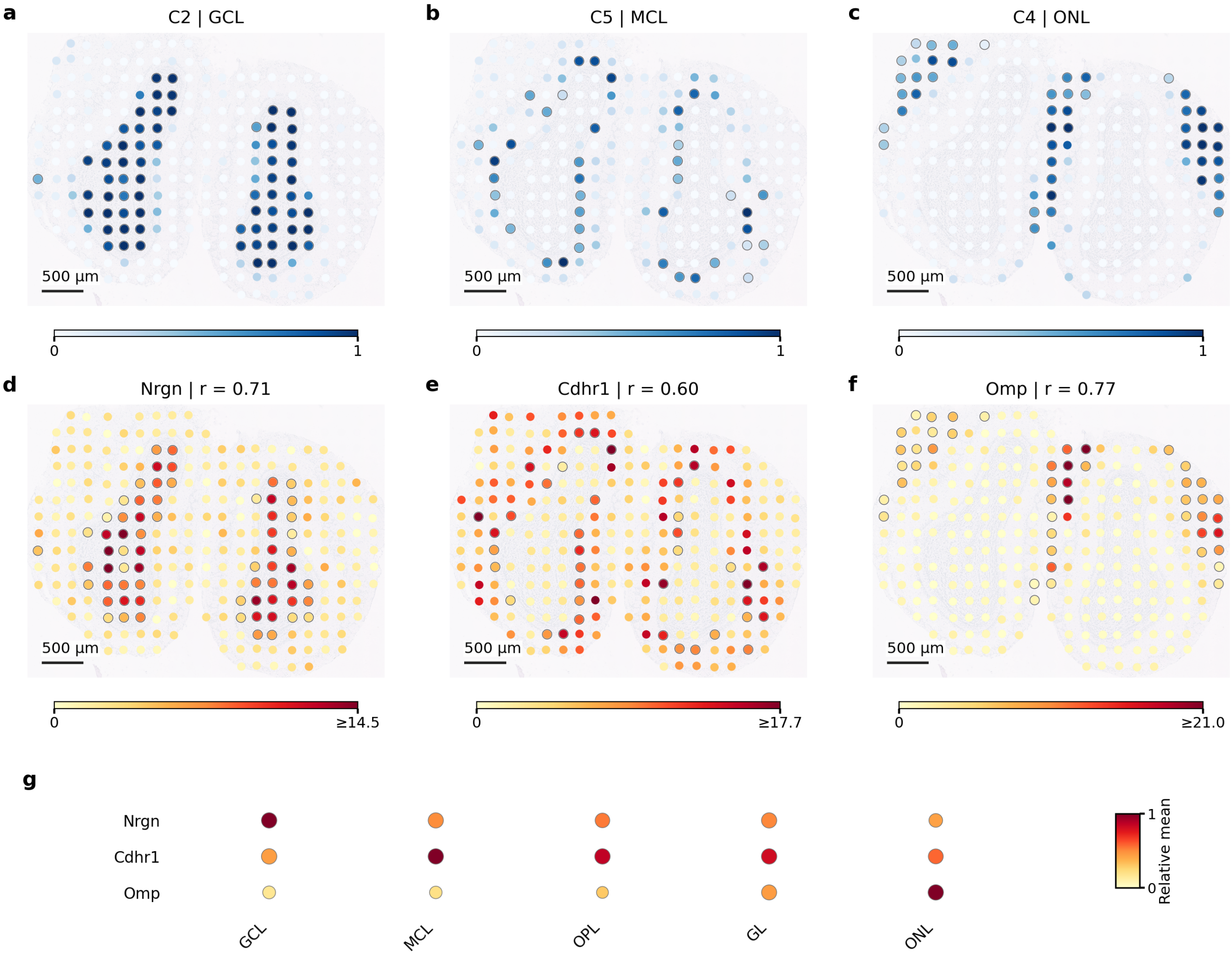


Fig. S7: **MOB component-associated expression.** Selected component weights (a–c) and observed marker expression (d–f). Rings mark matched regions; g summarizes expression across annotated regions. Gene maps use linear CP10k with gene-wise Q99 caps; $r$ uses log-transformed expression. All components are from the H&E+TV fit.

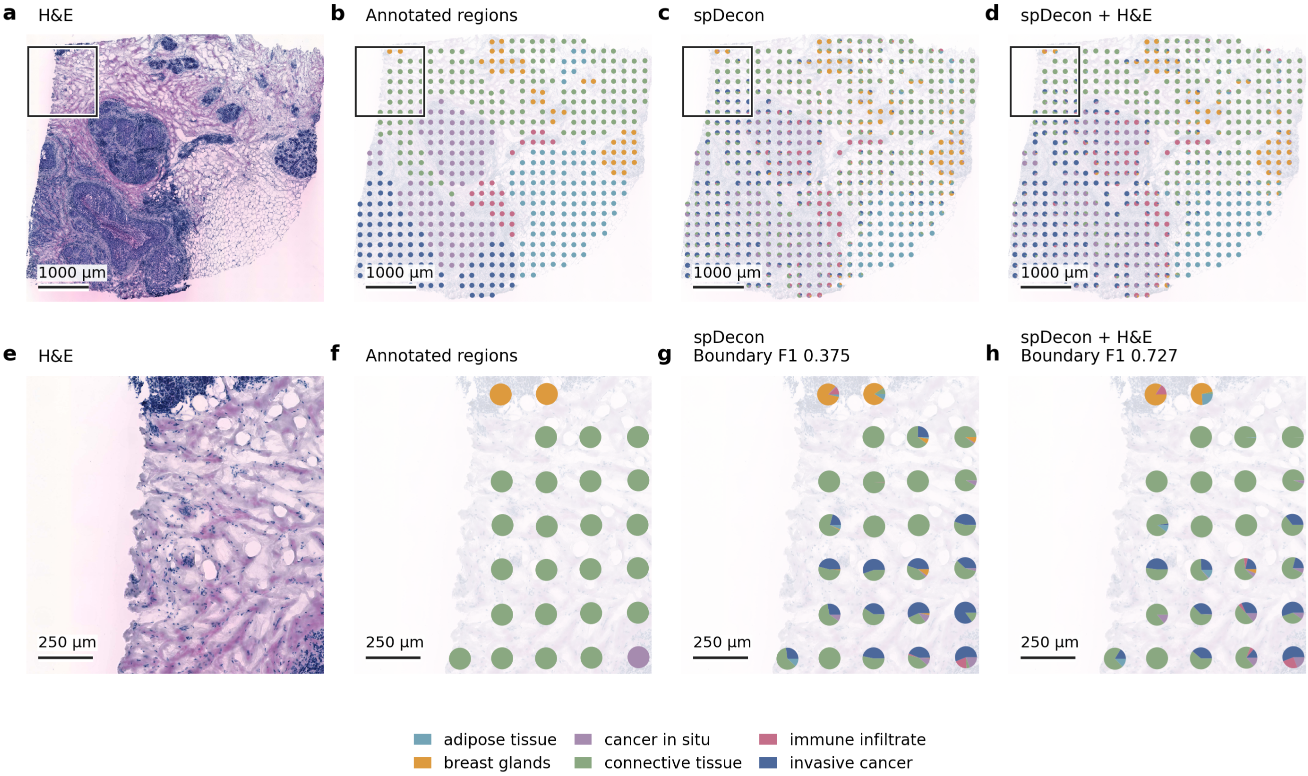


Fig. S8: **HER2ST H1 spatial recovery.** H&E, region annotations, and paired spDecon mixtures on 530 spots. The lower row shows an enlarged view of the boxed region. colors are matched after fitting; both arms include TV. Scores refer to the enlargement.

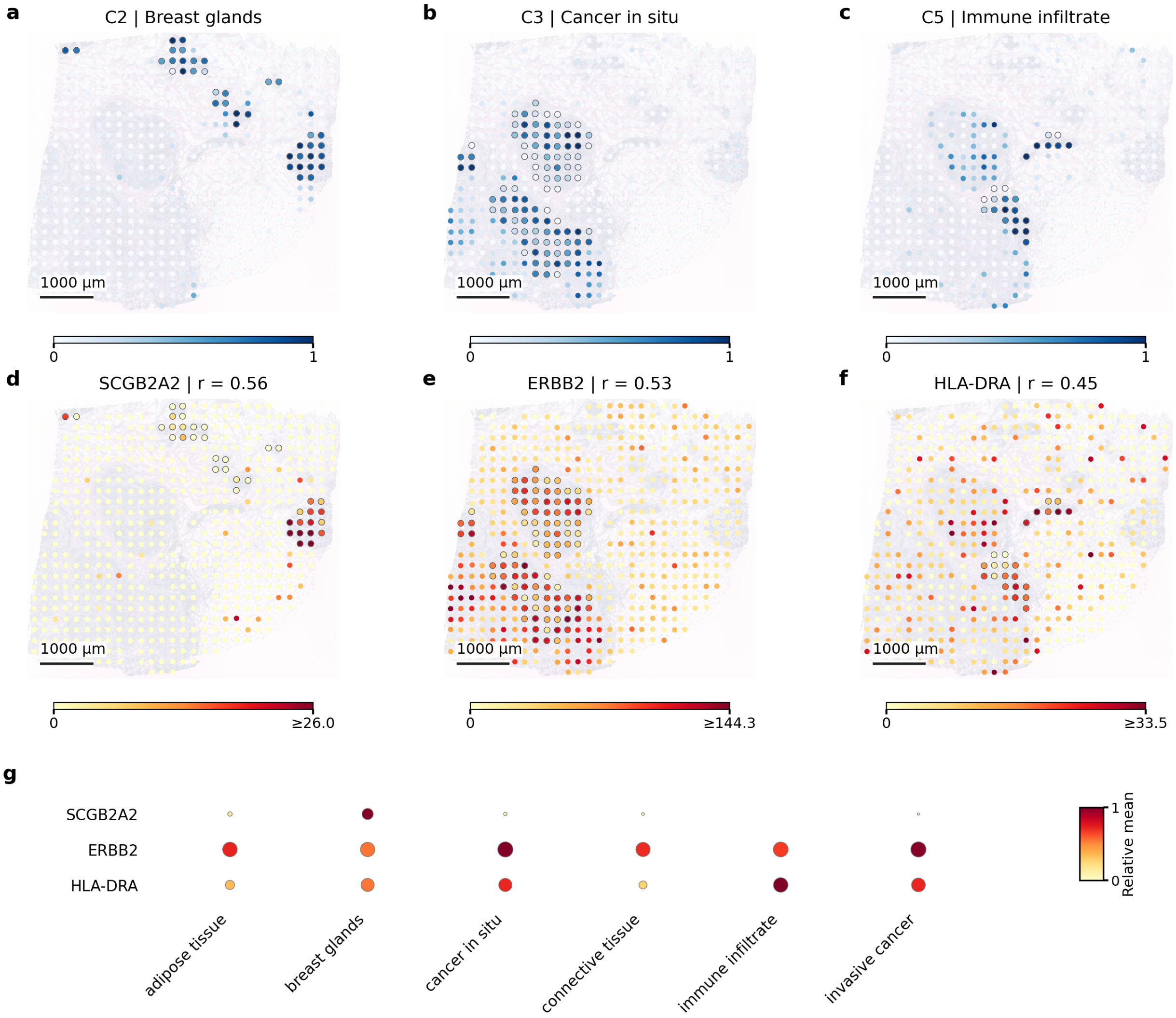


Fig. S9: **HER2ST H1 component-associated expression.** Selected component weights (a–c) and observed marker expression (d–f). Rings mark matched regions; g summarizes expression across annotated regions. Gene maps use linear CP10k with gene-wise Q99 caps; $r$ uses log-transformed expression. All components are from the H&E+TV fit.

Table S19: **Data sets and spDecon settings for cross-modal evaluation.** RCC inputs contain 405 RNA features and 27 fluorescence-derived protein features; ATAC inputs contain 20,000 highly variable peaks. Scored spots are the common support of all local methods. $K_{\text{free}}$ is the shared reference-free rank, whereas $K_{\text{ref}}$ includes all supplied reference types. RCC uses fixed spatial TV weight 0.05 in both assays; ATAC reference-free weights are automatically calibrated with $\alpha_s = 0.05$, calibration seed 1 and fit seed 0. Reference-based ATAC fitting retains fixed profiles without TV.

| Data set | Input spots | Scored spots | $K_{\text{free}}$ | $K_{\text{ref}}$ | $\lambda_S$ |
| --- | --- | --- | --- | --- | --- |
| RCC RNA/protein | 1,595 | 1,595 | 9 | – | 0.05 |
| Melanoma_ATAC_20K | 360 | 353 | 10 | 10 | 0.0053734 |
| Brain_1 | 961 | 961 | 3 | 13 | 0.0015225 |
| Brain_2 | 961 | 961 | 10 | 13 | 0.0031847 |
| Brain_3 | 961 | 961 | 12 | 13 | 0.0031957 |
| Brain_4 | 961 | 961 | 11 | 13 | 0.0042832 |
| Heart_1 | 961 | 961 | 3 | 12 | 0.0027346 |
| Heart_2 | 961 | 954 | 10 | 12 | 0.0027560 |
| Heart_3 | 961 | 843 | 12 | 12 | 0.0030585 |
| Heart_4 | 961 | 961 | 10 | 12 | 0.0037908 |

Table S20: **Independent RNA–protein correspondence across seven methods.** All methods use 1,595 bins and nine components. PCC, CCC, Spearman $\rho$ and hotspot Dice hold out component matching in four folds; model fitting uses all bins. Dice averages top 5–30% thresholds. Component ARI averages nine component-versus-rest dominant-region comparisons after full-data PCC matching; overall ARI compares the complete nine-way partition. Nonzero protein components are retained alongside zero maps. gwSPADE uses the completed uncompressed protein fit. Scores are descriptive for one section and one fit per assay.

| Method | PCC | CCC | $\rho$ | Dice | Comp. ARI | Overall ARI | Nonzero protein |
|---|---|---|---|---|---|---|---|
| spDecon | 0.6990 | 0.6308 | 0.5902 | 0.5738 | 0.4116 | 0.4784 | 9/9 |
| BayesTME | 0.6137 | 0.5359 | 0.5917 | 0.4994 | 0.2586 | 0.1952 | 9/9 |
| RETROFIT | 0.4981 | 0.4254 | 0.4908 | 0.4443 | 0.1917 | 0.2168 | 9/9 |
| gwSPADE | 0.3877 | 0.3151 | 0.3492 | 0.4113 | 0.1572 | 0.0319 | 9/9 |
| SpatialCD | 0.3628 | 0.2547 | 0.3582 | 0.3807 | 0.0415 | 0.0784 | 9/9 |
| STdeconvolve | 0.3433 | 0.2625 | 0.3326 | 0.3715 | 0.1118 | 0.0633 | 9/9 |
| SPICEMIX | 0.1377 | 0.0630 | 0.1317 | 0.0459 | 0.0424 | 0.1043 | 2/9 |

Table S21: **Exploratory molecular and pathology support for selected RCC pairs.** These pairs are visualized in Supplementary Fig. S11. RNA and protein markers are observed panel-total-normalized signals, not reconstructions. $r_{RP}$ compares the two component maps; $r_R$ and $r_P$ compare each component with its within-assay marker. Enrichment is the fraction of top-20% component-hotspot area overlapping the indicated pathology region, divided by that region's fraction of all retained bin area. Immune infiltration occupies 12.17% and tumor 76.92% of retained bin area. Marker features entered fitting; pathology annotations were evaluation-only. PanCK versus KRT8/KRT18 is a lineage-level comparison. These examples do not establish exact cell-type fractions.

| Pair | RNA/protein markers | Region | $r_{RP}$ | $r_R$ | $r_P$ | RNA enrich. | Protein enrich. |
| --- | --- | --- | --- | --- | --- | --- | --- |
| R7/P3 | MS4A1/CD20 | Immune | 0.9879 | 0.9842 | 0.9884 | 4.52 | 4.42 |
| R9/P4 | CD3E/CD3E | Immune | 0.8757 | 0.8099 | 0.7916 | 3.78 | 3.96 |
| R1/P8 | KRT8 + KRT18/PanCK | tumor | 0.6271 | 0.8566 | 0.6507 | 1.24 | 1.18 |

Table S22: **ATAC recovery on complete type axes and common scoring spots.** Gold uses 353 shared melanoma spots and all ten types. Silver gives equal weight to eight brain/heart designs, retaining all 13 brain or 12 heart types, including absent types. Reference-free matching is four-fold held out; reference-based labels are supplied. PCC and CCC are type means; RMSE is over the complete spot-by-type matrix; TVD and base-two Jensen–Shannon distance are spot means. Lower RMSE, TVD and JS distance are better. The reference-based setting uses same-source reference profiles and signal-yield calibration. Fig. 4F displays the Gold results.

| Group | Method | PCC | CCC | RMSE | TVD | JS distance |
| --- | --- | --- | --- | --- | --- | --- |
| Gold | spDecon (ref.-based) | 0.8605 | 0.8488 | 0.0840 | 0.1838 | 0.2292 |
| Gold | spDecon (ref.-free) | 0.4081 | 0.3676 | 0.1868 | 0.4766 | 0.5627 |
| Gold | SPICEMIX | 0.3891 | 0.3633 | 0.1874 | 0.4569 | 0.5313 |
| Gold | BayesTME | 0.2817 | 0.1361 | 0.1698 | 0.5818 | 0.6296 |
| Gold | RETROFIT | 0.3943 | 0.3542 | 0.2154 | 0.5870 | 0.6641 |
| Gold | STdeconvolve | 0.2593 | 0.2325 | 0.2244 | 0.6107 | 0.6730 |
| Gold | gwSPADE | 0.3424 | 0.2912 | 0.2072 | 0.6002 | 0.6717 |
| Gold | SpatialCD | 0.1724 | 0.1519 | 0.2331 | 0.6497 | 0.7161 |
| Silver | spDecon (ref.-based) | 0.5528 | 0.5423 | 0.0801 | 0.2587 | 0.3176 |
| Silver | spDecon (ref.-free) | 0.3104 | 0.2709 | 0.1215 | 0.4185 | 0.4743 |
| Silver | SPICEMIX | 0.2533 | 0.2160 | 0.1368 | 0.4600 | 0.5192 |
| Silver | BayesTME | 0.1859 | 0.0566 | 0.1056 | 0.4297 | 0.4767 |
| Silver | RETROFIT | 0.2946 | 0.1657 | 0.1389 | 0.5014 | 0.5414 |
| Silver | STdeconvolve | 0.1559 | 0.0544 | 0.1112 | 0.4298 | 0.4801 |
| Silver | gwSPADE | 0.2029 | 0.1812 | 0.1431 | 0.5021 | 0.5489 |
| Silver | SpatialCD | 0.2006 | 0.1700 | 0.1418 | 0.4962 | 0.5456 |

Table S23: **Cell-type-resolved melanoma recovery by spDecon.** All ten types and all 353 common spots are retained. Free predictions use held-out matching; reference-based predictions use supplied identities. Mean fractions are percentages. Figure 4G shows selected cell types from this analysis.

| Mode | Type | PCC | CCC | RMSE | True mean (%) | Pred. mean (%) |
|---|---|---|---|---|---|---|
| Free | T_CD4 | 0.0798 | 0.0468 | 0.2079 | 2.55 | 10.32 |
| Free | T_CD8 | 0.4671 | 0.2723 | 0.3736 | 39.56 | 11.97 |
| Free | T_reg | -0.0183 | -0.0158 | 0.1919 | 3.13 | 7.51 |
| Free | mDC | 0.0553 | 0.0408 | 0.1220 | 1.28 | 3.47 |
| Free | mono-mac | 0.7522 | 0.7482 | 0.1332 | 11.82 | 10.28 |
| Free | myeloid | 0.0752 | 0.0640 | 0.1347 | 1.40 | 3.72 |
| Free | pDC | 0.1781 | 0.0621 | 0.1498 | 0.31 | 6.58 |
| Free | plasma | 0.7707 | 0.7554 | 0.1456 | 8.58 | 10.69 |
| Free | tumor_1 | 0.8761 | 0.8756 | 0.1391 | 21.08 | 21.66 |
| Free | tumor_2 | 0.8452 | 0.8260 | 0.1249 | 10.29 | 13.79 |
| Reference | T_CD4 | 0.8829 | 0.8686 | 0.0400 | 2.55 | 3.38 |
| Reference | T_CD8 | 0.8658 | 0.8604 | 0.1482 | 39.56 | 37.18 |
| Reference | T_reg | 0.8693 | 0.8643 | 0.0536 | 3.13 | 4.11 |
| Reference | mDC | 0.6948 | 0.6945 | 0.0408 | 1.28 | 1.31 |
| Reference | mono-mac | 0.8395 | 0.8378 | 0.1067 | 11.82 | 11.48 |
| Reference | myeloid | 0.8963 | 0.8798 | 0.0378 | 1.40 | 1.89 |
| Reference | pDC | 0.8403 | 0.7690 | 0.0174 | 0.31 | 0.43 |
| Reference | plasma | 0.8861 | 0.8835 | 0.0945 | 8.58 | 9.29 |
| Reference | tumor_1 | 0.9128 | 0.9126 | 0.1177 | 21.08 | 20.59 |
| Reference | tumor_2 | 0.9174 | 0.9172 | 0.0806 | 10.29 | 10.36 |

Table S24: **Separate comparison with released reference-based ATAC benchmark scores.** All 360 gold spots and 961 spots per silver design are used, following the published evaluation convention [18]. Silver scores weight designs equally. Comparator scores were released by the benchmark authors, not recomputed from local reruns. cell2location readouts are separated to avoid masking their different performance. The public preparation procedure was followed, but byte-identical historical inputs are not established for every design. These values provide published-baseline context and are distinct from Table S22.

| Group | Method | Source | RMSE | JS distance |
|---|---|---|---|---|
| Gold | RCTD | Released score | 0.1066 | 0.2878 |
| Gold | Tangram (cell) | Released score | 0.0784 | 0.2051 |
| Gold | spatialDWLS | Released score | 0.1904 | 0.5002 |
| Gold | DestVI | Released score | 0.2071 | 0.7340 |
| Gold | spDecon | This study | 0.0835 | 0.2278 |
| Gold | cell2location (means) | Released score | 0.0882 | 0.2491 |
| Gold | cell2location (q05) | Released score | 0.0916 | 0.2277 |
| Silver | RCTD | Released score | 0.0845 | 0.3343 |
| Silver | Tangram (cell) | Released score | 0.1448 | 0.6637 |
| Silver | spatialDWLS | Released score | 0.1223 | 0.4809 |
| Silver | DestVI | Released score | 0.1066 | 0.5003 |
| Silver | spDecon | This study | 0.0803 | 0.3177 |
| Silver | cell2location (means) | Released score | 0.0795 | 0.3375 |
| Silver | cell2location (q05) | Released score | 0.0833 | 0.3268 |

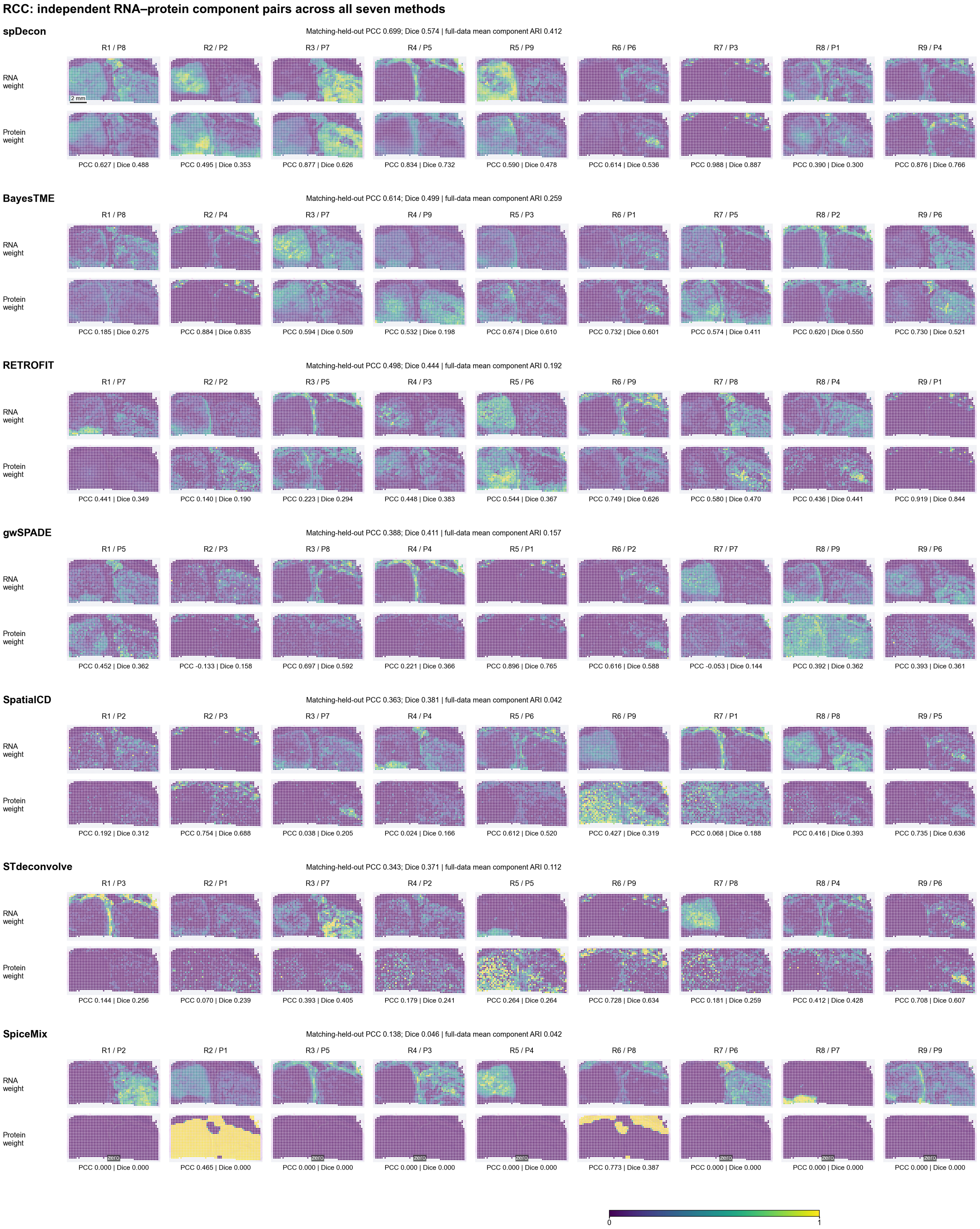



Fig. S10: **RNA–protein component correspondence across seven methods.** Seven method blocks each show RNA above protein, with nine full-data PCC-matched component pairs across columns. All 1,595 bins and all nine pairs are retained, including zero protein maps. Pair numbers are method-specific. Each pair shares a 0–1 scale after division by its common RNA–protein maximum; disks of diameter $170\,\mu$m display continuous component weights at $200\,\mu$m bin centers over the same registered H&E crop. Maps have no interpolation. Pair labels report full-data PCC and hotspot Dice; method headers report held-out-matching PCC and Dice and mean full-data component-wise ARI, corresponding to Fig. 4B. spDecon uses spatial TV, and gwSPADE uses uncompressed protein counts. Scale bar, 2 mm.

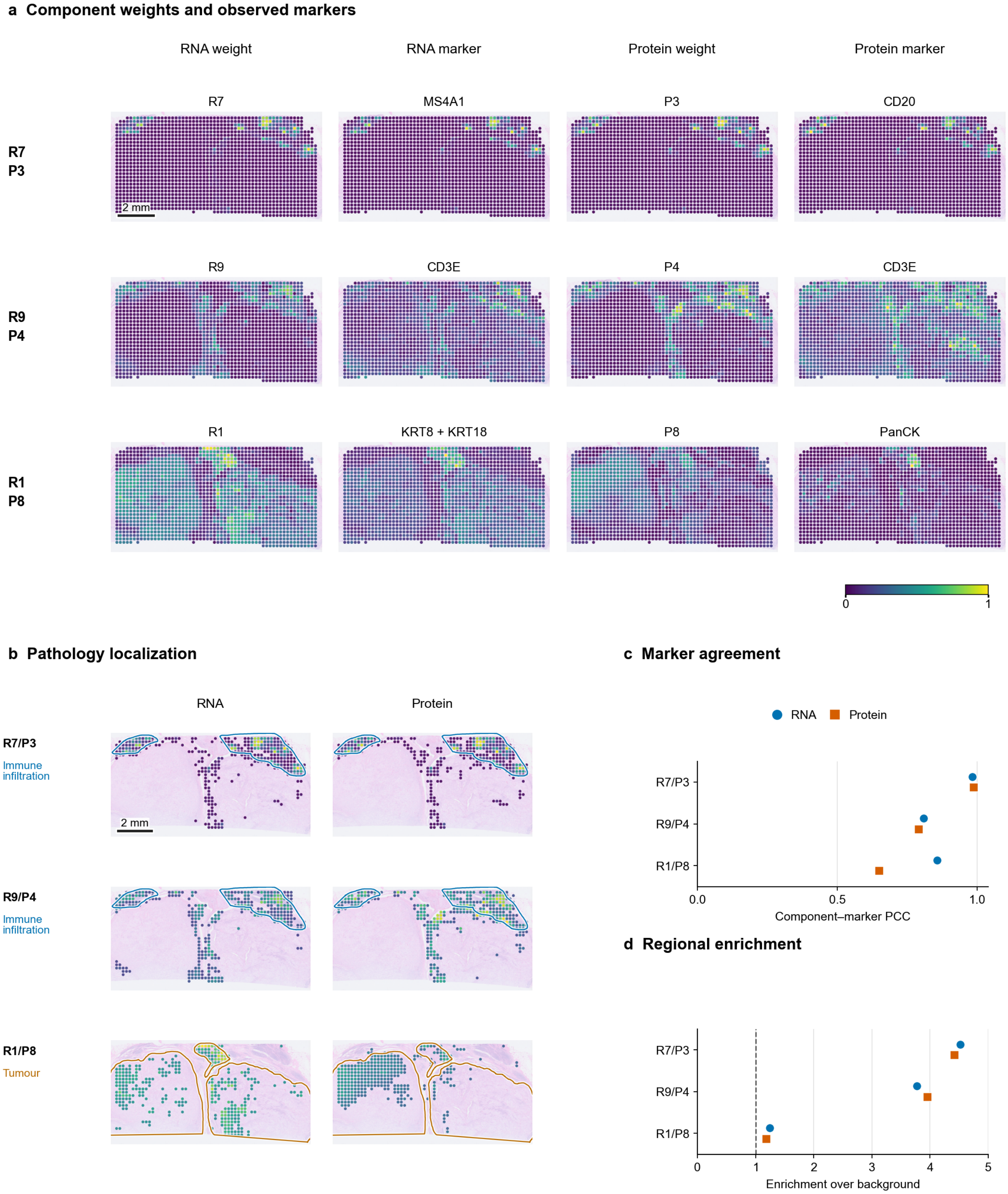



Fig. S11: **Molecular markers and pathology support selected spDecon components in RCC.** **a,** Independently fitted RNA and protein weights and observed marker signals for R7/P3, R9/P4 and R1/P8 across all 1,595 bins. Markers are normalized to their assay-panel total per bin and multiplied by 10,000; *KRT8* and *KRT18* are summed. For display, weights share each pair's maximum and each marker uses its own maximum, giving linear 0–1 scales without clipping or smoothing. Disks of diameter 170 $\mu$m are centered on 200 $\mu$m bins over registered H&E. **b,** Top-20% component hotspots with immune-infiltration (blue) or tumor (ocher) outlines. Scale bars in a and b, 2 mm. **c,** Component–marker PCC across all bins; circles indicate RNA and squares protein. **d,** Hotspot enrichment in the indicated region, calculated from full bin-footprint overlaps relative to the regional background. The dashed line denotes no enrichment. Exact values are in Supplementary Table S21. These are exploratory examples from one section; markers entered fitting, whereas pathology annotations were used only for evaluation.

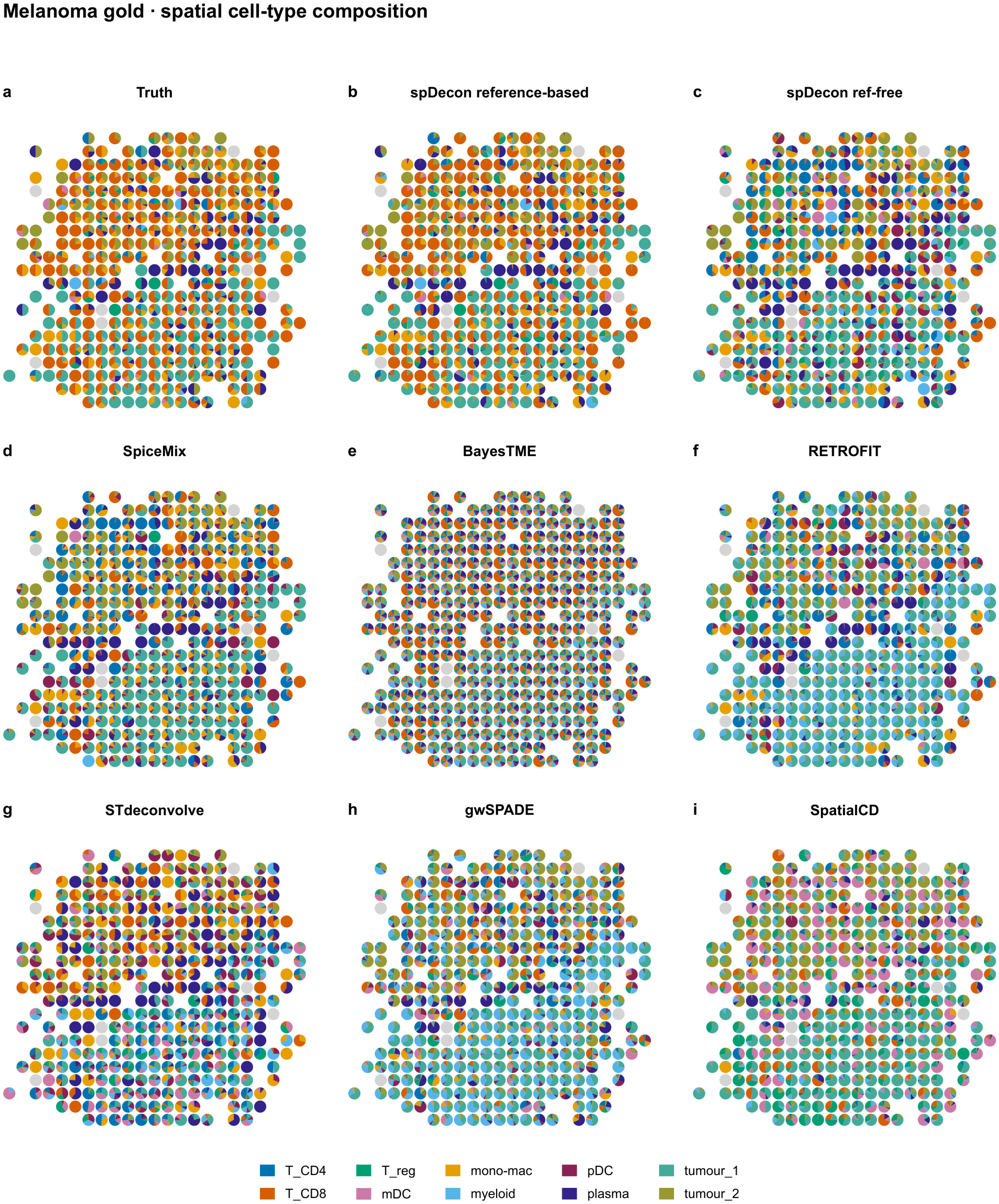


Fig. S12: **Spatial cell-type compositions in the melanoma ATAC gold standard.** **a**, Ground truth. **b,c**, Reference-based and reference-free spDecon, respectively; reference-free spDecon includes calibrated spatial TV. **d–i**, SPICEMIX, BayesTME, RETROFIT, STdeconvolve, gwSPADE and SpatialCD, respectively. Each pie represents one 250-$\mu$m spatial bin, with sector colors indicating the ten cell types and sector sizes showing their ground-truth or estimated fractions. The comparison uses 353 common pseudo-spots out of 360 original spots; gray circles mark spots outside this common support in every panel, including ground truth. Reference-free components use full-data assignment for descriptive display, whereas reference-based predictions retain their supplied cell-type identities (Supplementary Methods S8.5). No additional spatial smoothing was applied for visualization, and the supplied spatial orientation is retained.

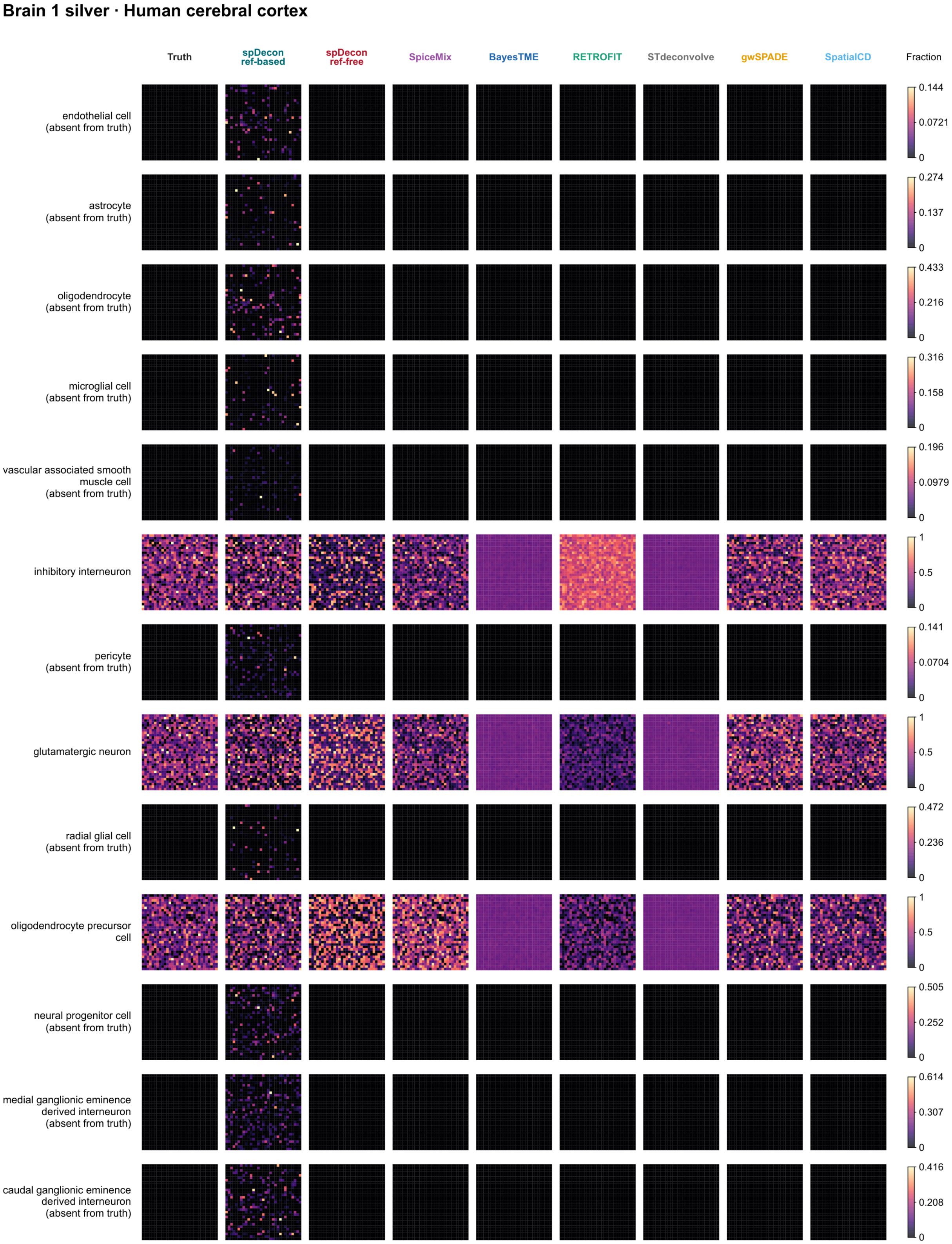


Fig. S13: **Complete cell-type spatial comparison in the Brain_1 ATAC silver standard.** Rows show all 13 brain cell types across 961 common spots out of 961 original spots in the one-region design. Columns show truth, reference-based and reference-free spDecon (the latter using calibrated spatial TV), and six reference-free comparators. Reference-free components use full-data assignment for descriptive display; fixed-reference predictions retain their supplied type identities (Supplementary Methods S8.5). color scales run from zero to the maximum across all columns within each row. Gray marks spots outside the common cohort, including in truth; white marks unoccupied grid positions. Maps are unsmoothed. Reference-free fractions for types absent from truth are set to zero. Each tile is one simulated spot in the supplied orientation; coordinates have no physical distance scale.

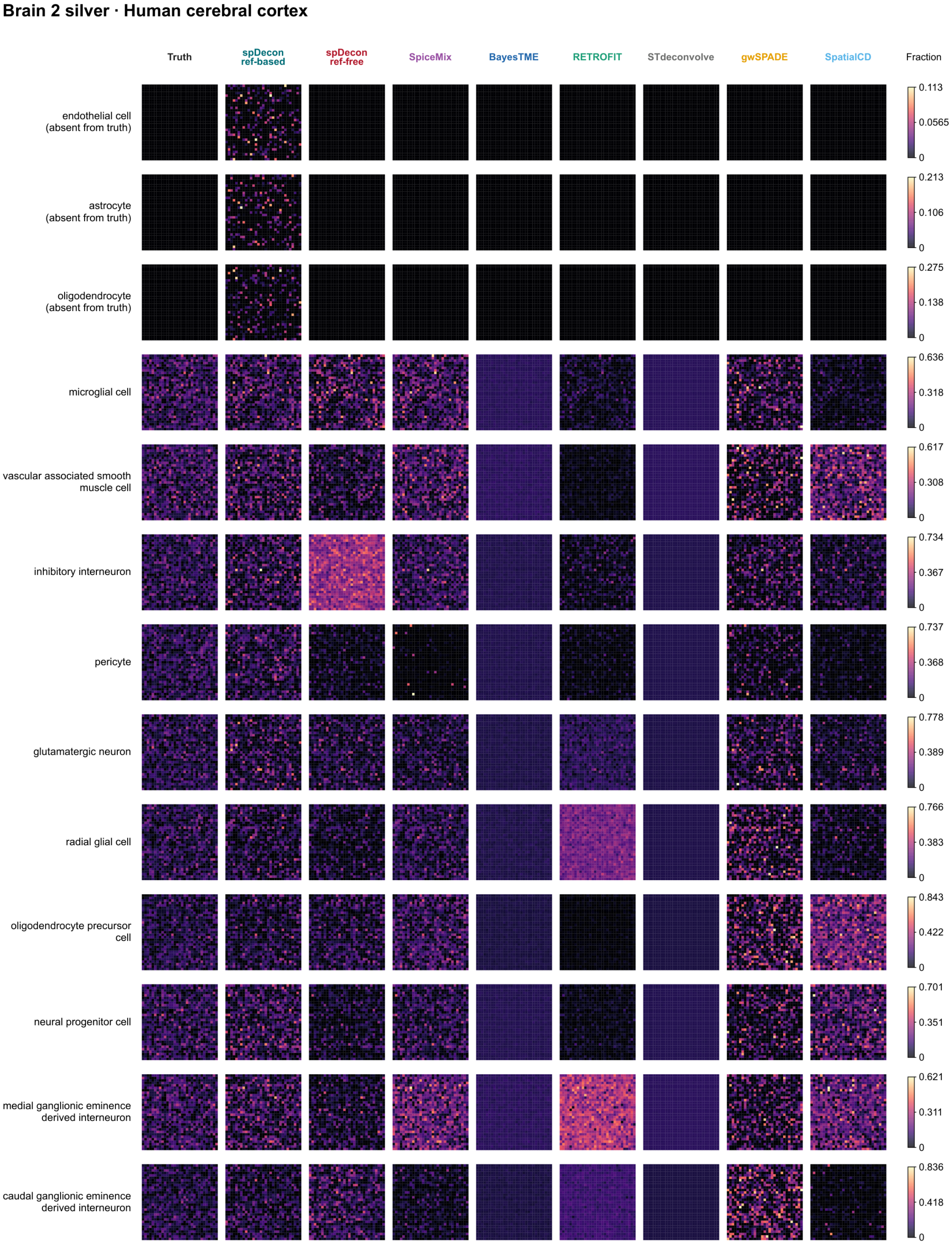


Fig. S14: **Complete cell-type spatial comparison in the Brain_2 ATAC silver standard.** Rows show all 13 brain cell types across 961 common spots out of 961 original spots in the one-region design. Columns show truth, reference-based and reference-free spDecon (the latter using calibrated spatial TV), and six reference-free comparators. Reference-free components use full-data assignment for descriptive display; fixed-reference predictions retain their supplied type identities (Supplementary Methods S8.5). color scales run from zero to the maximum across all columns within each row. Gray marks spots outside the common cohort, including in truth; white marks unoccupied grid positions. Maps are unsmoothed. Reference-free fractions for types absent from truth are set to zero. Each tile is one simulated spot in the supplied orientation; coordinates have no physical distance scale.

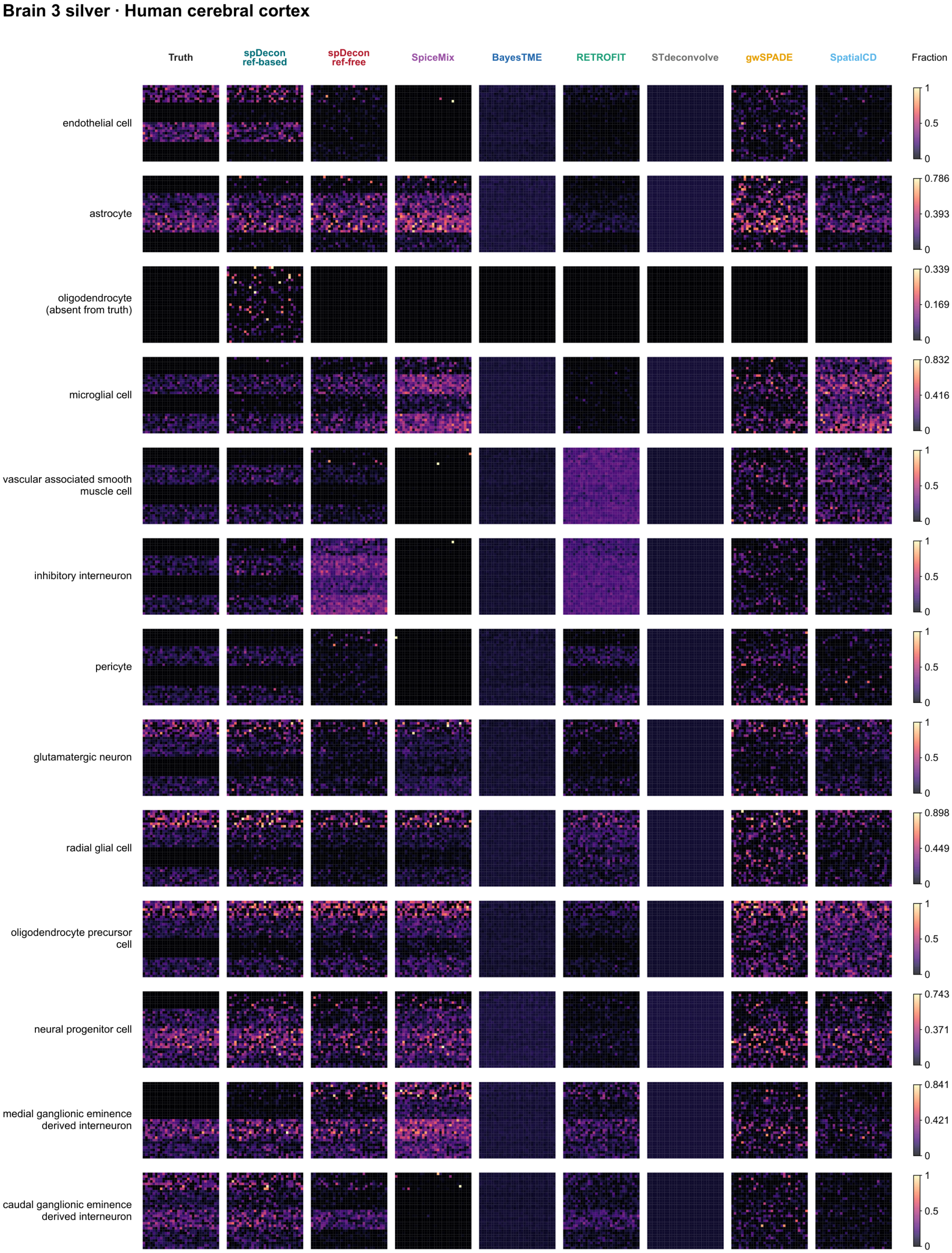


Fig. S15: **Complete cell-type spatial comparison in the Brain_3 ATAC silver standard.** Rows show all 13 brain cell types across 961 common spots out of 961 original spots in the four-stripe design. Columns show truth, reference-based and reference-free spDecon (the latter using calibrated spatial TV), and six reference-free comparators. Reference-free components use full-data assignment for descriptive display; fixed-reference predictions retain their supplied type identities (Supplementary Methods S8.5). color scales run from zero to the maximum across all columns within each row. Gray marks spots outside the common cohort, including in truth; white marks unoccupied grid positions. Maps are unsmoothed. Reference-free fractions for types absent from truth are set to zero. Each tile is one simulated spot in the supplied orientation; coordinates have no physical distance scale.

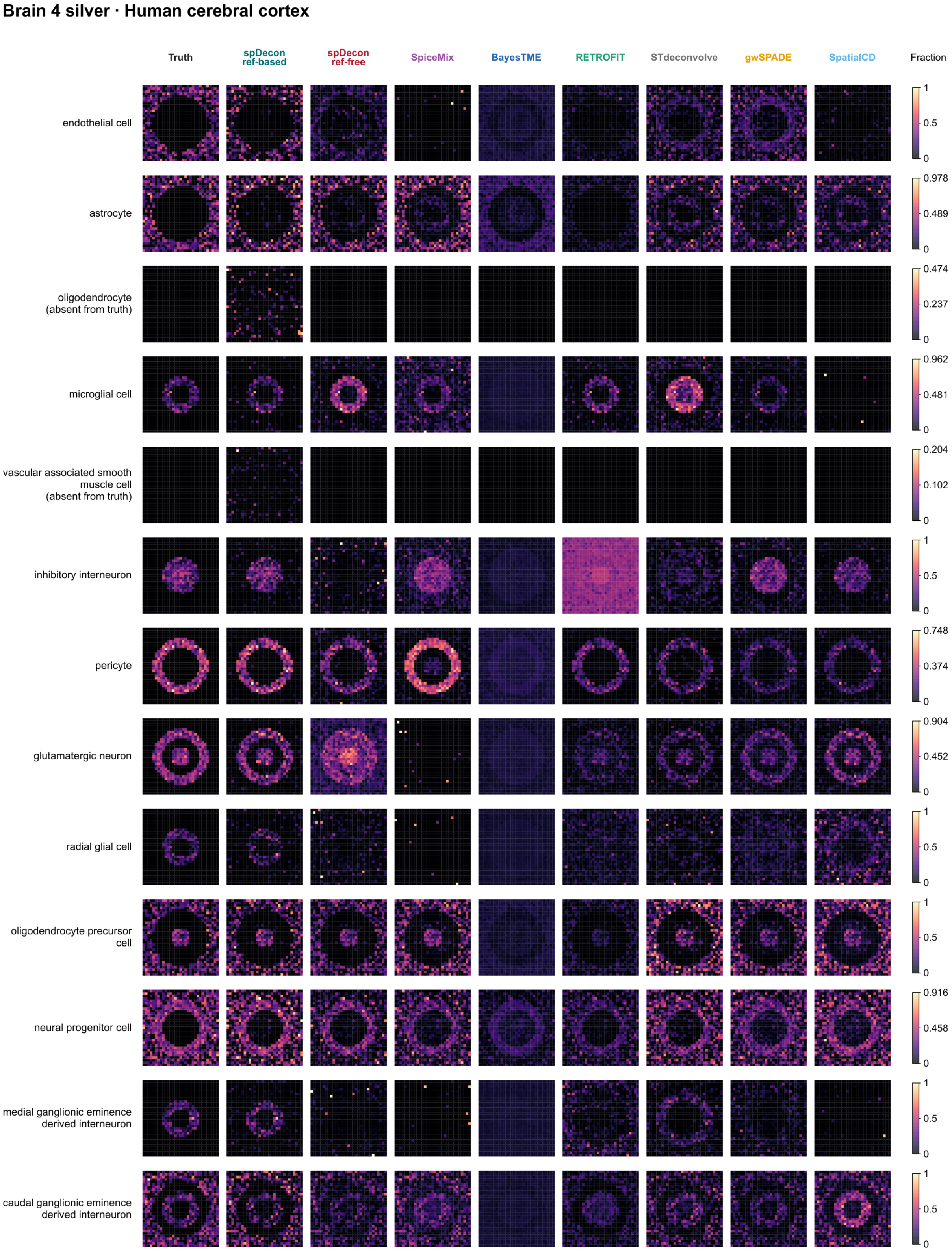


Fig. S16: **Complete cell-type spatial comparison in the Brain_4 ATAC silver standard.** Rows show all 13 brain cell types across 961 common spots out of 961 original spots in the four-region circular design. Columns show truth, reference-based and reference-free spDecon (the latter using calibrated spatial TV), and six reference-free comparators. Reference-free components use full-data assignment for descriptive display; fixed-reference predictions retain their supplied type identities (Supplementary Methods S8.5). color scales run from zero to the maximum across all columns within each row. Gray marks spots outside the common cohort, including in truth; white marks unoccupied grid positions. Maps are unsmoothed. Reference-free fractions for types absent from truth are set to zero. Each tile is one simulated spot in the supplied orientation; coordinates have no physical distance scale.

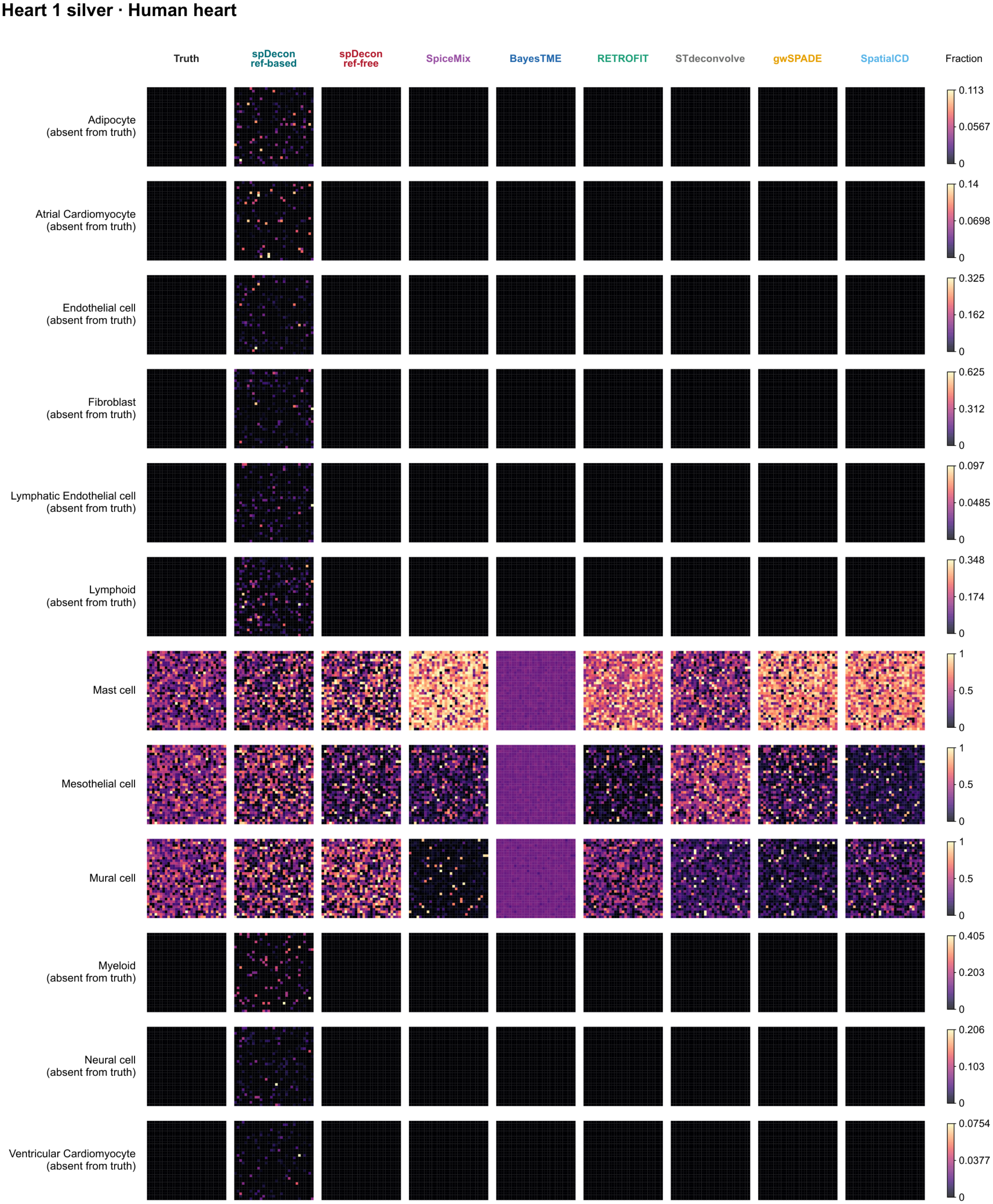


Fig. S17: **Complete cell-type spatial comparison in the Heart_1 ATAC silver standard.** Rows show all 12 heart cell types across 961 common spots out of 961 original spots in the one-region design. Columns show truth, reference-based and reference-free spDecon (the latter using calibrated spatial TV), and six reference-free comparators. Reference-free components use full-data assignment for descriptive display; fixed-reference predictions retain their supplied type identities (Supplementary Methods S8.5). color scales run from zero to the maximum across all columns within each row. Gray marks spots outside the common cohort, including in truth; white marks unoccupied grid positions. Maps are unsmoothed. Reference-free fractions for types absent from truth are set to zero. Each tile is one simulated spot in the supplied orientation; coordinates have no physical distance scale.

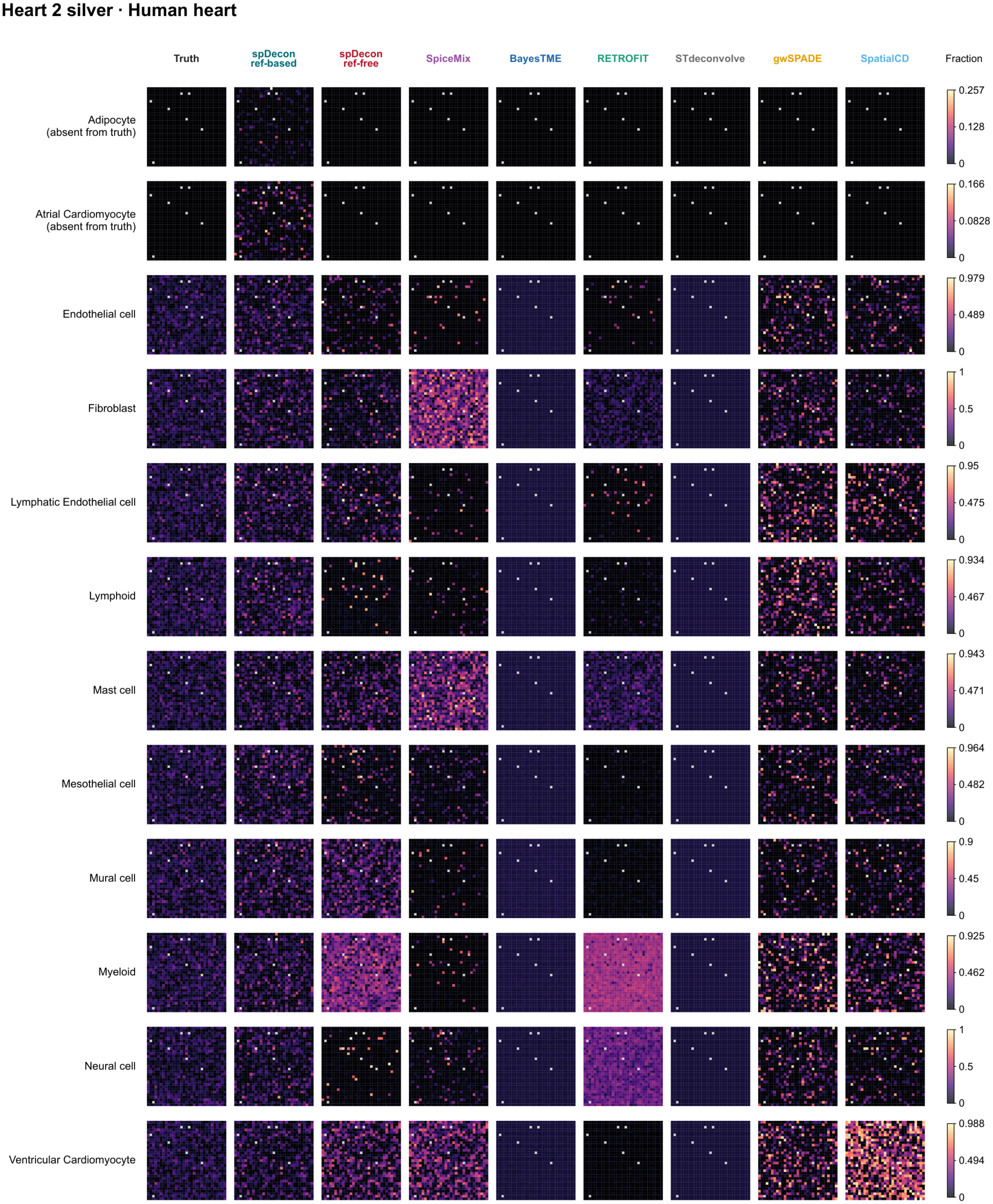


Fig. S18: **Complete cell-type spatial comparison in the Heart_2 ATAC silver standard.** Rows show all 12 heart cell types across 954 common spots out of 961 original spots in the one-region design. Columns show truth, reference-based and reference-free spDecon (the latter using calibrated spatial TV), and six reference-free comparators. Reference-free components use full-data assignment for descriptive display; fixed-reference predictions retain their supplied type identities (Supplementary Methods S8.5). color scales run from zero to the maximum across all columns within each row. Gray marks spots outside the common cohort, including in truth; white marks unoccupied grid positions. Maps are unsmoothed. Reference-free fractions for types absent from truth are set to zero. Each tile is one simulated spot in the supplied orientation; coordinates have no physical distance scale.

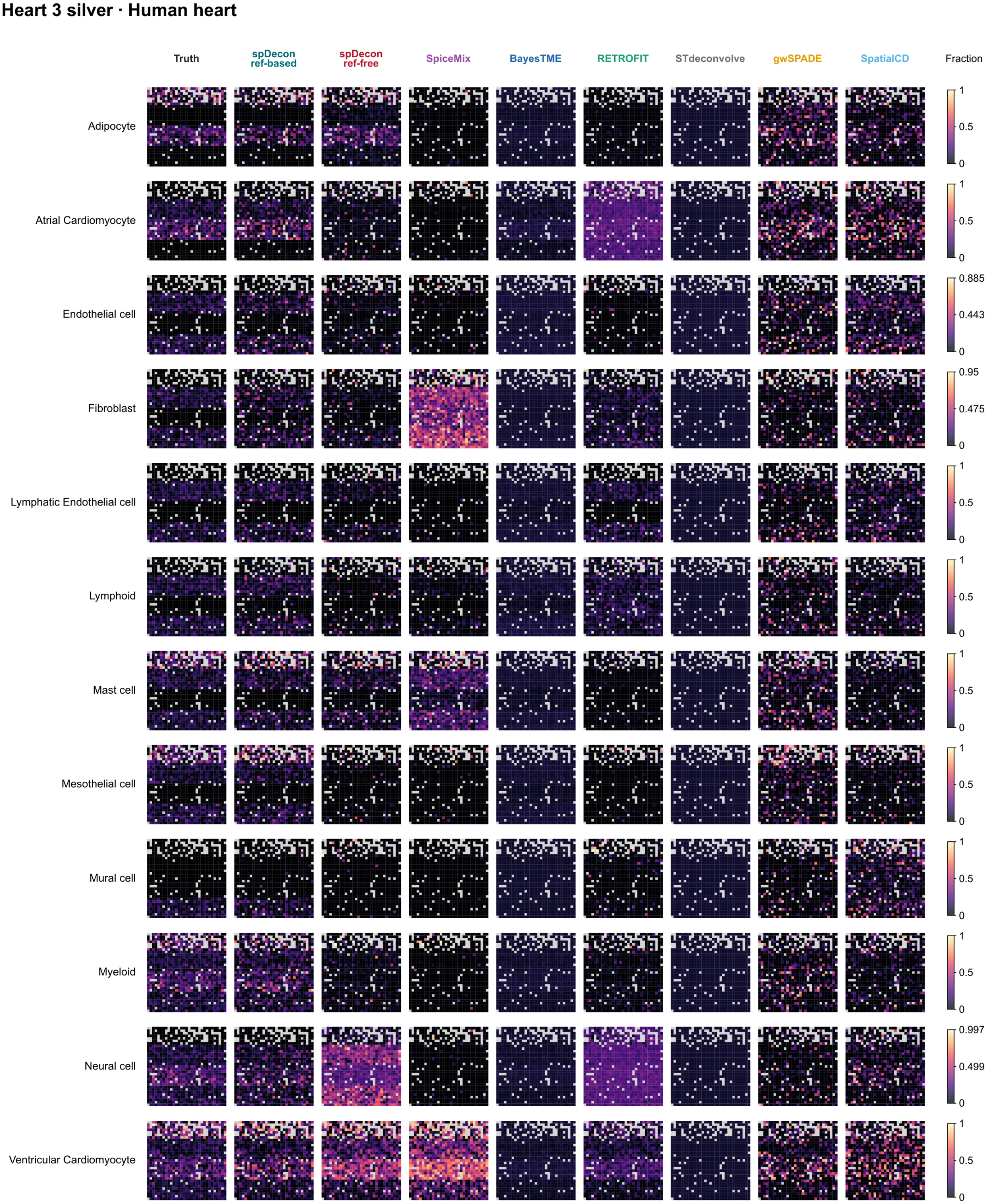



Fig. S19: **Complete cell-type spatial comparison in the Heart_3 ATAC silver standard.** Rows show all 12 heart cell types across 843 common spots out of 961 original spots in the four-stripe design. Columns show truth, reference-based and reference-free spDecon (the latter using calibrated spatial TV), and six reference-free comparators. Reference-free components use full-data assignment for descriptive display; fixed-reference predictions retain their supplied type identities (Supplementary Methods S8.5). color scales run from zero to the maximum across all columns within each row. Gray marks spots outside the common cohort, including in truth; white marks unoccupied grid positions. Maps are unsmoothed. Each tile is one simulated spot in the supplied orientation; coordinates have no physical distance scale.

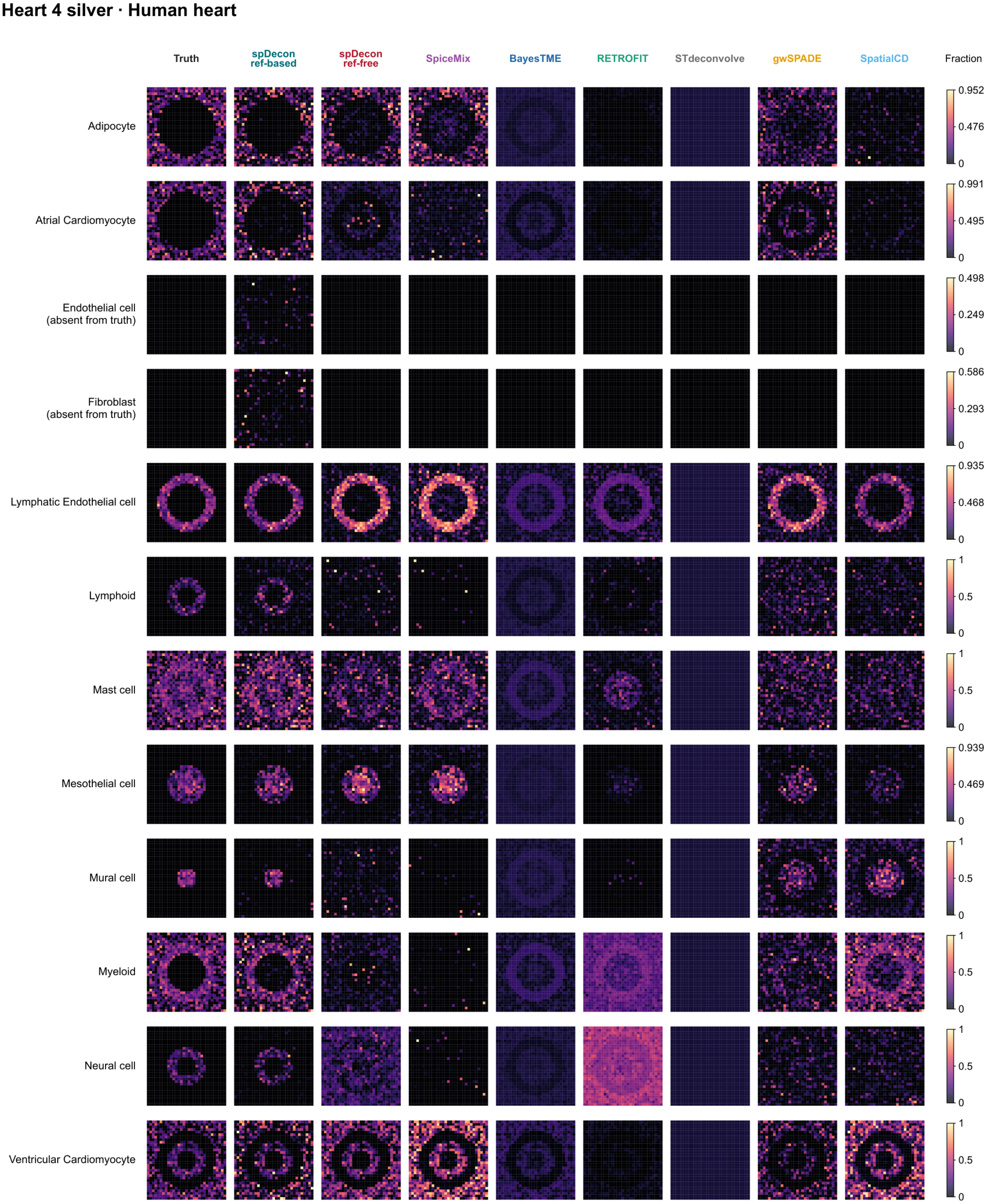


Fig. S20: **Complete cell-type spatial comparison in the Heart_4 ATAC silver standard.** Rows show all 12 heart cell types across 961 common spots out of 961 original spots in the four-region circular design. Columns show truth, reference-based and reference-free spDecon (the latter using calibrated spatial TV), and six reference-free comparators. Reference-free components use full-data assignment for descriptive display; fixed-reference predictions retain their supplied type identities (Supplementary Methods S8.5). color scales run from zero to the maximum across all columns within each row. Gray marks spots outside the common cohort, including in truth; white marks unoccupied grid positions. Maps are unsmoothed. Reference-free fractions for types absent from truth are set to zero. Each tile is one simulated spot in the supplied orientation; coordinates have no physical distance scale.

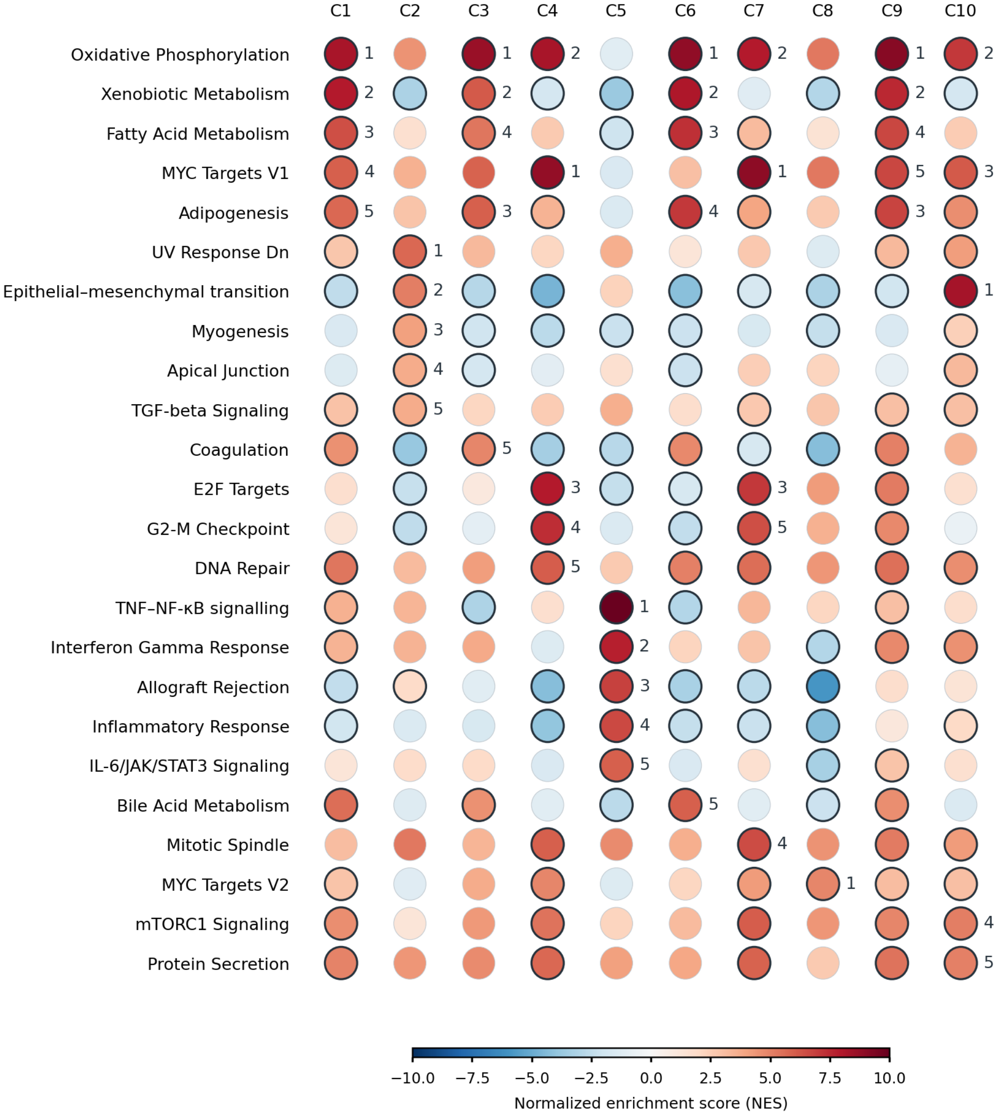


Fig. S21: **Hallmark enrichment across all ten shared colorectal cancer components.** GSEA ranks all 17,365 fitted genes. The 24 displayed pathways are the union of up to five eligible positive enrichments per component; C8 contributes one. All 240 component–pathway NES values for this union are shown. Circles have equal size and colors show the primary NES, clipped at $\pm 10$. Dark outlines indicate $q < 0.05$ under both gene-ranking schemes, matching enrichment direction and at least 100 same-sign null draws. Pale outlines retain unconfirmed or ranking-sensitive combinations. Numbers to the right indicate positive-pathway ranks within components. Selection retains the original BH correction across all 500 shared component–pathway tests per scheme.

Table S25: **Matched 480-gene pathology agreement across all colorectal liver sections.** Both methods use the same 480-gene panel, 102,544 fitted spots and ten components. ARI and NMI compare dominant-component assignments with eight shared pathology classes in each section. All spots are retained during fitting; Other and unannotated spots are excluded only from scoring. The final row reports patient-balanced means, calculated by averaging section-level scores within each patient and then equally across the five patients. Pathology annotations were used only for evaluation, and no spot-level significance tests were performed.

| | | ARI | | NMI | |
|---|---|---|---|---|---|
| Patient | Section | spDecon | mNSF | spDecon | mNSF |
| P3 | M-ST-06 | 0.7829 | 0.7874 | 0.6557 | 0.6339 |
| P4 | M-ST-09 | 0.7584 | 0.4286 | 0.6062 | 0.5303 |
| P4 | M-ST-10 | 0.5899 | 0.3828 | 0.5345 | 0.4823 |
| P5 | IX_56688 | 0.3114 | 0.5227 | 0.3063 | 0.3570 |
| P5 | IX_56689 | 0.4031 | 0.3997 | 0.4066 | 0.4334 |
| P5 | IX_56690 | 0.4224 | 0.4702 | 0.4134 | 0.4575 |
| P5 | M-ST-17 | 0.2309 | 0.2643 | 0.3352 | 0.3621 |
| P5 | M-ST-19 | 0.0792 | 0.1246 | 0.1830 | 0.1543 |
| P6 | M-ST-11 | 0.7704 | 0.6357 | 0.6617 | 0.5939 |
| P6 | M-ST-12 | 0.5549 | 0.3964 | 0.5043 | 0.4375 |
| P8 | M-ST-27 | 0.2384 | 0.2580 | 0.3236 | 0.3701 |
| P8 | M-ST-38 | 0.6043 | 0.4803 | 0.5675 | 0.5163 |
| Equal-patient mean | | 0.5661 | 0.4869 | 0.5167 | 0.4904 |

Table S26: **Germinal-center evaluation of joint and assay-only tonsil fits.** Joint C10 and its profile-matched RNA-only and protein-only counterparts are evaluated against the same pathologist-defined annotations: 391 GC and 4,515 Other spots.

| Fit | Mean weight GC | Mean weight Other | GC/Other ratio | AUROC | AP | Dice | Moran's $I$ |
|---|---|---|---|---|---|---|---|
| RNA-only | 0.2334 | 0.0237 | 9.8649 | 0.9690 | 0.6851 | 0.5452 | 0.7314 |
| Protein-only | 0.1553 | 0.0232 | 6.6987 | 0.9720 | 0.7619 | 0.5500 | 0.7683 |
| Joint | 0.3209 | 0.0363 | 8.8401 | 0.9762 | 0.7650 | 0.5564 | 0.7569 |

All three fits use $K = 11$ and the same spatial graph. Component matching uses fitted molecular profiles and was fixed before GC labels were obtained. The two unlabeled spots are excluded from GC metrics. AUROC and average precision (AP) use continuous component weights; Dice uses each component's top-20% weight mask, with the threshold calculated across all 4,908 spots. Moran's $I$ uses all 4,908 spots and summarizes spatial coherence, independently of GC labels. Ratios use linear mean weights. Each fit and all annotations concern one tissue section; no significance tests are reported. Annotation alignment and metric calculations are described in Supplementary Methods S10.4.
